# CENSUS: Identifying reactions across alternative minimal and near-minimal metabolic networks

**DOI:** 10.64898/2026.12.06.771735

**Authors:** Denis Joly, Vassily Hatzimanikatis

## Abstract

Which reactions can participate in the smallest subnetworks that perform a metabolic task? Several subnetworks may satisfy the same constraints. When the question concerns the reactions they can use, we can search across the alternatives directly. CENSUS searches for feasible subnetworks that use previously unseen reactions. An optional exact procedure checks each solution and independently verifies completeness. In *Pseudomonas putida*, we found all 42 reactions used by 1,825 subnetworks of at most 16 reactions in 18 successful searches and one completeness test. Raising the limit to 21 admitted 56,422 subnetworks with the same 42 reactions. In *Escherichia coli*, disabling cofactor-dependent glucose dehydrogenase raised the ATP-maintenance minimum from ten to 15 and reduced the combined set from 52 to 16 at the common size limit of 15. In a preregistered pilot, five of six proposed corrections eliminated every route meeting the specified precursor task. One correction resolved 146 held-out false growth predictions, including 132 with robust labels, and introduced no false non-growth predictions on robust labels. A controlled benchmark established complete flux balance analysis (FBA) reaction sets, while thermodynamics-based flux analysis (TFA) left unresolved reactions at every tested size limit. Exact completeness extended to a set of 1,201 allowed reactions. CENSUS identifies participating reactions across feasible alternatives without enumerating every subnetwork. Its evidence records establish which reactions can participate, which can be excluded and which remain unresolved under the stated model constraints.

**Author Summary:** Metabolic models can explain how a cell performs the same task through different combinations of reactions. Listing every combination can be expensive, especially when many networks share most of their reactions. We developed CENSUS to ask which reactions can participate in at least one network within a chosen size limit. Each successful search finds a network containing a reaction not yet observed and adds all of its active reactions to the combined set. An optional checking procedure verifies the proposed solutions and the evidence that no further reaction can participate. When a calculation cannot be completed, CENSUS reports which reactions remain unresolved. In bacterial models, this approach identified every participating reaction across thousands of small networks and showed how cofactor availability, metabolic tasks and thermodynamic assumptions change the alternatives. We also used verified bypasses to examine proposed model corrections; one correction improved growth predictions on data withheld from its design. These results help modellers distinguish what their chosen constraints establish from what remains uncertain, while preserving the alternatives relevant to a specific metabolic question.

## Introduction

We ask which reactions can participate in the smallest feasible subnetworks for a specified task and how to establish that the reaction set is complete. A metabolic model can often maintain ATP or make a product through several equally small subnetworks. Minimising the number of active counted reactions gives a mixed-integer linear programming (MILP) problem ^1^. Different reaction sets can attain the same minimum ^2,3^.

Suppose one minimum subnetwork uses glycolysis. Could another use the Entner–Doudoroff pathway with the same number of reactions? The combined reaction set contains every reaction that can carry flux in at least one alternative. Reactions in this set can belong to mutually exclusive subnetworks.

A minimal subnetwork uses the fewest active counted reactions that can perform the task. Near-minimal analysis allows a specified number of additional reactions. If the minimum is ten and we allow two more, sizes ten through twelve qualify. Some of the additional reactions can carry flux even though the subnetwork can perform the task without them. The same framework lets us ask which reactions become available when the task changes or whether a model correction leaves another feasible bypass.

This question follows naturally from established metabolic-network analyses. redGEM constructs reduced core models from selected subsystems, and lumpGEM connects these cores to target metabolites through alternative minimal subnetworks ^4,5^. Minimum Network Enrichment Analysis (MiNEA) enumerates thermodynamically feasible minimal networks and networks one or two reactions larger ^6^. These approaches demonstrate the importance of preserving alternative reaction combinations. When the required result is only the combined reaction set, however, enumerating every combination can require far more computation than the answer itself contains.

Several methods provide related information. MILP enumeration excludes each previously found reaction combination and solves again to find the next one ^3,5,7–9^. Shortest elementary flux modes and elementary flux vectors describe minimal sets of flux-carrying reactions under linear constraints; elementary flux patterns describe reaction combinations in a subsystem within the larger network ^10–12^. Minimal cut sets identify reaction removals that prevent a task ^13–15^. Context-specific modelling distinguishes reactions active in all, some or none of the alternative optimal solutions ^16,17^. DEXOM, a method for enumerating alternative context-specific networks, includes a procedure that tests reaction activity one reaction at a time ^18^. FASTCC identifies reactions that can carry flux without imposing a minimum subnetwork size ^19^. Such a reaction may still be absent from every minimum-size solution.

Direct identification of a combined reaction set also has a precedent in metabolic-network completion. Meneco repeatedly finds a minimum-size completion containing a reaction not yet observed, until no additional reaction can occur ^20^. This operation is called *brave reasoning*: finding conditions true in at least one solution. Fluto adds stoichiometric constraints to network completion ^21^. Related logical methods keep valid partial answers when computation stops ^22,23^. These precedents motivate identifying reaction alternatives directly while stating what has been established at each stage.

We introduce CENSUS to identify participating reactions directly under flux balance analysis (FBA), loopless FBA or thermodynamics-based flux analysis (TFA) ^24,25^. At a fixed size limit, we search for a feasible flux distribution with at least one reaction missing from the combined set. One solution can add several reactions. Thermodynamic constraints can shrink the feasible set and change the difficulty of individual searches. We therefore measure the work needed to establish the reaction set separately from the number of subnetworks.

An optional exact procedure checks each feasible distribution against all model constraints and independently checks proofs of infeasibility ^26–32^. Verified solutions confirm participation. A checked proof can exclude every remaining reaction at once. When the calculation reaches its limits, we report what remains unresolved. Box 1 defines the terms used below.

We first test the search on a constructed network and compare it with enumeration for ATP maintenance in *Pseudomonas putida*. We then use bacterial models to ask how cofactor availability, thermodynamic constraints and task requirements alter reaction participation ^33,34^. In a preregistered pilot, we trace and check model-predicted bypasses of mutant growth defects. Finally, we compare the computational cost of finding reactions and verifying completeness and test the reach of exact verification in broader reaction sets.

### Box 1. Terms for reaction participation.

#### Subnetwork size

The number of active counted reaction identities in a feasible flux distribution. A reversible reaction counts once. Exchange reactions and artificial product demands are not counted; ATP maintenance (ATPM) and transport reactions are counted. The curation pilot is the one exception: it counts every reaction whose metabolites lie in one compartment, except exchange, demand, sink and biomass reactions, and keeps transport and other reactions spanning compartments, including respiration and ATP synthase, constrained but uncounted (Materials and methods).

#### Minimum and maximum size

*k^⋆^* is the minimum feasible size. *C* is the largest permitted size. Allowing *m* additional reactions gives *C*=*k^⋆^* + *m*.

#### Allowed reaction set

Reactions permitted to be active. Other counted reactions are fixed to zero; all original metabolite mass-balance equations are retained. Conclusions apply to this selection.

#### Activity threshold *ε*

A counted reaction is either inactive or carries an absolute flux of at least *ε*. This is a modelling condition, separate from solver tolerances.

#### Combined reaction set *A*(*C*)

The union of reactions that carry flux in at least one feasible subnetwork of size at most *C*. The union gives the available reactions. Their combinations and frequencies require separate analyses.

#### Confirmed, excluded and unresolved

Confirmed reactions occur in a checked feasible solution; excluded reactions are ruled out by the stated verification procedure. The rest are unresolved. The answer is complete when no allowed reaction remains unresolved. A checked feasible solution is called a witness. An exclusion is certified when Z3 and cvc5 both report infeasibility for the same saved query and the separate checker Ethos accepts the cvc5 proof (Box 2).

### Box 2. Direct search with the additional exact-verification procedure.

**Input:** model, medium, task, allowed reactions, activity threshold, maximum subnetwork size and computational limits.

**Output:** confirmed, excluded and unresolved reactions, and whether the combined reaction set is complete.

1. Start with no confirmed reactions. Previously found solutions may be used after checking them against the present constraints.
2. Search for a feasible subnetwork within the size limit that uses at least one reaction not yet confirmed.
3. If a solution is found, check every constraint using exact arithmetic, add all its active reactions and repeat. If all allowed reactions are confirmed, the set is complete.
4. Otherwise, test whether any additional reaction remains possible. An exclusion requires agreement of the exact constraint solvers Z3 and cvc5, plus a successful independent check of cvc5’s infeasibility proof with the separate program Ethos.
5. If that check succeeds, the confirmed set is complete. If a computational limit, disagreement or failed check prevents a conclusion, report the remaining reactions as unresolved.

Conventional MILP solvers can perform the same direct search. The additional requirements above define the independently verified conclusions in this study. Solver roles and the distinction between solution checking and proof checking are explained in Methods.

## Results

### Direct search recovers the reference set

CENSUS recovered all eight participating reactions in a constructed network with 16 minimum-size subnetworks (Fig 1a,c). Each of four products can be made by one of two reactions, *a_i_* or *b_i_*. The ninth reaction, *d*, produces a metabolite with no consumer and is blocked by mass balance. A feasible subnetwork needs one producer per product, so the minimum is four and 2^4^ =16 alternatives attain it.

**Fig 1.**
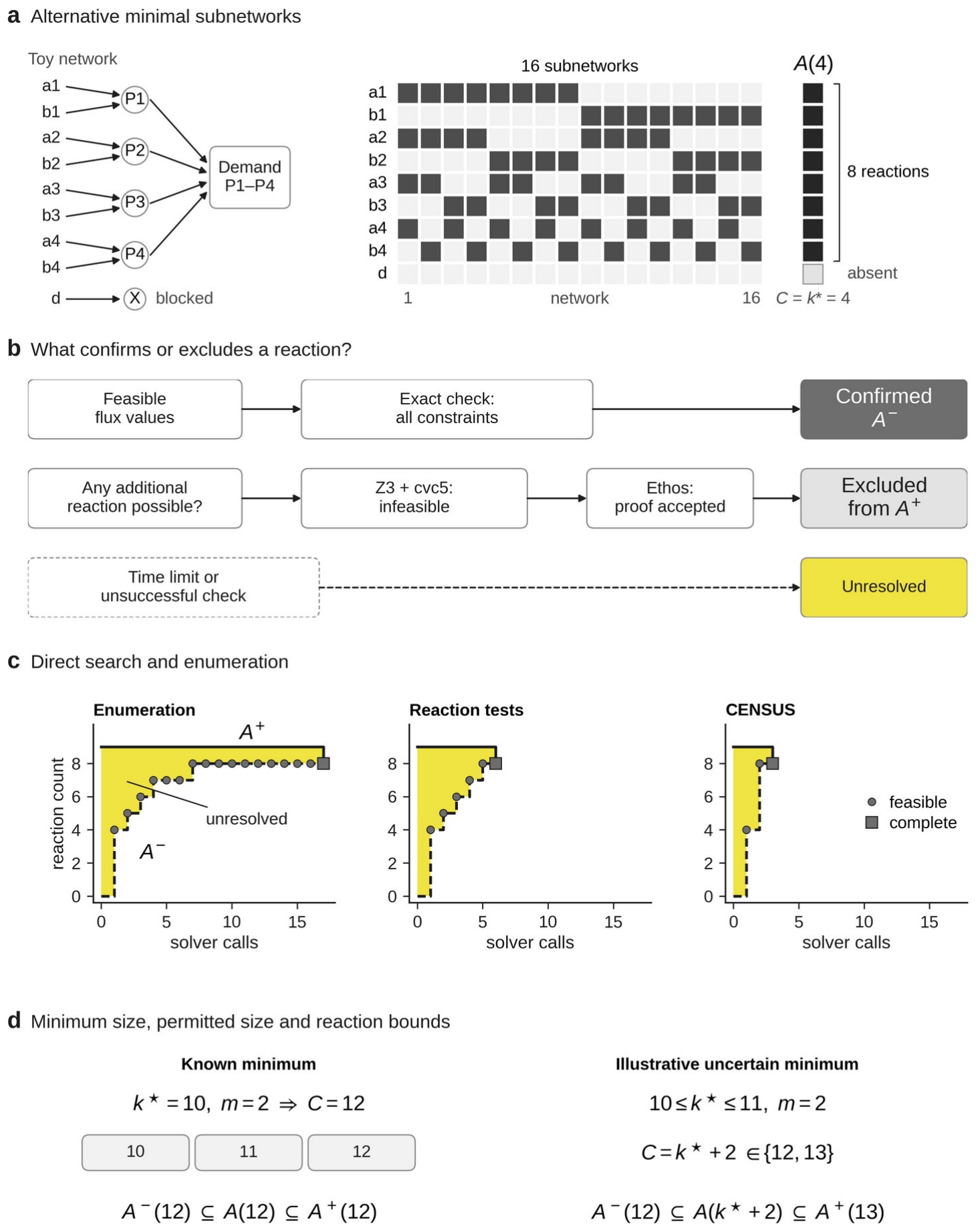
Direct search and verification. *A*(*C*) combines reactions across feasible subnetworks of size at most *C*. **a**, The four-product example has 16 minimum subnetworks and eight participating reactions. Mass balance blocks *d*. **b**, Exact checking confirms feasible solutions. An independently checked proof excludes unseen reactions. Yellow indicates unresolved reactions. **c**, Numerical comparison at *C* =4. Circles mark solutions and squares mark completeness. Enumeration, individual tests and CENSUS use 17, six and three calls, respectively. **d**, A fixed size limit when the minimum is known or bracketed. The bound superscripts indicate the associated size limit.

Enumeration used 17 solver calls. Individual reaction tests used six calls. CENSUS used three: two solutions together covered all eight reactions and a final feasibility test excluded *d*. Checking every reaction subset up to size four confirmed the numerical results. The example shows how one feasible solution can establish participation for several reactions.

A larger constructed example has 65,536 minimum-size subnetworks but only 32 participating reactions. Direct search found them in 11 solver calls in each of three random initialisations. Individual reaction testing needed 26–27 calls, while enumeration reached its 96-call limit without completing the list (S1 Appendix, Fig K). These counts concern controlled examples with known answers; the biological analyses below distinguish independently verified, numerical and unresolved conclusions.

### Many subnetworks share a small reaction set

Increasing the number of feasible subnetworks can leave the reaction set unchanged. We tested this in ATP-maintenance FBA for *P. putida* iJN1462 with zero biomass flux and 125 allowed reactions. All metabolite balances were retained. Of these reactions, 114 remained after exact zero-flux checks. The minimum subnetwork had ten reactions. Fig 2a distinguishes the number of distinct active reaction sets, *N* (*C*), from the combined set of reactions, *A*(*C*).

**Fig 2.**
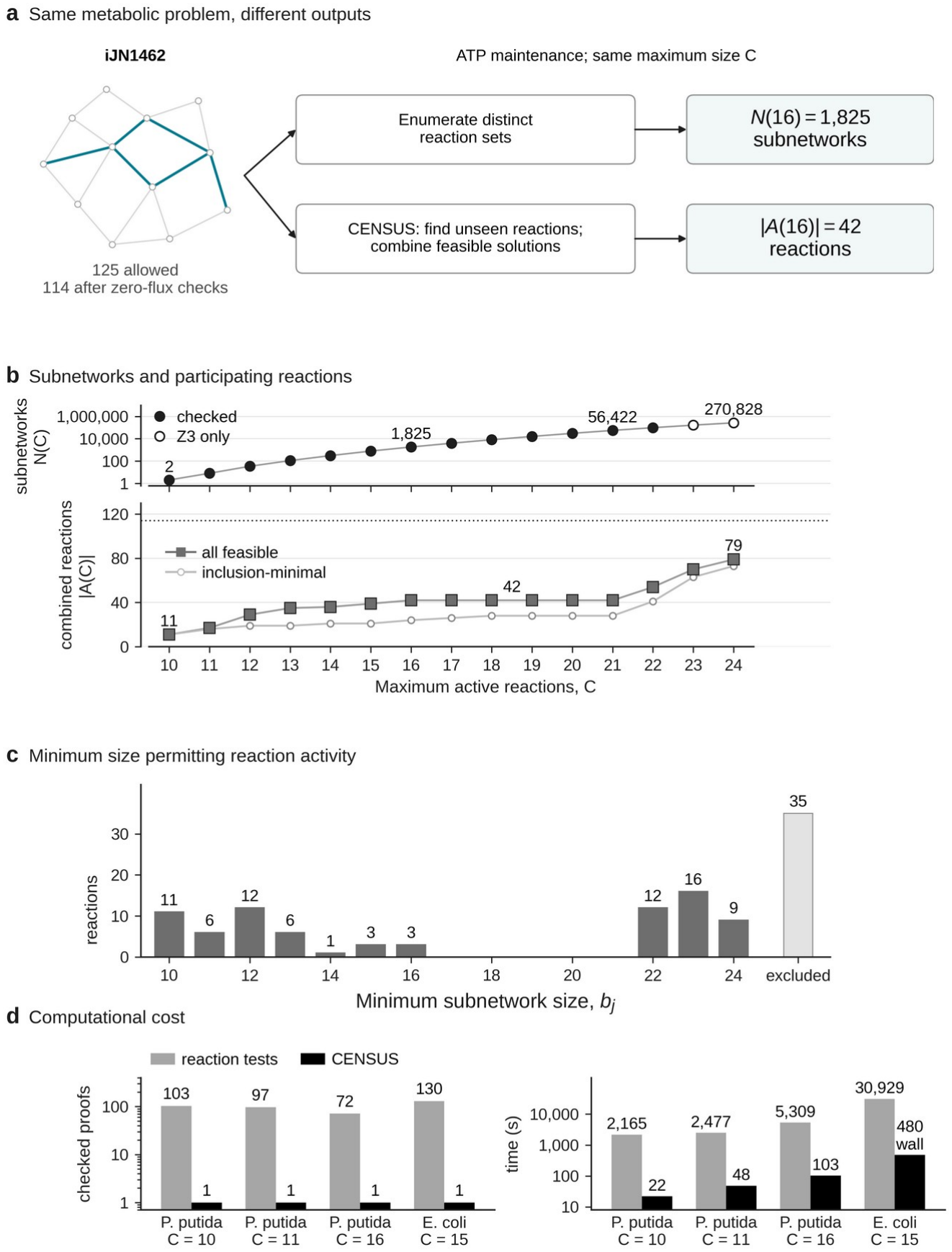
Reaction participation in *Pseudomonas putida*. *P. putida* iJN1462 ATP maintenance, FBA, threshold 10*^−^* ^7^. **a**, Conceptual sketch: 125 allowed counted reactions, 114 after zero-flux checks; all mass balances retained, other counted reactions inactive. Enumeration counts distinct active reaction sets *N* (*C*), irrespective of flux values. CENSUS finds their combined reactions *A*(*C*). **b**, Top: *N* (*C*), logarithmic scale; solutions checked exactly, exhaustion proof-checked through size 22 (filled circles); sizes 23–24 rely on Z3 (open). Bottom: combined reactions across all subnetworks (squares) or those without a smaller feasible subset (open circles); dotted line, 114 eligible reactions. Every combined set has a checked completeness proof. Discovery counts: Table B. Threshold 10*^−^* ^3^ gives identical combined sets. **c**, Smallest subnetwork size permitting reaction activity, *b _j_*; 35 reactions remain excluded through *C*=24. **d**, Exact individual reaction tests versus CENSUS; identical results. Limits differed; machine shared. CPU seconds except *E. coli C*=15: 219 s recorded plus 260 s proof checking (wall time).

CENSUS certified the complete reaction set at every size limit from ten to 24 (Fig 2b and S1 Appendix, Table B). At limit ten the alternatives use 11 reactions. At limit 16 they use 42 reactions across 1,825 subnetworks. We identified those 42 reactions in 18 successful searches and established completeness with one checked proof. Raising the limit to 21 increased the count to 56,422 without adding a participant. At limit 24, the complete set contained 79 reactions. Enumeration reported 270,828 subnetworks at 24. Counts through 22 have checked exhaustion proofs, and counts at 23 and 24 rely on Z3 alone.

The size series also identifies the smallest feasible subnetwork using each reaction, denoted *b _j_* (Fig 2c). Once a reaction participates at one size limit, it remains possible at larger limits. Eleven reactions are available at the minimum of ten, covering glucose oxidation to gluconate, respiration, ATP synthesis and associated transport. Periplasmic glucose dehydrogenase (GLCDpp) requires pyrroloquinoline quinone (PQQ), a cofactor that *P. putida* synthesises ^35,36^. At size 22, twelve additional reactions become available, including the Entner–Doudoroff enzymes 6-phosphogluconate dehydratase (EDD) and 2-dehydro-3-deoxy-6-phosphogluconate aldolase (EDA), lower glycolysis and pyruvate export. The other 35 eligible reactions cannot participate within any subnetwork of size at most 24; this does not imply that they are blocked in the unrestricted model.

Near-minimal analysis includes feasible additions to a working subnetwork. Of the 1,825 subnetworks at size limit 16, only 17 have no smaller subset of their reactions that can perform the task. These are *inclusion-minimal* subnetworks; together they use 24 reactions. The other 18 of the 42 participating reactions occur only in larger combinations containing unnecessary reactions. All 15 combined reaction sets remain identical when the activity threshold increases from 10*^−^* ^7^ to 10*^−^* ^3^. Thus these additional reactions are genuinely feasible at the higher threshold, although no inclusion-minimal subnetwork uses them. The combined set and an enumeration of inclusion-minimal subnetworks answer different questions.

Individual testing recovered the same sets. At limit 16, it took 179 feasibility attempts including retries and 72 checked proofs. CENSUS used 19 feasibility problems and one checked proof (Fig 2d). The searches used different per-call limits on a shared machine. We report CPU times and settings in S1 Appendix, Table D and Section 3.

### Cofactor availability changes reaction alternatives

Disabling a cofactor-dependent glucose dehydrogenase raised the ATP-maintenance minimum and narrowed the reaction set. We compared the two forms of *E. coli* iML1515 at zero biomass flux with 163 allowed central-carbon, energy and transport reactions. Both retained the same mass balances, uptake bounds and ATP-maintenance task (Methods).

When glucose dehydrogenase is allowed, the minimum contains ten reactions (Fig 3). It oxidises glucose to gluconate in the periplasm, exports gluconate and makes ATP through cytochrome bo_3_ oxidase and ATP synthase. However, *E. coli* K-12 cannot synthesise PQQ, the cofactor required by the enzymes assigned to GLCDpp ^37,38^. The medium supplies no PQQ and iML1515 does not represent it. We therefore compare the model with and without GLCDpp activity. Permitting this reaction is appropriate when the cofactor is available; PQQ supplementation can energise the *E. coli* membrane through this enzyme ^39^. This is a controlled change in reaction availability, not a simulated gene deletion.

**Fig 3.**
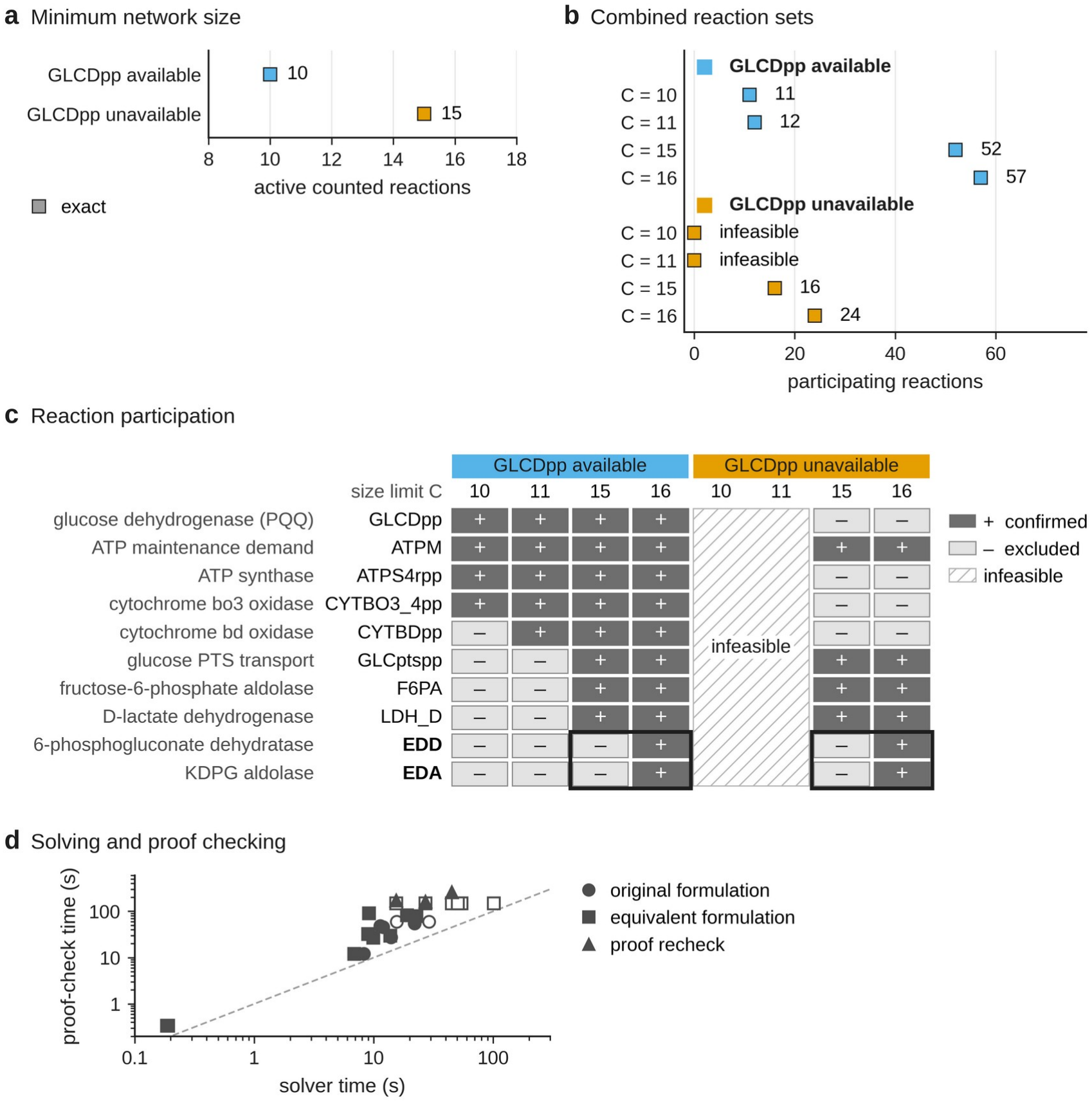
Cofactor availability changes the *E. coli* alternatives. Only 163 iML1515 reactions are allowed, with all 1,877 metabolite mass balances retained; other counted reactions are fixed to zero. GLCDpp, periplasmic glucose dehydrogenase; PQQ, its cofactor pyrroloquinoline quinone; *C*, maximum subnetwork size. **a**, At activity threshold 10*^−^* ^7^, a 15-reaction solution and checked infeasibility at 14 establish the minimum without GLCDpp. Squares in a and b indicate coincident lower and upper bounds. **b**, Complete combined reaction-set sizes. With GLCDpp, independently checked enumeration establishes 52 and 57 reactions at *C*=15 and 16; without it, direct completeness proofs establish the sets. Containment of the restricted condition establishes exact losses of 36 and 33 reactions. **c**, Confirmed (+), excluded (–) and infeasible (hatched) conditions. Outlined cells highlight EDD (6-phosphogluconate dehydratase) and EDA (2-dehydro-3-deoxy-6-phosphogluconate aldolase), which first participate at *C*=16 in both variants. KDPG, 2-keto-3-deoxy-6-phosphogluconate; PTS, phosphotransferase system. **d**, Solver execution versus proof-checking time in the 4 October analyses. Circles, original formulation; squares, an equivalent formulation of the same constraints; triangles, saved-proof rechecks. Filled markers indicate accepted proofs and open markers unsuccessful checks; the dashed diagonal indicates equal times. Checker limits: 60, 150 and 360–900 s; later rechecks retain original solver time. Accepted flux distributions satisfy all original constraints exactly.

Without glucose dehydrogenase, the minimum rises to 15 reactions. A verified 15-reaction solution establishes feasibility, and a checked proof that no solution uses 14 or fewer establishes minimality. The alternative minimum networks collectively use 16 reaction identities. They form a fermentative subnetwork involving glucose uptake, glycolysis, D-lactate production and export, ATP maintenance and associated transport. Two identifiers for glucose diffusion through the outer membrane are counted separately; individual alternatives need only one of them. This explains why the combined reaction count can exceed the size of each minimum subnetwork.

EDD and EDA cannot participate at size 15 but can participate at 16. At that larger limit, the combined set contains 24 reactions. With glucose dehydrogenase available, independently checked enumeration establishes 52 and 57 participating reactions at limits 15 and 16, across 212 and 406 subnetworks. Disabling glucose dehydrogenase therefore removes exactly 36 reactions at limit 15 and 33 at limit 16. These comparisons use the same maximum reaction count in both conditions; their minimum sizes differ. The EDD/EDA entry point remains 16 in both conditions. The reaction sets and these differences persist at activity thresholds 10*^−^* ^7^ and 10*^−^* ^3^, and therefore also at the intermediate 10*^−^* ^6^ threshold (S1 Appendix, Table C).

The unrestricted model without GLCDpp admits an additional verified 15-reaction subnetwork exporting dihydroxyacetone through transport reactions outside the 163-reaction selection. Its confirmed set already contains at least 18 reactions at limit 15 and 27 at limit 16. Numerical solvers support a minimum of 15 in that model, but an independently checked proof of minimality remains unavailable. Completeness within the smaller selection does not establish completeness in the unrestricted reconstruction.

All rows use activity threshold 10*^−^* ^7^. GLCDpp is glucose dehydrogenase; it is available unless stated otherwise. TFA, *δ* >0 (TFA with a positive driving-force margin) requires an absolute reaction driving force of at least 10*^−^* ^3^ or 1 kJ *m o l^−^*^1^ (identical reported results). Lists in the last two columns correspond in the same order: for example, a size limit of ten with a combined count of 11 means that the alternative subnetworks use at most ten reactions each and collectively use 11. A range gives confirmed and not-yet-excluded reaction counts. Completeness requires the independent verification procedure; inequalities in the minimum-size column give feasible upper bounds, with minimality unresolved. In the unrestricted ATP analysis, numerical solvers report minimum size ten and a complete 11-reaction set, while exact verification remains unresolved. The full matrix, including all thresholds, loopless and TFA results, is retained in S1 Appendix, Section 3, Table F.

### Thermodynamic assumptions shift feasible sizes

The thermodynamic driving-force rule changed the smallest feasible size in the 163-reaction *E. coli* analysis (Fig 4). With glucose dehydrogenase disabled, both loopless FBA and TFA (*δ* =0) retained the minimum of 15 and its complete set of 16 reactions at thresholds 10*^−^* ^7^ and 10*^−^* ^6^. EDD and EDA were excluded at 15 and confirmed at 16. At size 16, both constrained models had 21 confirmed and at most 24 participating reactions. Phosphofructokinase, fructose-bisphosphate aldolase and pyruvate kinase remained unresolved.

**Fig 4.**
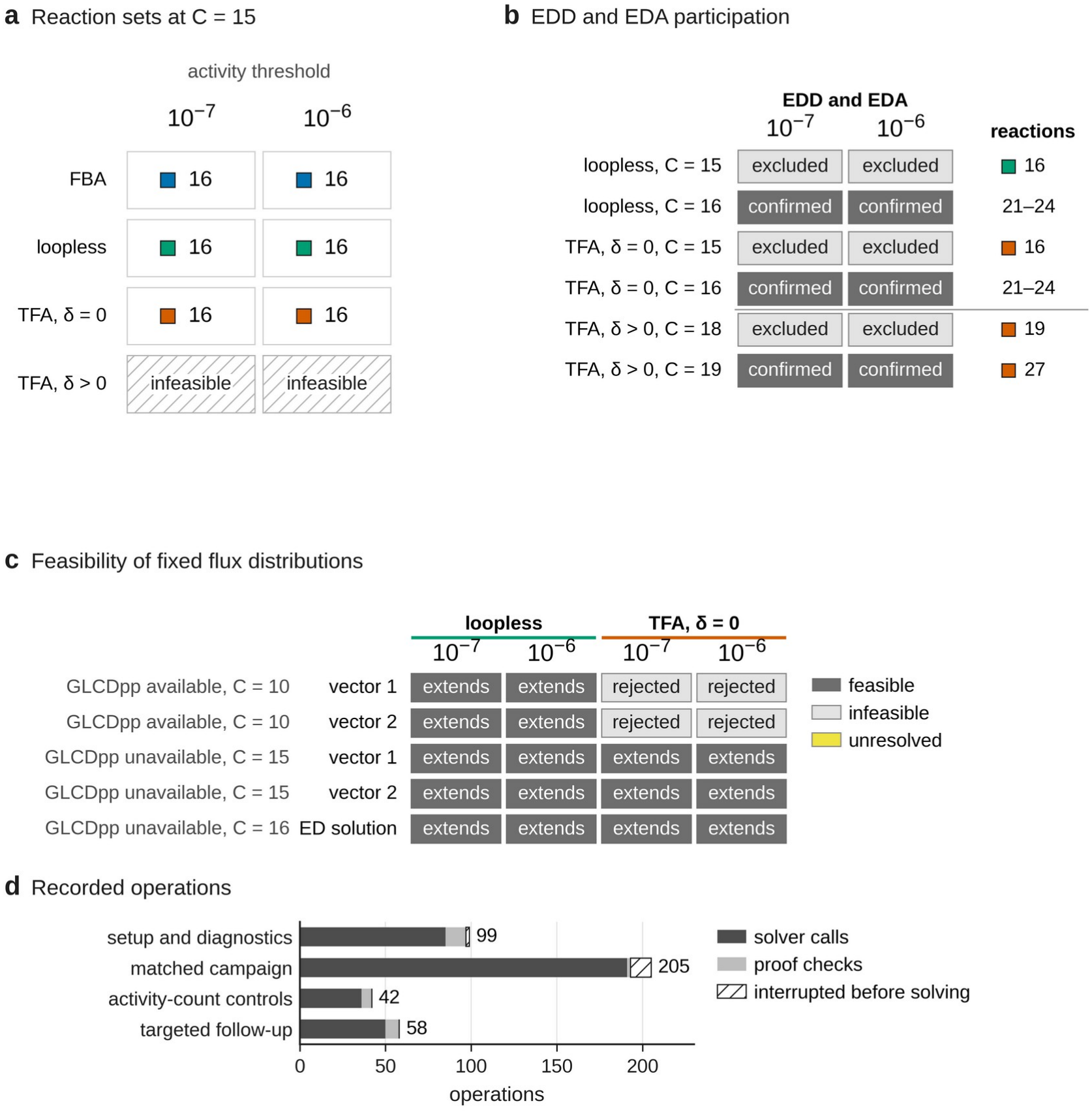
Driving-force assumptions change the feasible alternatives. Restricted 163-reaction *E. coli* ATP-maintenance analysis without glucose dehydrogenase (GLCDpp). FBA, flux balance analysis; loopless, FBA excluding internal cycles; TFA, thermodynamics-based flux analysis, with zero driving-force margin (TFA, *δ* =0) or a positive driving-force margin (TFA, *δ* >0; *δ* =10*^−^* ^3^ or 1 kJ/mol). *C* is maximum subnetwork size. **a**, Combined reaction sets at *C*=15. Squares denote matching lower and upper bounds. Under TFA (*δ* >0), zero-Gibbs-energy transport reactions (Htex, H2Otex, H2Otpp) cannot carry flux; sizes 15–17 are infeasible and the minimum becomes 18. **b**, Entner–Doudoroff enzymes EDD and EDA are excluded at *C*=15 and confirmed at 16 under TFA (*δ* =0), and excluded at 18 and confirmed at 19 under TFA (*δ* >0), with complete sets of 19 and 27 reactions. The right column gives the reaction count: a single complete value or a range from confirmed to not-yet-excluded reactions. At *C*=16, the complete 24-reaction FBA set bounds loopless and TFA (*δ* =0) alternatives from above. Three verified TFA (*δ* =0) solutions remain feasible at *δ* =1 kJ/mol if zero-Gibbs-energy reactions may operate at equilibrium. **c**, Feasibility of selected FBA flux distributions after adding loopless or TFA (*δ* =0) variables and constraints. Rejection concerns only that fixed distribution, rather than all alternatives. **d**, Recorded operations: solver calls, external proof checks and attempts interrupted before solving, including unsuccessful computations.

Adding constraints can remove feasible flux distributions, so a reaction ruled out by the original FBA constraints remains ruled out after adding loopless or thermodynamic constraints.

Participation must be checked again: a flux distribution that satisfies FBA may fail the additional conditions. With glucose dehydrogenase available, two tested ten-reaction FBA flux distributions cannot be extended to TFA (*δ* =0) solutions. This excludes those particular distributions, not every ten-reaction TFA (*δ* =0) network. A verified 15-reaction solution exists, leaving the TFA (*δ* =0) minimum between ten and 15.

With a positive driving-force margin (δ = 10⁻³ or 1 kJ mol⁻¹), the minimum without glucose dehydrogenase rose to 18 and its complete set contained 19 reactions. The model produced ethanol in place of D-lactate. EDD and EDA were excluded at 18 and entered the complete 27-reaction set at 19. Their entry therefore remained one reaction above the minimum. The shift arose when the margin blocked three water and proton transport reactions assigned zero Gibbs energy (Fig 4 and S1 Appendix, Section 5.11).

### Task and size determine the EDD requirement

The requirement for EDD depends on the task and the size limit. Adding pyruvate export of at least 0.1 mmol *g DW ^−^*^1^ *h^−^* ^1^ to ATP maintenance raised the *P. putida* minimum from ten to 22 in the same 125-reaction selection (Table 1). We tested EDD directly even where the combined set remained incomplete.

**Table 1.** Minimum sizes and reaction sets.

| **Model and allowed reactions** | **Task** | **Constraints** | **Minimum size or upper bound** | **Size limit** *C* | **Combined reaction-set size** |
|---|---|---|---|---|---|
| iJN1462, 125 | ATP maintenance | FBA | 10 | 10, 16, 24 | 11, 42, 79; complete |
| iJN1462, 125 | Pyruvate export | FBA | 22 | 22 | 23–114; incomplete |
| iML1515, 163; GLCDpp available | ATP maintenance | FBA | 10 | 10 | 11; complete |
| iML1515, 163; GLCDpp unavailable | ATP maintenance | FBA | 15 | 15, 16 | 16, 24; complete |
| iML1515, 163; GLCDpp unavailable | ATP maintenance | TFA, *δ* >0 | 18 | 18, 19 | 19, 27; complete |
| iML1515, 1,201 | ATP maintenance | FBA | 10 | 10 | 11; complete |
| iML1515, all 2,373 counted reactions | ATP maintenance | FBA | ≤10 | 10 | 11–2,193; incomplete |
| iML1515, 595 or all 2,373 | Lysine production | FBA | ≤38 | 39, 43 | Incomplete |

A feasible export solution using EDD and a checked proof with EDD disabled establish the requirement at sizes 22–29 under both FBA and loopless constraints (Fig 5). At size 30, a verified EDD-free solution makes the reaction optional. ATP maintenance admits alternatives with and without EDD from size 22 in the tested range. The extended tests through size 30 use the activity threshold 10*^−^* ^7^. Available higher-threshold checks agree (S1 Appendix, Section 5).

**Fig 5.**
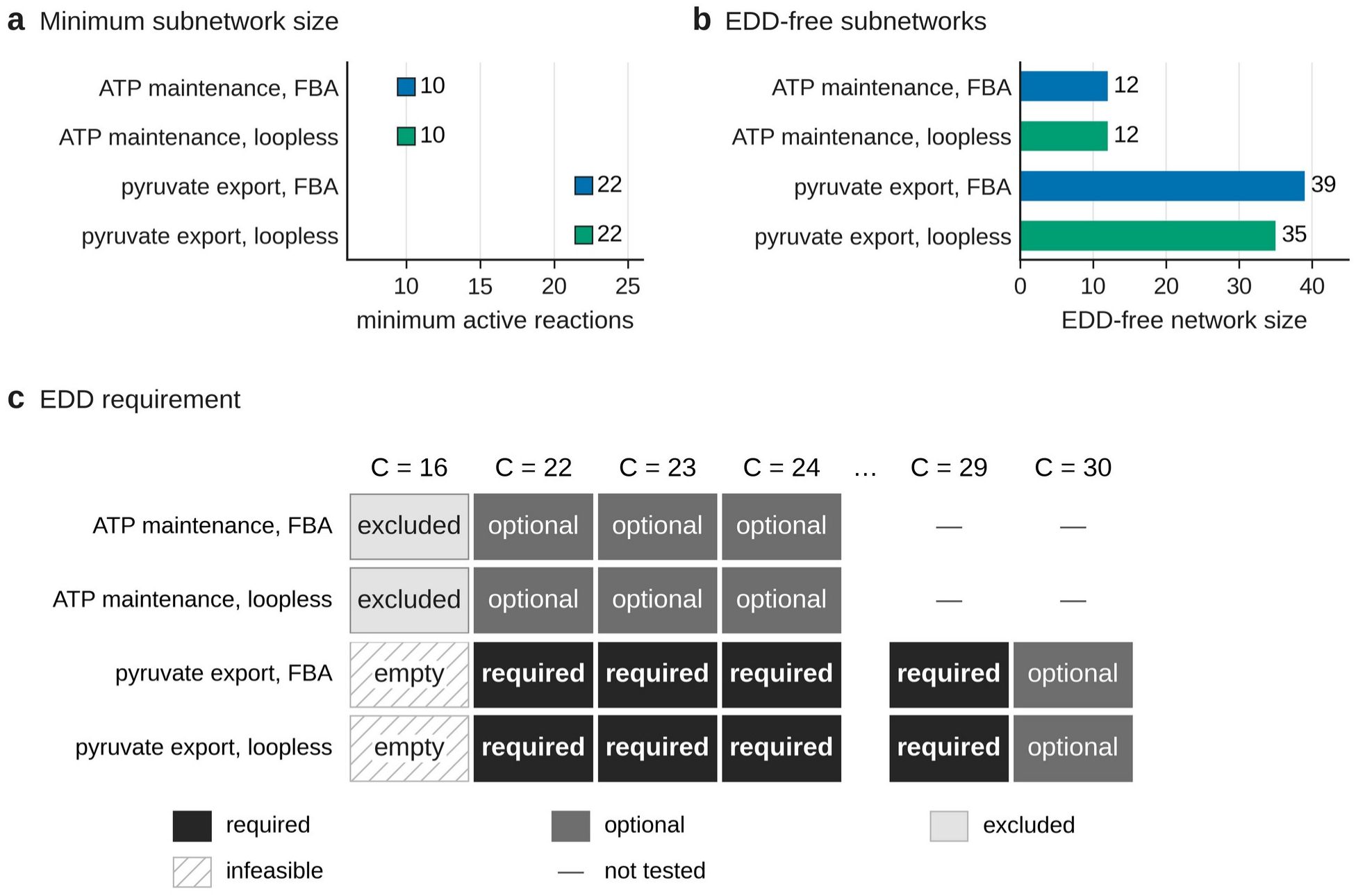
The EDD requirement depends on task and size. Both nongrowing iJN1462 analyses retain all 2,145 metabolite mass-balance equations, fix ATP maintenance at 0.92 and permit glucose uptake up to ten; the second additionally requires at least 0.1 pyruvate export (flux units: mmol *g DW ^−^*^1^ *h^−^* ^1^). Only 125 reactions are allowed to be active; all 2,546 counted reaction identities remain represented. FBA, flux balance analysis; loopless, FBA excluding internal cycles; EDD, 6-phosphogluconate dehydratase. *C* is maximum subnetwork size. **a**, Verified minimum-size bounds at activity threshold 10*^−^* ^7^, identical at 10*^−^* ^6^. Squares indicate matching lower and upper bounds. **b**, Verified flux distributions with EDD inactive in the unrestricted model without a size limit; displayed sizes are feasible upper bounds, not proven minima. **c**, EDD classification at 10*^−^* ^7^: required, active in every admissible subnetwork; optional, alternatives exist with and without EDD; excluded, active in none; empty/hatched, no feasible subnetwork; dash, not tested. Earlier classifications (export *C ≤* 23, maintenance *C≤* 24) agree at 10*^−^* ^6^. A requirement needs both a feasible solution and an independently checked proof that no EDD-free solution exists. Within the allowed reaction set, EDD-free export first becomes feasible at *C*=30. Complete ATP-maintenance FBA reaction sets contain 42, 54, 70 and 79 reactions at *C*=16, 22, 23 and 24. A reaction requirement under these constraints is not a gene-essentiality prediction.

*P. putida* lacks 6-phosphofructokinase, uses the Entner–Doudoroff pathway for glucose catabolism, and *edd* and *eda* mutants cannot grow on glucose ^40–44^. Nevertheless, the unrestricted reconstruction admits verified EDD-free solutions with 12 counted reactions for maintenance and 39 for export; a 35-reaction export solution also satisfies loopless constraints. These searches establish feasible sizes, not global minima.

Separate growth simulations make the model discrepancy explicit. On glucose, iJN1462 predicts growth of *Δedd*, *Δeda* and *ΔgapA ΔgapB Δedd* at 97.8% of the wild-type rate: 0.959 versus 0.980 *h^−^* ^1^. Loopless constraints give the same prediction; exactly checked flux distributions support growth of at least 0.862 *h^−^* ^1^. The model bypass oxidises glucose through a cyclic oxidative pentose phosphate pathway, with reverse phosphoglucose isomerase returning fructose 6-phosphate to glucose 6-phosphate. On succinate, the model predicts equal wild-type and *Δedd* growth of 0.529 *h^−^* ^1^, consistent with the observed absence of a defect.

The glucose false positive was already reported in the iJN1462 validation, and related pentose-phosphate replenishment was described in its predecessor ^34,45^. Here, the analysis identifies the network-size dependence of the EDD requirement and the explicit flux distribution enabling the bypass. It also shows that the bypass survives the reported lethal combination of *gapA*, *gapB* and *edd* deletions ^44^; the reconstruction then uses an NADP-dependent glyceraldehyde-3-phosphate dehydrogenase. A further histidine-related bypass after an additional deletion is documented in S1 Appendix, Section 5. An EDD requirement under a stated size limit is therefore conditional on that analysis; it cannot by itself establish gene essentiality in the organism.

### Verified bypasses guide model curation

Exact verification identified short routes behind false growth predictions and distinguished corrections that eliminated the specified task from fixes that left a bypass. We studied five cases and one published positive control in the complete reconstructions, with cases and corrections fixed before the first CENSUS calculation (Methods). Each mutant had to synthesise its missing precursor at 0.1 mmol *g DW ^−^*^1^ *h^−^* ^1^ with zero biomass flux (Table 2). Unlike the analyses above, no reaction selection was imposed, and subnetwork size counts only reactions confined to one compartment; transport and other reactions spanning compartments remain constrained but uncounted (Box 1).

**Table 2.** Smallest verified routes and model corrections.

| **Model and gene** | **Precursor** | **Smallest verified route** | **Route highlights** | **Pre-specified correction** | **Alternative fix** | **Blind held-out test** |
|---|---|---|---|---|---|---|
| iML1515 *gpsA* | Glycerol 3-phosphate | 9 | GAPP, ALCD19, GLYK | GLYK off on glucose; rules out the task | FBA-traced fix also rules out the task | Not testable<sup>a</sup> |
| iML1515 *folD* | Formyl transfer | 9 | FTHFLi with formate from PFL | FTHFLi removed, GARFT forward only; rules out the task | FBA-traced fix leaves a 10-reaction route | Not testable<sup>a</sup> |
| iML1515 *prs* | PRPP | 10 | PPM, R1PK, R15BPK | R1PK removed; rules out the task | FBA-traced fix also rules out the task | Not testable<sup>a</sup> |
| iJN1462 *carAB* | Carbamoyl phosphate | 12 | CBMKr, synthetic direction | CBMKr catabolic only; rules out the task | FBA-traced fix also rules out the task | 146 false growth predictions fixed, none added, *p*=0.005 |
| iJN1462 *proB* | Proline | ≤22 | NACODA or ORNCD routes | ORNCD off on glucose; leaves a 22-reaction NACODA route | FBA-traced fix rules out the task<sup>b</sup> | No change |
| iML1515 *carA*/*carB* (control) | Carbamoyl phosphate | 6 | CBMKr, synthetic direction | CBMKr catabolic only, OXAMTC removed; rules out the task | Published single fix and FBA-traced fix leave a 42-reaction route | Control |

We established minimum bypass sizes of nine reactions for gpsA and folD, ten for prs, six for the *E. coli* carA/carB control and 12 for *P. putida* carAB (Fig 6a). The 22-reaction proB route provides a feasible upper bound. The proof excluding sizes up to 21 exceeded the memory limit. The routes pointed to specific activities: glycerol kinase without gpsA, a gene-less formate–tetrahydrofolate ligase without folD, and an unassigned ribose 1-phosphokinase with PhnN without prs. Carbamate kinase ran in its synthetic direction in both carbamoyl-phosphate cases.

**Fig 6.**
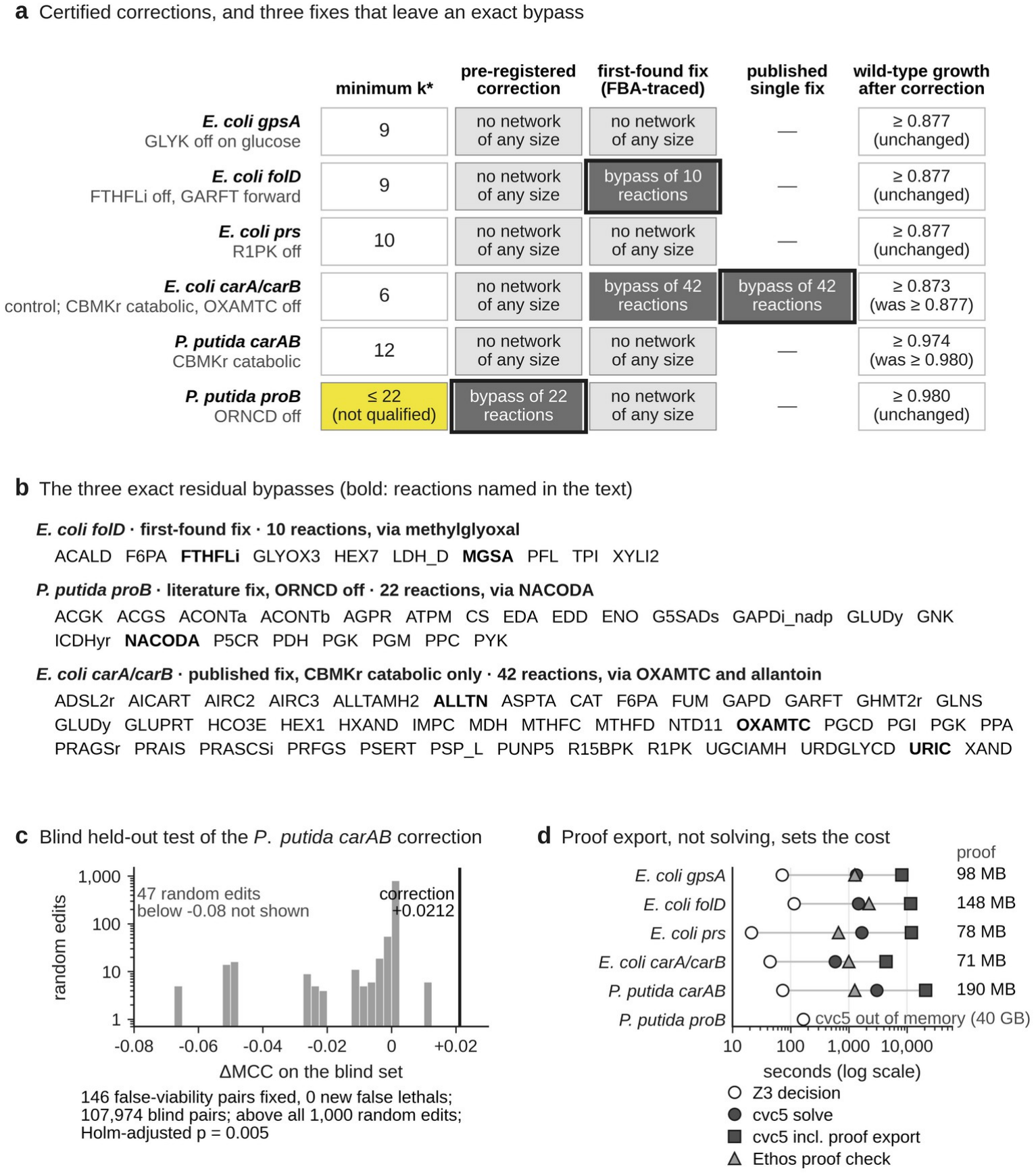
Verified bypasses and model corrections. The curation pilot tests six false viability predictions in full models at activity threshold 10*^−^* ^3^. Sizes count only reactions confined to one compartment; transport and other reactions spanning compartments are constrained but uncounted. **a**, Smallest verified bypasses and the routes remaining after each correction. Checked proofs establish the minima except proB (yellow). Light cells indicate certified exclusion of every route meeting the specified precursor task, without a size limit. Dark cells indicate verified residual bypasses. Growth is a checked lower bound for the corrected wild type. **b**, Reaction identifiers in the outlined residual bypasses. **c**, Held-out carAB correction for *P. putida*, shown as the change in Matthews correlation coefficient against 1,000 matched random edits across 107,974 gene–condition pairs. **d**, Solving, proof export and checking for minimum-size proofs. Section 4 of S1 Appendix gives the cases, reaction identifiers and verification settings.

Biochemical evidence motivated each pre-specified correction ^46–54^. For gpsA, folD, prs, carAB and the control, an exact Farkas certificate and an independently checked proof rule out every route meeting the specified precursor task, with no size limit. Separate checked distributions support wild-type growth after correction at no less than 0.872 *h^−^* ^1^ in *E. coli* and 0.974 *h^−^* ^1^ in *P. putida* (S1 Appendix, Section 4).

Three fixes left verified bypasses. A fix traced from one FBA solution for *folD*, blocking 15 reactions used by the mutant but not by the wild type, leaves a verified ten-reaction route through methylglyoxal synthase and the same gene-less ligase. Removing ornithine cyclodeaminase, the literature-based correction for *proB*, leaves a verified 22-reaction route through the reaction NACODA. iJN1462 annotates NACODA as *N*-acetylornithine deacetylase (PP_5186) but writes it as the deacetylation of *N*-acetylglutamate 5-semialdehyde to glutamate 5-semialdehyde. Arginine-pathway steps therefore supply proline precursors without ProB and ProA. Annotation and stoichiometry disagree, which makes this reaction a curation lead; the same identifier was flagged for *proB* in *E. coli* models ^52,55^. For the control, the published single fix restricts carbamate kinase to its catabolic direction ^52^. It leaves a verified 42-reaction route through oxamate transcarbamoylase and allantoin degradation, consistent with GrowMatch suppressing both reactions ^55^. Each fix removes the route that prompted it, and a verified route still meets the specified precursor task. A feasibility test of the corrected mutant shows only that some route remains; the verified flux distribution names its reactions, which are the next candidates for curation (Table 2; Fig 6a,b).

We evaluated the corrections on held-out data that were not used to choose them (Fig 6c). For *P. putida*, the held-out set contained 96 randomly barcoded transposon-insertion sequencing (RB-TnSeq) conditions ^56,57^ with 107,974 labelled gene–condition pairs. The carAB correction fixed 146 false growth predictions, 132 of them on robust labels, and introduced no new false non-growth predictions. The Matthews correlation coefficient increased by 0.021. None of 1,000 random edits matched in number and type performed as well (Holm-adjusted empirical *p* = 0.005 across the five cases). The result held at two alternative growth thresholds and without the TOL plasmid genes that iJN1462 contains although *P. putida* KT2440 lacks them. Because only two genes change, this is one curation finding observed in many conditions. The 42 residual carAB errors were in arginine-containing conditions. The proB correction changed no prediction. The *E. coli* genes gpsA, folD and prs lack Keio deletion mutants ^58^. The held-out screen on 29 carbon sources ^59^ therefore showed only that their corrections changed no other prediction. Literature tests were examined during design and are therefore not held out: the corrected models agreed with 8 of 8 prs, 4 of 4 gpsA and 3 of 6 folD observations, compared with 1, 2 and 2 before correction (S1 Appendix, Section 4.6).

Sizes follow the curation pilot’s counting rule: every reaction confined to one compartment is counted except exchange, demand, sink and biomass reactions; transport and other reactions spanning compartments remain constrained but uncounted. The activity threshold was 10*^−^* ^3^. Checked proofs establish each minimum except proB, which has a verified upper bound. Exclusions cover all routes meeting the specified precursor task, without a size limit or an activity cutoff. Residual routes are verified flux distributions. The held-out test compares corrections with 1,000 matched random edits using a Holm-adjusted empirical *p*. Superscript a marks genes without a Keio mutant. Superscript b marks a fix that blocks arginine-biosynthesis steps. S1 Appendix, Section 4 gives reaction identifiers and evaluation settings.

The combined set remained incomplete in every curation case, even with limits at the smallest verified size and one or two reactions above it. In these complete reconstructions, we could prove several minimum sizes before we could verify every participating reaction. The proof and solver costs are reported in Fig 6d and S1 Appendix, Section 4.

### Exact checks qualify numerical results

Exact checks exposed exclusions that depended on the numerical formulation and activity threshold. In acetate-to-lysine production, an earlier numerical search excluded every reaction outside a 39-reaction starting network. Replacing cytochrome bo3 oxidase with cytochrome bd oxidase gave another 39-reaction network. Exact substitution verified the alternative, including the previously excluded reaction (S1 Appendix, Fig M and Section 3).

At an activity threshold of 10*^−^* ^7^, the tested Gurobi formulation reported a combined reaction set smaller than the exact reference in nine of 16 model-condition and size-limit combinations. The formulation links flux to binary activity using flux bounds of 100. At an integrality tolerance of 10*^−^* ^9^, an indicator accepted as zero can still permit flux of 10*^−^* ^7^, equal to the activity threshold. This explains the observed activity leakage in returned solutions; the internal cause of every incorrect infeasibility result was not established.

When the activity threshold increased to 10*^−^* ^3^, the same comparison recovered the correct combined reaction sets in all 16 cases. Every returned network passed the exact check, and a formulation using Gurobi’s indicator constraints also matched all 16 references. The threshold alone does not guarantee agreement, however: in the complete models of the curation pilot, the linear formulation reported six incorrect infeasibility results at 10*^−^* ^3^, whereas the indicator formulation agreed with every decided exact result. Other errors in the earlier analyses arose from our own formulation choices. The detailed checks targeted selected doubtful or important results and do not provide a general error rate for Gurobi (S1 Appendix, Section 5).

These results support carefully formulated numerical MILP analysis. The additional exact procedure addresses a narrower question: can an exclusion be checked independently for the saved mathematical problem, without accepting residual errors within solver tolerances? A numerical result is reported with its solver and settings; a reaction set is called *independently verified complete* only when the proof checks of Box 2 also succeed.

### Discovery and verification have different costs

Finding new reactions and proving completeness can have different computational costs. On the *E. coli* core model at size limits 34 and 37, CENSUS and a reference implementation of Meneco/Fluto-style direct search found the same complete FBA sets (Fig 7a). For the 71-reaction set at size 37, the reference search took 31–41 s, and CENSUS took 19–22 searches and 23–53 s; neither completed that condition within 30 s. An earlier difference obtained with a 12-search cap disappeared when the cap was removed (S1 Appendix, Section 5.14).

**Fig 7.**
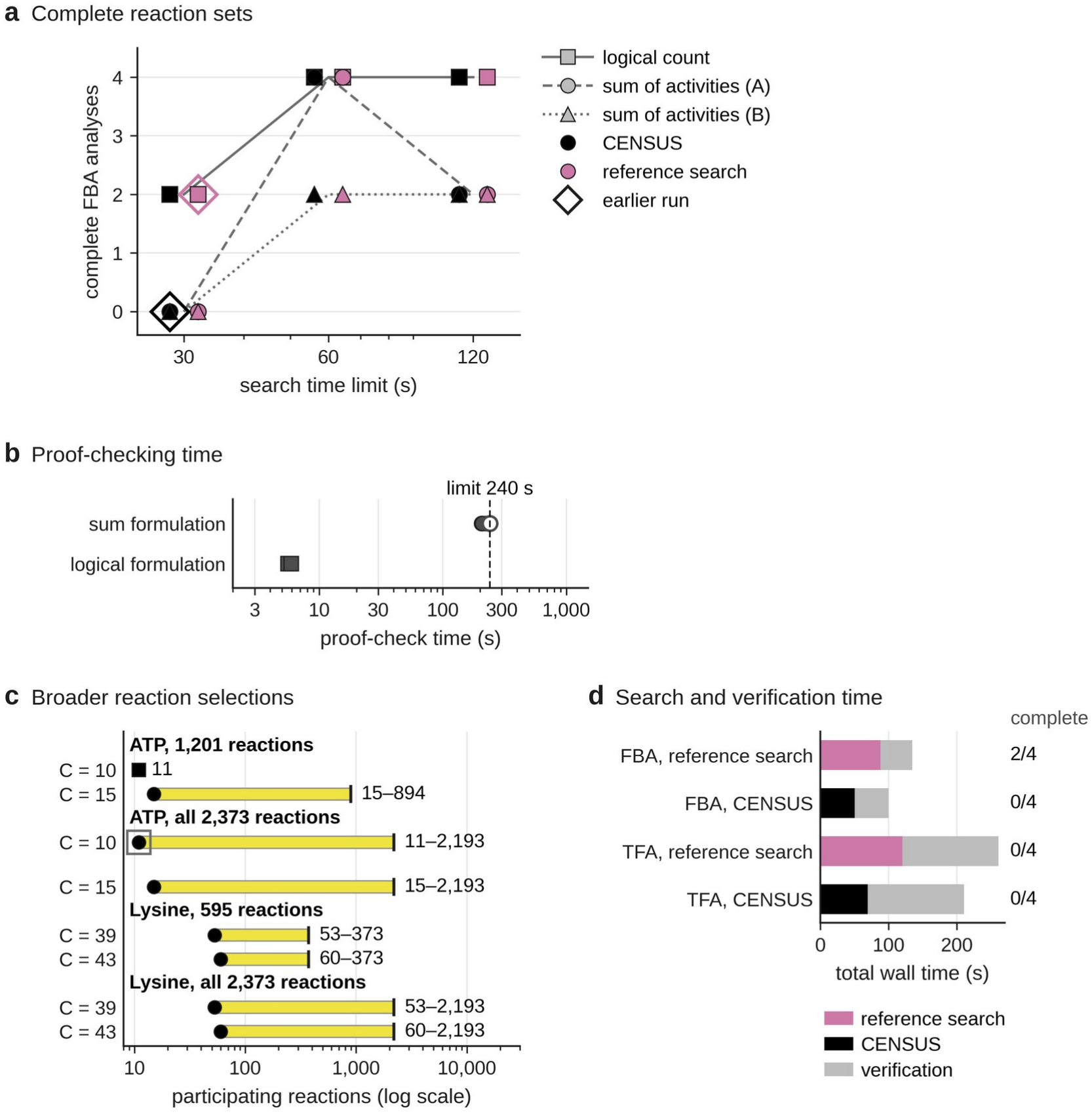
Search costs and the reach of verification. Core-model FBA/TFA at size limits *C*=34 and 37, two random search initialisations. The reference search implements the direct-search procedure associated with Meneco and Fluto; the original packages were not timed. **a**, Complete FBA reaction sets against search time, without a search-count cap. The active-reaction limit is expressed by a sum of activity indicators or equivalent logical decisions. Sum settings A/B use solver/checker limits of 60/240 and 20/120 s; logical counting uses 60 or 300 s solving and 900 s checking (same outcomes). CENSUS points are offset left, reference points right. Both complete the same conditions. Diamonds show the earlier 30 s run with a 12-search cap. TFA sets remain incomplete. **b**, Identical final test over 40 unresolved reactions at *C*=34. The sum formulation gives four successful checks at 206–232 s and five 240 s timeouts (open circles); the logical formulation gives two successful checks at 5.6–5.9 s. Vertical line, checker limit. **c**, Broader ATP-maintenance and lysine analyses. Bars span confirmed to not-yet-excluded counts; filled square, independently verified complete set; hollow square, numerical completeness without a completed independent proof. **d**, Earlier 30 s comparison: summed wall time; grey, proof verification; right-hand labels, complete sets out of four.

At size 34, both searches leave the same final question: can any of 40 still-unresolved reactions participate? We represent the active-reaction limit in two equivalent ways. One sums numerical activity indicators, as in the usual MILP count. The other uses additional true/false decisions to impose the same limit. They describe identical metabolic constraints. The first representation produced proofs whose independent checks took 206–232 s or exceeded 240 s; the second took about six seconds (Fig 7b). Finding the participating reactions therefore does not ensure that completeness can be independently verified within the available time.

Neither search returned a TFA solution within 120 s in that comparison. A separate exact calculation verified a 36-reaction solution at size limit 37, so the earlier failures to find a solution do not establish infeasibility. The comparison settings, proof formats and unsuccessful attempts are in S1 Appendix, Sections 2, 3 and 5.

### The benchmark certifies FBA reaction sets

In the controlled core-model benchmark, the campaign reached its 6 h limit after 17 of 45 planned runs: 6 runs completed and 11 were stopped at the 1,800 s run limit and are therefore censored (S1 Appendix, Table M and Fig O). Exhaustive FBA support enumeration and CENSUS each established complete reaction unions of 65 and 71 reactions at size limits 36 and 37, supported by exactly validated witnesses and a checked infeasibility proof. Enumeration certified 508 and 3,208 supports, respectively. At size limit 39, CENSUS certified a 71-reaction union while enumeration left the support count open at a lower bound of 45,893. We could therefore establish all FBA participants even where the full list of supports remained incomplete. In single runs (*n* = 1 per condition), CENSUS reached the certified FBA union in 38.6 s and 13.2 s at size limits 36 and 37, and exhaustive enumeration in 93.6 s and 282.0 s. These timings come from a shared machine and do not establish a general speedup (S1 Appendix, Section 6.6).

### TFA searches leave unresolved reactions

Under TFA with zero driving-force margin, no procedure completed a reaction union within 1,800 s at any size limit in either family. At size limits 36, 37 and 39, exactly validated witnesses confirmed 49, 49 and 58 reactions in the primary family and 58, 60 and 63 in the sensitivity family. The complete FBA sets supplied upper bounds through verified nesting. Within these bounds, two reactions of the primary family were already excluded by earlier exact queries on the identical problem: no TFA solution with at most 37 active counted reactions uses fumarate reductase (FRD7) or succinate dehydrogenase (SUCDi), each shown by a checked proof (S1 Appendix, Sections 6.3 and 10.11). The primary-family upper bounds are therefore 63, 69 and 71 reactions at size limits 36, 37 and 39. Each of the 14 censored direct TFA enumeration and CENSUS runs stopped on one discovery query, which took 85–99% of the run budget in the primary family and about 91–99.8% in the sensitivity family. We rebuilt each of these queries post hoc as a standalone query, including its support cuts or the condition requiring an unseen reaction. The runs saved no query bytes, so each reconstruction is tied to its run by the recorded base SHA-256, the recorded number of cuts or unseen reactions and the shared cut code. Exact evaluation of witnesses found in other runs showed that all 14 queries admit a feasible solution; these steps were searches for a solution, not refutations. The FBA-then-filter procedure ran out of time while testing FBA supports one at a time (264 of 508 and 118 of 3,208 in the primary family). Its filter steps in flight at the deadline remain unresolved, as do three fixed-support diagnostic queries described below. Time to a complete TFA union could not be measured (S1 Appendix, Tables N–Q).

### Sensitivity establishes a minimum and two exclusions

In the sensitivity family, the two near-zero thermodynamic constants for water and acetaldehyde transport are set to exact zero together. Oxygen transport (O2t) was active in 160 of the 257 witness records from the sensitivity campaign and in none of the 186 primary records. These are counts from search pools that differ in what was classified and in throughput, not comparable rates. They establish aerobic feasibility in the sensitivity family. The two edits were made jointly, so no difference is attributed to either one (S1 Appendix, Fig P).

The sensitivity-family TFA minimum is 34. An exact witness establishes feasibility at 34. The certified FBA enumeration at size limit 36 contains no smaller support. Verified nesting makes 34 a lower bound under TFA too. The primary-family minimum remains between 34 and 35.

At size limit 36, FRD7 and SUCDi are excluded in the sensitivity family. The certified FBA enumeration covers every candidate support, and just two of the 508 supports contain either reaction. Z3 and cvc5 found both supports infeasible under sensitivity-family TFA, and Ethos accepted both proofs. By nesting, any TFA support using either reaction would have to be one of those two. This fixed-support route establishes the exclusion only in the sensitivity family and only at size limit 36; the other negative results of the benchmark runs came from Z3 alone and certify no exclusion. At that limit, 58 reactions are confirmed out of an outer set of 63. AKGDH, ME2, SUCCt2_2, SUCCt3 and SUCOAS remain unresolved (S1 Appendix, Tables N and O). In the primary family, the same two reactions are excluded at size limits 36 and 37 by the earlier direct queries. The two families are different models, and neither exclusion is attributed to the transport constants. At size limit 37 the sensitivity family has no corresponding certificate, so FRD7 and SUCDi remain unresolved there.

### Genome-scale verification remains limited

Exact verification established a complete reaction set with 1,201 allowed iML1515 reactions and remained incomplete in the unrestricted reconstruction. For ATP maintenance with glucose dehydrogenase available, we established a minimum of ten and a complete set of 11 at that minimum (Fig 7c). After removing reactions forced to zero, one final proof excluded all 883 remaining candidates outside the confirmed set. A separate proof at size nine established the minimum.

The final proof took 7,667 s to produce and 432 s to check. In the unrestricted model, Gurobi and SCIP reported the same 11-reaction set. The exact procedure left the reaction count between 11 and 2,193 and the minimum unresolved. Both broader ATP-maintenance analyses also remained incomplete at size 15.

For lysine production, a verified 38-reaction solution in both the 595-reaction selection and the unrestricted model gives an upper bound on the minimum. A complete set remains open for both settings (Table 1).

## Discussion

The size series separates the diversity of subnetworks from the diversity of the reactions they can use. In *P. putida*, 56,422 subnetworks of at most 21 reactions used the same 42 reactions as the 1,825 subnetworks of at most 16. A direct search can therefore answer the reaction-availability question even when the number of alternatives grows rapidly.

A combined set gives participation under the specified constraints. Reaction co-occurrence, pathway frequencies and robustness to perturbation are separate questions that require additional analyses. The appropriate calculation depends on which of those quantities is needed.

Near-minimal sets also include feasible additions to a functioning subnetwork. At size limit 16 in *P. putida*, 18 of the 42 participating reactions occur only in subnetworks with a smaller feasible subset. These reactions remain available at the higher activity threshold. The combined set therefore describes the model’s available reactions within the size limit, including reactions the task can do without.

In iML1515, the positive driving-force margin blocked three water and proton transport reactions whose Gibbs energies were fixed at numerical zero. Exempting those three transports preserved the tested 15- and 16-reaction solutions at a margin of 1 kJ mol⁻¹ (S1 Appendix, Section 5.11). We therefore favour an explicit reported rule for reactions whose driving force the model cannot resolve. The core-model benchmark highlights a separate representation choice. Exact arithmetic preserves near-zero constants as stored, so we recommend documenting any rounding or resetting before certifying a model. The effect of tolerance-based solvers on those particular residues remains unmeasured.

The *P. putida* analysis shows how a reaction requirement can depend on task and size. The unrestricted model admits an EDD-free bypass, and the experimental growth defect and model false positive were already known ^34,45^. The explicit oxidative pentose phosphate bypass shows which model capabilities allow the mutant to grow in silico. That makes it possible to distinguish a conditional metabolic requirement from gene essentiality in the organism.

This analysis complements phenotype-based reconciliation and model curation ^55,60–62^. Regulation or enzyme capacities absent from the reconstruction could affect the bypass, including oxidative pentose phosphate flux, 6-phosphogluconate accumulation and HexR-mediated control ^42,44,63,64^. Those explanations remain untested. Loopless constraints retained the bypass. Removing the three reactions whose annotation we questioned (GAPDi_nadp, GLYCTO1 and GLYCLTDy) changed predicted *Δedd* growth by less than 0.002% (S1 Appendix, Section 5.13).

The curation pilot applies the same distinction to proposed fixes. A verified bypass identifies which reactions still let the mutant meet the precursor task. A checked proof can exclude every route that meets that task, and separate flux distributions confirm that the corrected wild type can grow. One correction also improved held-out predictions for two *P. putida* genes. The available held-out data could not test the *E. coli* corrections for genes without viable deletion mutants. These checks complement methods that propose model corrections ^52,55^.

In the numerical comparisons, reliability depended on both the formulation and the activity threshold. A formulation that matched all 16 reference sets at the higher threshold still reported six incorrect infeasibility results in the full-model curation pilot. The indicator formulation agreed with all decided exact results in that pilot. These comparisons concern the models and settings tested. Exact evaluation and proof checking extend earlier work on numerical precision and exact optimisation ^26–32^.

Direct reasoning over feasible alternatives has precedents in metabolic network reconstruction and completion ^4–6,20,21^. Table 3 compares the questions and outputs of related methods. CENSUS combines a defined flux-support family, exact checks of feasible solutions, independently verified exclusions and explicit partial answers. The controlled benchmark shows where a fixed-support result can support a reaction-level claim. We needed verified coverage of every candidate support containing the reaction. A direct reaction query needs no such coverage: in the primary family, one checked proof per reaction excluded FRD7 and SUCDi at size limit 37.

**Table 3.**
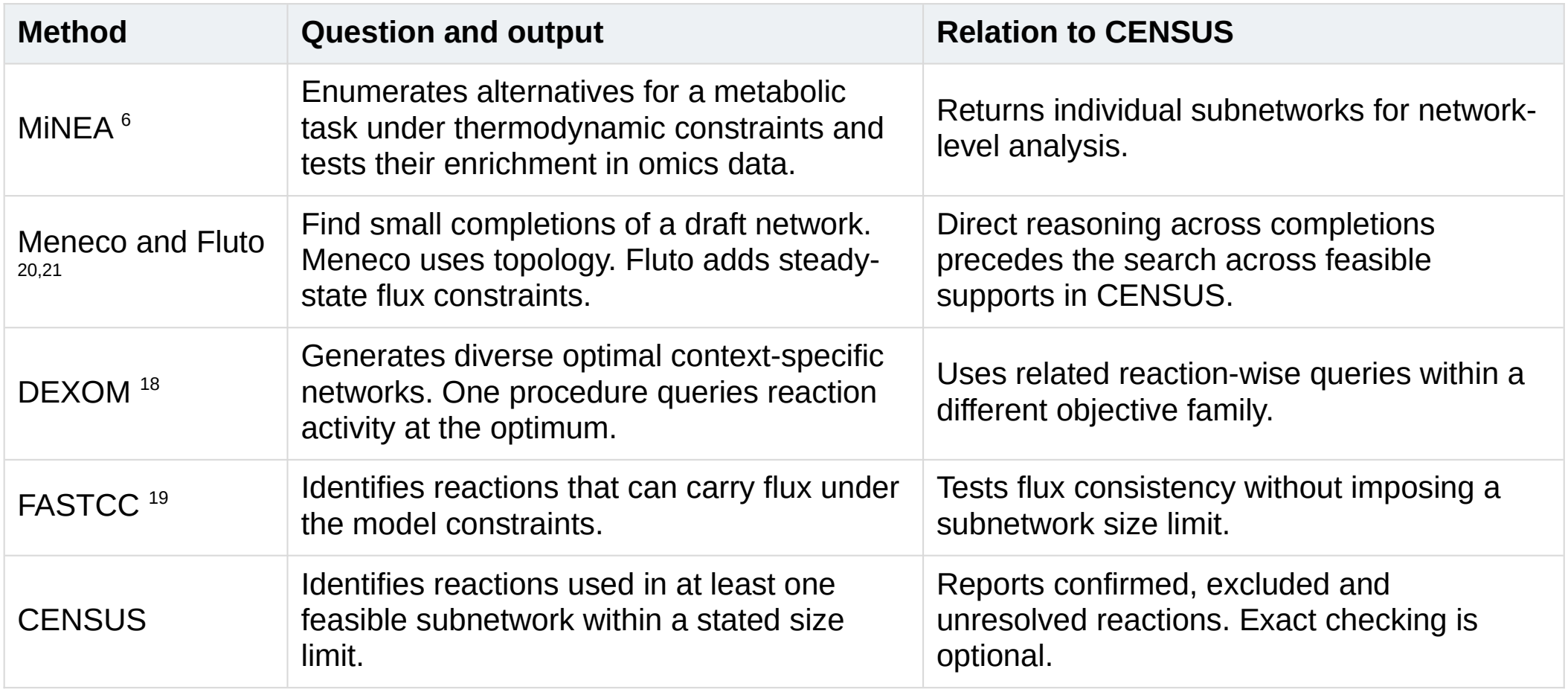
Questions and outputs of related methods.

| **Method** | **Question and output** | **Relation to CENSUS** |
|---|---|---|
| MiNEA<sup>6</sup> | Enumerates alternatives for a metabolic task under thermodynamic constraints and tests their enrichment in omics data. | Returns individual subnetworks for network-level analysis. |
| Meneco and Fluto<sup>20,21</sup> | Find small completions of a draft network. Meneco uses topology. Fluto adds steady-state flux constraints. | Direct reasoning across completions precedes the search across feasible supports in CENSUS. |
| DEXOM<sup>18</sup> | Generates diverse optimal context-specific networks. One procedure queries reaction activity at the optimum. | Uses related reaction-wise queries within a different objective family. |
| FASTCC<sup>19</sup> | Identifies reactions that can carry flux under the model constraints. | Tests flux consistency without imposing a subnetwork size limit. |
| CENSUS | Identifies reactions used in at least one feasible subnetwork within a stated size limit. | Reports confirmed, excluded and unresolved reactions. Exact checking is optional. |

The main computational limit is establishing complete reaction sets under additional constraints or in unrestricted models. In the controlled benchmark, exact witnesses confirmed a subset under TFA and the stalled discovery searches show that finding further feasible supports can be the limiting step. In the curation pilot, proof export dominated the cost of several minimum-size certificates. These observations apply to the implementations and limits tested on a shared machine.

Our conclusions are conditional on the task, allowed reactions, activity threshold, bounds and thermodynamic formulation. Exact checks verify those constraints. Experimental phenotypes and fluxes remain important for assessing whether the available routes describe the organism. The main subnetwork case studies use nongrowing tasks, and the controlled core benchmark uses a fixed biomass-flux threshold in one medium.

CENSUS identifies reactions that can participate across feasible subnetworks of limited size. Exact solutions establish participation and checked proofs establish exclusion. The case studies show how cofactor availability, task and thermodynamic constraints alter the alternatives. The controlled benchmark separates complete FBA unions from partial TFA answers and shows how a complete FBA enumeration can support specific TFA exclusions when coverage is certified.

## Materials and methods

### Models and metabolic tasks

We used two genome-scale reconstructions: *E. coli* iML1515 from BiGG Models and *P. putida* iJN1462 from the supporting information of its publication ^33,34,65,66^. A small constructed network provides a reference whose complete answer can be determined directly. The standard *E. coli* core model provides a smaller metabolic system for comparing computational procedures ^67^. File provenance, reaction selections and full numerical settings are in S1 Appendix, Section 3.

The main bacterial analyses require ATP maintenance or product secretion while biomass flux is fixed to zero. These tasks allow the reaction alternatives to be examined separately from the larger requirement to synthesise every biomass component. They do not describe minimum networks supporting growth. Separate growth simulations test whether an identified bypass explains a model-predicted mutant phenotype.

For *P. putida*, we fix ATP maintenance at 0.92 mmol *g DW ^−^*^1^ *h^−^* ^1^ and cap glucose uptake at ten in the same units. The 125-reaction analysis retains all 2,145 mass-balance equations and fixes all other counted reactions to zero. A second task adds pyruvate export of at least 0.1 mmol *g DW ^−^*^1^ *h^−^* ^1^ to test when 6-phosphogluconate dehydratase (EDD) is required. S1 Appendix, Section 3 gives the reaction-selection rules.

For *E. coli*, ATP maintenance is at least 8.39 mmol *g DW ^−^*^1^ *h^−^* ^1^ and glucose uptake at most ten in the same flux units. An allowed set of 163 central-carbon, energy and transport reactions is used to compare conditions and thermodynamic constraints. This set includes reactions used by earlier numerical solutions; it is therefore not an independently selected genome-wide test. We compare the model with and without flux through periplasmic glucose dehydrogenase, identifier GLCDpp. This enzyme requires pyrroloquinoline quinone (PQQ), a cofactor absent from the simulated medium. Fixing GLCDpp to zero represents its unavailability under those conditions, rather than a gene deletion.

Broader *E. coli* ATP-maintenance analyses allow 1,201 reactions selected from complete annotation categories, or all 2,373 counted reactions. They test whether the result from the smaller selection persists when more alternatives are available, and how far exact verification scales. A glucose-to-lysine task requires lysine production of at least 0.1 mmol *g DW ^−^*^1^ *h^−^* ^1^ and ATP maintenance of at least 6.86 in the same units, using 595 allowed reactions or the unrestricted model. It tests a task requiring a larger subnetwork. All these analyses retain the 1,877 metabolite mass-balance equations of iML1515. Retaining those equations while restricting the allowed reactions does not amount to searching every reaction of the unrestricted reconstruction.

### Subnetwork size and participation

We impose steady-state mass balances *Sv* =0, reaction bounds *ℓ ≤ v≤u* and the metabolic task. *J* is the set of counted reaction identities. Unless stated otherwise, we count a reversible reaction once, and include ATP maintenance and transport. The curation pilot is the one exception: it counts only reactions confined to one compartment, and transport and other reactions spanning compartments remain constrained but uncounted (see Curation pilot). Exchange reactions and artificial product demands still constrain flux and contribute to mass balance, but they contribute zero to the reaction count.

For each *j ∈J*, the binary variable *z _j_* is zero when the reaction is inactive and one when its absolute flux reaches the activity threshold *ε* :

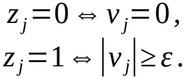

Intermediate nonzero fluxes smaller than *ε* are not admitted. The threshold is part of the model being analysed. It differs from a solver tolerance, which determines how accurately a numerical solver must satisfy the constraints. The main analyses use *ε* =10*^−^* ^7^ mmol *g DW ^−^*^1^ *h^−^* ^1^, with comparisons at 10*^−^* ^6^ and 10*^−^* ^3^.

Under these constraints, minimising the number of active reactions gives

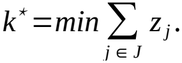

Maximising the number of inactive reactions gives the same minimum size. We then impose a maximum of *C* active counted reactions. The combined reaction set is

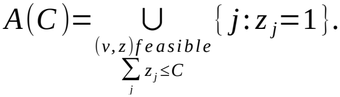

Thus *A*( *k^⋆^*) covers alternative minimum-size subnetworks. *A*( *k^⋆^* +*m*) allows up to *m* additional reactions and also includes larger feasible subnetworks containing reactions unnecessary for the task. For example, if *k^⋆^* =10 and *m*=2, *C*=12 admits subnetworks with ten, eleven or twelve active counted reactions. *C* is an absolute size limit; it need not always equal the minimum plus two. The number of subnetworks, their reaction combinations and reaction frequencies are separate quantities.

Establishing the minimum requires both a feasible solution and evidence that every smaller size is infeasible. For example, a verified 15-reaction solution together with a checked proof that no solution uses 14 or fewer reactions establishes a minimum of 15. If the minimum has not been established, CENSUS can still report valid results at an explicit size limit *C*. Calling these results near-minimal requires an additional bound on the unknown minimum; the corresponding mathematical bounds are given in S1 Appendix, Section 3.

### Direct search for participating reactions

CENSUS starts with an empty list of confirmed reactions, or with reactions from previously found solutions that have been checked against the present constraints. It searches for another feasible subnetwork with at most *C* active reactions and at least one reaction not yet confirmed. In a MILP formulation, the additional condition is

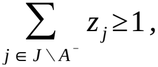

where *A^−^* is the confirmed reaction set. Every accepted solution adds all of its active reactions at once. The search repeats until no additional reaction can be used, or a computational limit is reached (Box 2).

Before the search, reactions fixed to zero or proved zero by exact mass-balance checks are eliminated. Their inactivity follows directly from the constraints. Let *A*^+^ contain the reactions not yet excluded. Then

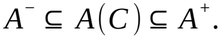

If the two sets coincide, the answer is complete. Otherwise *A*^+^ *∖ A^−^* lists the unresolved reactions. An incomplete list of found reactions therefore remains useful without being presented as the complete answer. Testing each reaction individually provides a comparison procedure: each test requires that one specified reaction carry flux under the same task and size constraints.

### Feasibility and proof checking

We used Gurobi for the conventional MILP comparison. Exact verification can be applied separately. It relies on two forms of evidence.

Z3 and cvc5 use exact rational arithmetic for linear flux constraints with true/false activity decisions. They check the precise values stored in the model, including the exact binary value of any coefficient originally stored as a floating-point number.

For feasibility, we substitute the returned values into every constraint. An exact feasible solution confirms that its active reactions can participate.

For infeasibility, we retain and independently check a mathematical proof that the constraints cannot all hold.

Z3 searches the exact constraints. cvc5 independently checks infeasibility and supplies the proof. Ethos checks the proof against the saved query.

Z3 and cvc5 solve combinations of linear arithmetic and true/false activity conditions, a class of methods called *satisfiability modulo theories* ^68,69^. This representation expresses the same flux constraints and activity decisions used in the metabolic MILP.

We certify an exclusion only when Z3 and cvc5 report infeasibility on the same query and Ethos accepts the proof. A feasible solution from either solver can confirm participation after exact evaluation. Time limits, disagreements and unsuccessful proof checks leave reactions unresolved. S1 Appendix, Section 2 describes the proof formats, solver roles and verification assumptions. Section 3 describes an exact MILP implementation.

### Loopless and thermodynamic constraints

Loopless FBA excludes internal flux cycles by introducing mathematical potentials consistent with the active reaction directions ^70^. These potentials establish the absence of internal cycles; they are not measured Gibbs energies. TFA additionally constrains reaction direction using estimated standard Gibbs energies, metabolite concentrations, compartment conditions and their specified uncertainties ^24,25^. The iML1515 estimates come from the component-contribution method in eQuilibrator ^71,72^.

TFA with zero driving-force margin (*δ* =0) permits flux at zero reaction Gibbs energy. TFA with a positive driving-force margin (*δ* =10*^−^* ^3^ or 1 kJ *m o l^−^*^1^) requires an absolute driving force of at least *δ* for every active reaction with an energy estimate. These alternatives test sensitivity to a modelling assumption; they are not different verification rules. Concentration bounds, compartment conditions, uncertainty representation, energy coverage and treatment of transport reactions are specified in S1 Appendix, Section 3.

Adding loopless or thermodynamic constraints can remove feasible solutions. A reaction excluded in the less constrained model remains excluded if the more constrained model retains the same reaction definitions, balances and flux bounds. In contrast, a feasible flux distribution must be checked again after constraints are added. We verified these relationships before reusing results. Exclusions within a restricted allowed reaction set cannot be transferred to a larger set, because the newly allowed reactions may enable additional alternatives.

### Enumeration and comparison procedures

Enumeration provides a reference for the combined reaction set and a count of the alternative subnetworks. Each distinct active reaction set is excluded after it is found, so that the next solution has a different combination. Every returned flux distribution is checked. Independent verification of enumeration completeness succeeded for the *P. putida* analyses through size 22 and the reported *E. coli* analyses. Counts at *P. putida* sizes 23 and 24 rely on Z3’s infeasibility decision alone; they are distinguished from the independently verified complete reaction sets.

We compare direct search with enumeration and individual reaction tests. We also compare it with a reference implementation of the direct-search procedure used for network completion by Meneco and Fluto. This implementation uses the logical solver clingo and its linear-arithmetic extension clingo-lpx ^73,74^; it is not a timing of the original packages. Both searches receive the same core-model FBA or TFA constraints. Repeated runs use different random initialisations of the search, sometimes called computational seeds; they are not biological replicates. Detailed comparison conditions, time limits and all unsuccessful attempts are retained in S1 Appendix, Sections 3 and 5.

Separate growth calculations use the unrestricted *P. putida* reconstruction and switch off reactions according to the gene–protein–reaction rules of each deletion. Growth optima are numerical Gurobi results, with and without loopless constraints. Feasible flux distributions supporting at least 90% of each numerical optimum are also checked exactly. These calculations inspect the bypass found in the reaction-set analysis; they do not establish minimum growth-supporting subnetworks.

### Controlled FBA and TFA benchmark

We compared the cost of establishing reaction participation with and without thermodynamic constraints on the *E. coli* core model. We used M9 glucose medium, capped glucose uptake at ten and required biomass flux of at least 0.05 mmol gDW⁻¹ h⁻¹. We counted 75 non-exchange reactions by net flux. The support is the set of active counted reactions in a feasible solution. We used the stored binary value of 10*^−^* ^6^ as the activity threshold and the same absolute size limits, *C ∈* {36, 37, 39}, for all procedures. The benchmark compared FBA support enumeration, FBA enumeration followed by TFA feasibility tests on the individual supports, direct TFA enumeration and CENSUS under TFA. CENSUS under FBA served as a control. All procedures used Z3 in exact rational arithmetic with one thread. Each run had a 1,800 s budget including proof export and checking, the campaign had a 6 h limit, and three random initialisations were planned per condition. The size limits were fixed beforehand from the smallest exactly validated TFA solution then available (36 reactions) and were not recomputed.

The primary thermodynamic model retained the archived coefficients and used a zero driving-force margin (δ = 0). We then declared a sensitivity family and set two near-zero thermodynamic constants, for water and acetaldehyde transport, to exact zero together. The FBA constraints and size limits were shared. Both TFA families nested in FBA, so every feasible TFA support was also feasible under FBA. An exact witness established feasibility. Certification of infeasibility required agreement between Z3 and cvc5 and an Ethos-checked proof on the same query. We tested six particular FBA supports under sensitivity-family TFA at *C*=36. The benchmark protocol, parameter changes and run budgets are in S1 Appendix, Section 6. Earlier exact queries for FRD7, FUM, SUCDi and PFK at size limit 37 used the identical primary-family problem; we report the two certified exclusions (FRD7 and SUCDi) with the benchmark bounds, not as benchmark runs (S1 Appendix, Section 10.11).

### Curation pilot

We selected cases where a reconstruction predicts growth for a single-gene mutant reported to be non-growing, the missing precursor is known from supplementation or biochemical evidence, and held-out data are available. We also used a numerical bypass-size screen and included one published positive control. The panel comprised gpsA, folD, prs and the control carA/carB in iML1515, and carAB and proB in iJN1462 ^34,46–48,59,75^. The protocol fixed the cases and corrections before the first CENSUS calculation. We required precursor synthesis of at least 0.1 mmol gDW⁻¹ h⁻¹ at zero biomass flux for each mutant.

We identified and checked bypasses in the full models without a reaction selection. The pilot’s counting rule differs from that of the other analyses: every reaction whose metabolites lie in one compartment was counted, except exchange, demand, sink and biomass reactions, whereas transport and other reactions spanning compartments, including respiration and ATP synthase, remained constrained but uncounted. Amendment A1 recorded that demand pseudo-reactions are uncounted under this rule. The activity threshold was 10*^−^* ^3^. We tested size limits at the minimum and up to two reactions above it, or used the smallest verified size when minimality remained unresolved. To assess each proposed correction, we removed the size and activity limits and checked whether any flux distribution still met the precursor task. Exclusion required an exact Farkas certificate and a checked infeasibility proof. We also checked wild-type growth after each correction and examined fixes based on individual parsimonious FBA solutions.

For held-out evaluation, we used growth of *E. coli* deletion mutants on 29 carbon sources ^59^ and 96 *P. putida* RB-TnSeq conditions other than glucose, acetate and p-coumarate (Fitness Browser, October 2026 release ^56,57^). Held-out labels were not consulted when choosing corrections, and the held-out plan was fixed before evaluation. Model mutants were called non-growing below 0.1 of wild-type growth, with 0.01 and 0.3 as sensitivity analyses. The declared measures were false growth predictions corrected, new false non-growth predictions on robust labels (required to be zero) and the change in the Matthews correlation coefficient, compared with 1,000 random edits matched in number and type, with Holm adjustment across the five cases. Literature tests and RB-TnSeq data examined during design ^34^ are reported as previewed.

Two dated amendments changed neither cases, corrections nor evaluation criteria. A1, made before the first case calculation, recorded implementation decisions, including analysis of iJN1462 as distributed with a plasmid-free sensitivity analysis. A2 followed the failure of every first minimum-size proof within the declared 45-minute limit. It allowed one six-hour retry of each proof, added the size-independent certification of corrections and replaced an unproved minimum by the size of the smallest verified solution in the size limits. S1 Appendix, Section 4 gives the selection criteria, condition exclusions, numerical thresholds and amendments.

### Software and recorded evidence

CENSUS was implemented in Python. The exact analysis uses Z3, cvc5 and Ethos without a commercial solver; the numerical comparisons and growth calculations use Gurobi. Independent checks with COBRApy and python-libsbml confirmed the saved stoichiometric coefficients against the source model files. These checks reused the stated medium and task bounds and therefore did not independently validate their biological choice.

Model specifications, checked flux distributions, proofs, incomplete attempts and computational costs are recorded. The reanalysis scripts reproduce the reported values from saved records. S1 Appendix, Sections 2 and 3 list the software versions, model provenance and reproduction settings.

## Software availability and requirements

Project name:

CENSUS (stoika).

Project home page:

https://github.com/EPFL-LCSB/stoika (release v0.3.0); archived version https://doi.org/10.5281/zenodo.24893663 ^76^

Operating system(s):

Linux (tested); other platforms not tested

Programming language:

Python 3.11

Other requirements:

Z3, cvc5 and Ethos for the additional exact analysis; Gurobi for the numerical comparisons and growth checks. Versions and requirements for the reference comparison are in S1 Appendix, Sections 2 and 3.

License:

Apache License 2.0.

Any restrictions to use by non-academics:

The software is licensed under the Apache License 2.0. Numerical comparisons and growth checks require a separate Gurobi licence. The exact analysis uses open-source tools described in S1 Appendix, Sections 2 and 3.

## Abbreviations

ATPM: ATP maintenance (non-growth ATP hydrolysis) reaction
DHAPT: dihydroxyacetone phosphotransferase
ED: Entner–Doudoroff pathway
EDA: 2-dehydro-3-deoxy-6-phosphogluconate aldolase
EDD: 6-phosphogluconate dehydratase
FBA: flux balance analysis
GLCDpp: periplasmic glucose dehydrogenase
KDPG: 2-keto-3-deoxy-6-phosphogluconate
MILP: mixed-integer linear programming
MCC: Matthews correlation coefficient
MiNEA: Minimum Network Enrichment Analysis
PQQ: pyrroloquinoline quinone
PRPP: 5-phospho-*α*-D-ribose 1-diphosphate (phosphoribosyl diphosphate)
PTS: phosphotransferase system
RB-TnSeq: randomly barcoded transposon-insertion sequencing
TCA: tricarboxylic acid (cycle)
TFA: thermodynamics-based flux analysis

## Author declarations

## Ethics approval and consent to participate

Not applicable.

## Consent for publication

Not applicable.

## Data and code availability

A snapshot of the CENSUS analysis code and computational records is deposited at Zenodo ^76^ (https://doi.org/10.5281/zenodo.24893663; release v0.3.0 of https://github.com/EPFL-LCSB/stoika). Its code is under the Apache License 2.0 and the authors’ records are under the Creative Commons Attribution 4.0 licence (CC BY 4.0); third-party files keep their own terms (the BiGG Models terms for content derived from iML1515, CC BY-NC for content derived from iJN1462). It includes the specified models, medium and task constraints, verified flux distributions, saved constraint files, infeasibility proofs, settings, computational costs and figure source maps. The controlled FBA and TFA benchmark is part of the same snapshot (https://doi.org/10.5281/zenodo.24893663, file census_fba_tfa_benchmark.tar.gz): its protocol, manifests, run ledgers, witnesses, saved queries, infeasibility proofs, checker outputs and reports, together with the earlier direct exact queries and proofs for FRD7 and SUCDi that enter its bounds. Reanalysis scripts reproduce reported quantities from saved records without new optimisation runs; the verification program rechecks saved proofs with the specified Ethos version. Software versions, model provenance and complete settings are given in S1 Appendix, Sections 2 and 3. iML1515 is available from BiGG Models ^65,66^; iJN1462 is from Appendix S3 of its publication ^34^ (listed in BiGG Models as iJN1463). The file checks and identifier updates are documented in S1 Appendix, Section 3. Rerunning the numerical comparisons and growth checks requires Gurobi; the exact analysis and proof checking use open-source software.

## Author contributions

D.J. and V.H. conceptualised the study and developed the methodology. D.J. wrote the software, performed the formal analysis, prepared the visualisations and wrote the first draft. D.J. and V.H. reviewed and edited the manuscript. V.H. supervised the study and acquired funding. All authors read and approved the final manuscript.

## Acknowledgements

ChatGPT (OpenAI) was used to polish grammar and syntax. Claude (Anthropic), through Claude Code, assisted with software development, benchmark scripting, data analysis and drafting of the text. The authors designed the study, reviewed and verified all code, results and text, and take full responsibility for the final manuscript.

## Declaration of generative AI and AI-assisted technologies in the writing process

During the preparation of this work, the authors used ChatGPT (OpenAI) to improve readability and language, and Claude (Anthropic), through Claude Code, to assist with software development, analysis and drafting. The authors reviewed, verified and edited all code and content and take full responsibility for the published article.

## Supporting information

S1 Appendix. Supporting methods, results and figures. Exact verification, model specifications, the curation pilot, additional case-study analyses, the controlled FBA and TFA benchmark (Tables L–Q, Figs O and P), earlier protocols and results, and the figure atlas (Figs A–P).

