## Supplementary material for "CENSUS: Identifying reactions across alternative minimal and near-minimal metabolic networks": S1 Appendix

### S1 Appendix. Supporting methods, results and figures

Supporting information for “CENSUS: Identifying reactions across alternative minimal and near-minimal metabolic networks”


Denis Joly[1] and Vassily Hatzimanikatis[1,*]

[1]Laboratory of Computational Systems Biotechnology, École Polytechnique Fédérale de Lausanne (EPFL), Lausanne, Switzerland.

[*]Correspondence: vassily.hatzimanikatis@epfl.ch.

Denis Joly, ORCID: https://orcid.org/0000-0003-1954-9637.

Vassily Hatzimanikatis, ORCID: https://orcid.org/0000-0001-6432-4694.


#### 1 Guide to the supplement

The main article explains the biological questions, the reaction-set analysis and the additional exact verification. This supplement provides the records and settings needed to examine individual conclusions or reproduce them.

Sections 2 and 3 describe exact verification, model inputs and protocols. Section 4 reports the curation pilot. Section 5 presents additional case-study results, and Section 6 reports the controlled FBA and TFA benchmark. Sections 7, 8, 9 and 10 retain earlier analyses with their original evidence levels. Section 11 contains the figure atlas.

##### 1.1 Reading the historical records

The records sometimes use shorter technical names for quantities described in ordinary metabolic-modelling terms in the main article:

Budget or ceiling

maximum permitted subnetwork size.

Candidate pool

allowed reaction set.

Family

all feasible solutions under one specified set of conditions.

Query

a test of whether a set of constraints has a solution.

Witness or point

a returned flux distribution.

Refutation

a proof that the tested constraints have no solution.

Closure

establishment of a complete reaction set.

Qualified

accepted under the verification rules of the named analysis.

The original meaning of verification must be retained when reading an older record. A numerical constraint check in an early study is not an exact arithmetic check. A solver’s infeasibility decision is distinguished from an independently checked proof. The main article uses exact solution checks and separately checked proofs for its independently verified conclusions.

#### 1.2 What the additional software checks

Z3 and cvc5 are constraint solvers: they seek flux values and reaction-activity decisions satisfying the saved problem. cvc5 can also provide a mathematical proof of infeasibility. Ethos is a separate program that checks the steps of that proof against the saved constraints. SMT-LIB is the file format used for those constraints, and the Cooperating Proof Calculus (CPC) supplies the proof rules used by cvc5 and checked by Ethos. These are representations of the calculation rather than additional biological requirements; their implementation is described in Section 2.

#### 1.3 Scope and reproducibility

The retained computational records include model specifications, returned flux distributions, constraint files, proofs, settings, outcomes and computational costs. Reanalysis reconstructs reported quantities from these records; checking a saved infeasibility proof uses the specified Ethos version. Public deposition is described in the main article’s availability statement. Earlier saved records remain distinguishable from the later checks that confirm, contradict or leave them unresolved.

Figs A–G document the earlier exploratory calculations and diagnostics; no main-article conclusion depends on those figures. Figs H–J show the initial direct-search and thermodynamic analyses. Figs K–N accompany the earlier numerical and exact studies in Section 10. Figs O and P accompany the controlled benchmark of Section 6. The main-article figures are not repeated here.

### 2 Exact verification

This section describes the implementation behind the solution and infeasibility-proof checks in the main Methods. Its purpose is to make the calculation inspectable, including the assumptions on which the independent checking depends. A detailed glossary is provided in Section 3.

The solvers use *satisfiability modulo theories* (SMT), which combines logical on/off decisions with mathematical constraints such as linear equations and inequalities. Boolean means true or false. Rational arithmetic represents numbers as fractions of integers and checks those values without rounding tolerances. A *query* is a saved feasibility test, a *witness* its checked feasible flux distribution, and a *refutation* a proof that no solution exists. The status *UNSAT* (unsatisfiable) means that the solver reports infeasibility.

SMT-LIB is the standard language used to save the tested constraints. The Cooperating Proof Calculus (CPC) is the collection of proof rules used by cvc5 and checked by Ethos. An *encoding* is the way the constraints are represented for the solver. The sum-of-activities and logical-count representations in main-article Fig 7 impose the same limit on active reactions. A checksum, called a digest in the records, detects a change to a saved problem. Checking a proof against that exact problem prevents a proof for different constraints from being accepted.

#### 2.1 Model encoding and independent checks

A true/false activity variable $a_j$ is linked to the flux by

$$
\begin{gathered}
a_j \Leftrightarrow (v_j \geq \varepsilon \vee v_j \leq -\varepsilon), \\
a_j \vee v_j = 0.
\end{gathered}
$$

Here $\vee$ means *or* and $\Leftrightarrow$ means that the two conditions are equivalent. A reaction is inactive at zero flux or active at an absolute flux of at least $\varepsilon$. The number of active reactions is represented either by summing numerical activity indicators or by additional true/false variables that track the count, called a Boolean prefix counter. Every saved coefficient, bound and activity threshold is read as the exact fraction represented by its stored computer value. Z3 4.15.8 and cvc5 1.4.1 independently receive the same solver-independent specification [1,2].

Each returned flux distribution is checked with Python’s `Fraction` arithmetic against every original constraint, bound, activity condition and additional search requirement. Checks cover the saved model, that model before bound tightening, and the original model.

An exclusion is accepted only when both solvers report infeasibility for the same saved test and Ethos accepts cvc5’s complete proof. Exported proofs must contain no unchecked steps. The Ethos version (commit 08e4aa40) uses `--require-proof-of-false` and a reference command linking the proof’s assumptions to the saved SMT-LIB file [3,4]. An independent program reads both solver exports and compares their constraints, including repetitions, with the solver-independent specification. A proof paired with a deliberately weakened input must be rejected.

These checks depend on Ethos, the specified CPC proof rules, the program `census_ref_normalize`, and the independent file reader. The normalisation program puts scalar division and unary negation into equivalent forms so they can be compared. This software has not itself been formally proved correct. Agreement of two solvers also cannot rule out an error in preparing their common input. We therefore check the exported constraints, test rejection of an altered input, and compare every accepted flux distribution with every accepted exclusion for the same conditions. For the *P. putida* size series this compared 310 exclusions with 1,059 flux distributions and found no contradiction.

The saved models were prepared with our in-house loader. A separate check using python-libsbml 5.20.5 and COBRApy 0.29.1 never imports that loader. It found the stoichiometric matrices identical to the model files entry by entry: iML1515, 10,575 nonzero coefficients over 1,877 metabolite balances and 2,712 reactions; iJN1462, 11,642 coefficients over 2,145 balances and

2,929 reactions. Linear programs solved through SciPy’s HiGHS interface gave task optima agreeing within $5.6 \times 10^{-17}$. Medium and task bounds were reused from the saved specifications, so this check does not independently validate their biological choice (Section 5).

The exact solvers can also express nonzero flux, $v_j \neq 0$, without a minimum activity threshold. We kept the threshold for comparison with the numerical formulation. Rechecking all 15 decisive *P. putida* infeasibility problems with $a_j \Leftrightarrow v_j \neq 0$ confirmed those exclusions for any positive threshold.

Two equivalent simplifications were examined: eliminating fluxes proved zero by mass balances, and changing how the active-reaction count is represented. They were introduced in separately declared analyses with longer time limits. Because both settings and limits changed, those runs do not isolate a general effect of the representation. A proof for a fixed flux distribution or reaction set applies only to that restricted problem. To establish that EDD is required, we test the same conditions with $v_{EDD} = 0$ and also establish that a feasible solution exists when EDD is allowed.

#### 2.2 Numerical values and reproducibility

The activity threshold and every saved floating-point coefficient are interpreted as their exact binary-rational values. For example, the threshold labelled $10^{-7}$ is the rational number represented by that saved binary floating-point value, rather than an exact decimal replacement. This convention keeps the checked problem identical to the saved input. It does not claim that biochemical measurements have exact physical values. The main analyses use the recorded thresholds $10^{-7}$, $10^{-6}$ or $10^{-3}$ mmol $gDW^{-1}h^{-1}$ as stated for each analysis.

#### 2.3 Costs in the matched comparison

We compared CENSUS direct reaction search with a brave-reasoning adaptation built on clingo-lpx, an exact-linear-arithmetic extension of an answer-set programming solver, on identical FBA and TFA families of the *E. coli* core model [5] at size limits 34 and 37, threshold $10^{-6}$ and two computational seeds (the main Methods). On the FBA size-37 reaction set of 71 reactions, brave reasoning needed 31 to 41 s of discovery and expansion 19 to 22 feasibility problems (23 to 53 s), so at 30 s neither method closed that target, and at every discovery limit both closed the same targets (Fig 7a of the main article; an earlier run with a 12-feasibility problem expansion cap, Fig 7d of the main article, is discussed in Section 5.14). At size limit 34 both methods always submitted the identical 40-reaction final completeness problem, and closure depended on its qualification encoding: with the arithmetic cardinality encoding, cvc5 timed out in all 12 runs at 20 s and in 3 at 60 s, and the Ethos check took 206 to 232 s or exceeded its 240 s limit, whereas with the equivalent Boolean counter it took about 6 s (Fig 7b of the main article). Neither method found a TFA point within 120 s, but a Boolean-counter feasibility problem found an exact 36-reaction core TFA point at size limit 37 that uses phosphofructokinase, so the TFA size-37 family is nonempty; the certified exclusions of fumarate reductase (FRD7) and succinate dehydrogenase (SUCDi) at that size limit (Section 10.11) therefore lie in a nonempty family. This family is the frozen (primary) family of the controlled benchmark (Section 6): the saved constraint files of both exclusion queries are byte-identical to the benchmark's reconstruction of the same questions. On these targets, search did not decide closure; the qualification encoding and proof checking did.

##### 2.4 Costs in broader models

A broader *E. coli* ATP pool admits 1,201 allowed reactions from complete annotation categories, of which 894 can carry flux after exact zero elimination, and keeps all 1,877 metabolite mass-balance equations (GLCDpp available, threshold $10^{-7}$). Its size-10 reaction set, previously bracketed between 11 and 894, closes exactly at 11. One final completeness problem over the 883 unseen allowed reactions was refuted by Z3 in 18 s and by cvc5 in 7,667 s, and Ethos accepted the 80.8 MB proof in 432 s; an independently checked infeasibility proof at size limit 9 (cvc5 5,981 s, Ethos 407 s, 72.7 MB proof) fixes the minimum at exactly 10 (Table 1 of the main article). The 11 participants are those of the two respiratory networks through GLCDpp and cytochrome $bo_3$ oxidase, the same reaction set as in the 163-reaction allowed set. This pool is about seven times larger than the 163-reaction family and is the largest in which a reaction set closed exactly in this study. Proof checking inside cvc5, not solving, dominated its cost: on the same saved final completeness problem, cvc5 took 1,041 s without producing a proof and 1,069 s when it produced the full proof with its internal proof checking disabled, a proof that Ethos also accepted (397 s); the size-9 feasibility problem behaved alike (850 and 866 s, Ethos 474 s). cvc5’s internal checking, which the external Ethos check makes redundant, thus multiplied the time about sevenfold.

In the unrestricted model (all 2,373 counted reactions, 2,193 after exact zero elimination), neither Z3 nor cvc5 decided the size-10 final completeness problem or the size-9 feasibility problem before the 9,000 s process deadline, and cvc5 failed to finish even without producing a proof. Gurobi with presolve off, NumericFocus 3 and tolerances of $10^{-9}$ declared the residual infeasible in 86.8 s, SCIP with presolve off agreed after 955.9 s, and Gurobi declared size limit 9 infeasible in 60.9 s, so the numerical reaction set is the same 11 reactions. Because Gurobi returned a wrong infeasibility status on the GLCDpp-unavailable variant of the same reconstruction under similar settings (see above), this closure is weak numerical evidence only. At size limit 15 the broader ATP reaction sets remain open, although both pools have complete rational verified flux solutions there. An independent glucose-to-lysine task yields a 38-reaction point that passes both the 595-reaction and the unrestricted audits (Fig 7c of the main article); it is an upper bound, because no minimum lower bound has qualified, and the lysine reaction sets remain open. Exclusions proved in an allowed reaction set never transfer to a larger pool, although verified flux solutions transfer in the opposite direction. Every solver call, external proof check and failed attempt of these studies is recorded with its cost (the main Methods; Sections 5, 8 and 10).

#### 3 Model specifications and protocols

The main article explains the metabolic questions, the direct search and the additional verification procedure. This section supplies the mathematical bounds, model parameters and computational settings needed to reproduce the analyses. Section 2 describes the proof-checking implementation. The numerical matrix at the end of this section gives the detailed results underlying the shorter main-article Table 1.

#### 3.1 Terminology used in the computational records

The following expressions describe how a calculation is represented, solved or checked. They refer to the same flux balances, bounds and reaction-activity conditions used in the main article.

Family.

All feasible flux distributions under one specified model, medium, task, activity threshold, allowed reaction set and size limit.

Support.

The set of reactions carrying nonzero flux in one solution.

Witness or point.

A feasible flux distribution. “Verified” means that it passed the checks specified for that analysis; historical numerical checks are distinguished from exact arithmetic checks.

Query.

One test of whether the constraints admit a solution, possibly with an additional requirement such as activity of a previously unseen reaction.

Residual problem.

The final such test after some participating reactions have already been found.

Refutation.

A mathematical proof that the tested constraints have no simultaneous solution. “Qualified” means accepted by the stated verification procedure; “closed” means that completeness has been established.

Boolean variable or atom.

A true/false decision, such as whether a reaction is active. A numerical activity indicator represents the same decision as zero or one.

Encoding.

The representation of the constraints for a solver. An arithmetic activity count sums numerical indicators; a Boolean prefix counter uses additional true/false decisions to track the number of active reactions. Both can impose the same upper limit on active reactions.

Satisfiability modulo theories (SMT).

A class of constraint-solving methods combining logical decisions with mathematical rules such as linear arithmetic. “SAT” means that a solution exists, “UNSAT” that none exists, and “unknown” that the solver has not decided the problem.

SMT-LIB.

The standard text language used to save the constraints supplied to the exact solvers [6].

Cooperating Proof Calculus (CPC).

The proof rules and output format used by cvc5; Ethos checks proofs expressed using these rules.

Frozen model and digest.

A saved, fixed specification of a calculation and its checksum, a value computed from the file contents to detect changes. Binding a proof to a query means checking it against that exact saved problem.

Audit.

Substitution of the returned flux values into the constraints to check that every condition holds. A native row is an original constraint; a neutral specification is a representation that does not depend on one solver.

Base, child and projection.

The original model, a model with additional restrictions, and the flux distribution obtained after ignoring auxiliary variables. Projection checks establish the relationship between their feasible flux distributions.

Cube and grounding.

A cube fixes the activity of a few reactions to partition a search into separate cases. Grounding expands a logical program into the finite reaction-specific conditions handled by its solver.

Brave reasoning.

Identification of conditions true in at least one solution; here, reactions active in at least one admissible subnetwork.

Root relaxation.

The first linear-programming problem obtained by relaxing a mixed-integer model’s integer requirements.

Parser, normalisation and assertion multiset.

A program that reads a saved problem, conversion of equivalent algebraic expressions to a common form, and the collection of saved constraints including any repetitions.

Trust steps and trusted base.

Unchecked steps in an exported proof, and the software and proof rules on which its independent checking depends. The main article’s accepted proofs contain no such unchecked proof steps; this does not amount to a formal proof that the checking software is correct.

Application programming interface (API).

The programmatic interface used to request a solver calculation.

Seed.

A setting controlling the random initialisation of a search; repeated seeds are computational runs, not biological replicates.

SCIP and VIPR.

SCIP is a mixed-integer optimisation solver with an exact mode. VIPR is the separate program used to check its exported optimisation proofs in the comparison.

Presolve.

Simplification of a model before its main optimisation.

Ledger.

A record of attempted computations, their settings, outcomes and computational costs, including unsuccessful attempts.

#### 3.2 Additional bounds when the minimum is unknown or conditions change

Here $F_{\varepsilon}$ is the set of all feasible flux and activity assignments, and $H_C$ restricts it to at most $C$ active counted reactions. $A^{-}$ denotes confirmed reactions and $A^{+}$ reactions not yet excluded, as in the main Methods. A complete feasible flux distribution checked in exact arithmetic is called a *verified feasible solution*, or *witness* in the computational records. It proves feasibility and supplies an upper bound on $k^{\star}$. An independently checked infeasibility proof supplies a lower bound. If these establish only $L \leq k^{\star} \leq U$, then

$$H_{L+m} \subseteq H_{k^{\star}+m} \subseteq H_{U+m}.$$

A reaction found in a verified solution of size at most $L+m$ therefore participates in the near-minimal alternatives, while a reaction ruled out for all sizes up to $U+m$ cannot participate. A reaction found only at a larger size cannot yet be assigned to the near-minimal set. This is why CENSUS also reports results at explicit size limits even when the minimum is unresolved. An empty list of found solutions does not establish infeasibility.

Solutions from other analyses are reused only after verification against the new task, activity threshold, allowed reactions and size limit. Differences between two conditions also need both bounds. For combined reaction sets $N$ and $G$, the reactions lost between conditions satisfy

$$N^{-} \setminus G^{+} \subseteq N \setminus G \subseteq N^{+} \setminus G^{-}.$$

Subtracting two incomplete lists of confirmed reactions alone does not establish an exact loss.

#### 3.3 Transfer between base and constrained models

Negative evidence transfers from a base to a constrained model when (a sufficient condition) every base variable with its type, row and indicator is present with identical coefficients, child variable and row bounds are no looser, the counted identities are identical, the child activity threshold is no smaller and the child size limit is no larger. Exact projection checks established this for every constrained *E. coli* family, matching 2,712 physical variables, 1,877 native rows and 2,373 counted identities, and for the *P. putida* loopless and higher-threshold families. Witnesses do not transfer automatically to a constrained model; each needs a complete audit there. Exclusions proved in an allowed reaction set never transfer to a larger pool, whereas verified solutions transfer to a larger pool after a complete audit.

#### 3.4 Loopless and thermodynamic layers

Loopless families add unbounded metabolite potentials $\mu$ and internal reaction energies $g = S_{int}^{T}\mu$; forward internal flux requires $g_j \leq -1$ and backward internal flux $g_j \geq 1$ [7]. Boundary reactions are exempt and, unlike the usual internal-reaction set, so is the task reaction (ATPM). Including ATPM in the loop law left every rechecked result unchanged: the *P. putida* loopless minimum (10), its size limit-10 and size limit-11 reaction sets (11 and 17) and the five retained *E. coli* loopless verified solutions at both thresholds; other loopless results were not rechecked. These energies are separating certificates, not measured Gibbs energies.

Our TFA layer follows the formulation of thermodynamics-based flux analysis [8,9] and was built for iML1515 from standard formation energies estimated by the component-contribution method in eQuilibrator [10,11], cached with the code. The environment associated with the cached file contained equilibrator-api 0.6.0, equilibrator-cache 0.6.1 and component-contribution 0.6.0; these versions were inferred from the installed environment, not recorded in the cache. Its recorded parameter checksum matches the component-contribution parameters of Zenodo record 10.5281/zenodo.4013789 (`cc_params.npz`, MD5 `d20c72a4…`, the checksum recorded in the file) and the compound cache of Zenodo record 10.5281/zenodo.4128543. Formation energies are transformed to each compartment’s conditions: pH 7.6 in the cytosol and 7.0 in the periplasm and medium [12], ionic strength 0.25 M in all three compartments [13], and a 150 mV potential difference across the inner membrane with none across the outer membrane; 302 reactions carry a membrane-potential term. Metabolite concentrations lie between 1 $\mu$M and 100 mM in the cytosol and periplasm and between 10 nM and 100 mM in the medium, apart from six metabolites with fixed values. Uncertainty in the standard Gibbs energies of reaction is represented by 2,379 shared standard-normal coordinates of the component-contribution covariance, each bounded at $\pm 1.96$, so that correlated estimates move together. Of the 2,712 reactions of iML1515, 2,375 are not exchange reactions, and removing the two biomass reactions leaves the 2,373 counted identities; 1,735 reactions have an estimate, including 154 of the 163 allowed reactions, and the other 977 carry no thermodynamic constraint. In TFA with zero driving-force margin ($\delta = 0$), direction constraints are non-strict, so flux at $\Delta_r G' = 0$ is admitted. TFA with a positive driving-force margin requires $\left|\Delta_r G'\right| \geq \delta$, with $\delta = 10^{-3}$ or 1 kJ $mol^{-1}$, for every active reaction with an estimate. Three water and proton transport reactions have $\Delta_r G'$ fixed at zero, or within $10^{-14}$ kJ $mol^{-1}$ of it, so the FBA family with these three reactions fixed to zero contains the positive-margin family; infeasibility proofs in that FBA family bound the minimum and reaction set with a positive margin from outside, and its verified solutions were lifted exactly into the positive-margin family. FBA and TFA base models have identical balance rows and flux bounds.

##### 3.5 Models, tasks and allowed reaction sets

We use reconstruction identifiers in formulas and figures. In iML1515, GLCDpp denotes periplasmic glucose dehydrogenase, which requires the cofactor pyrroloquinoline quinone (PQQ). The Entner–Doudoroff reactions EDD and EDA denote 6-phosphogluconate dehydratase and 2-dehydro-3-deoxy-6-phosphogluconate aldolase, respectively.

iML1515 is the BiGG Models JSON file [14,15]; the copy used here is identical to the file served by BiGG Models on 9 October 2026 apart from a trailing newline. iJN1462 is the SBML file of Appendix S3 of its publication [16], retrieved through the Europe PMC supplementary-files service (PMC7078882; the file our acquisition record verified on 11 September 2026), with two reaction identifiers stripped of a trailing underscore (`R_EX_zn2_e_`, `R_sink_pqqA_kt_c_`) and one empty compartment removed; no stoichiometric coefficient or bound differs. The *E. coli* iML1515 ATP task fixes biomass to zero, allows glucose uptake of at most 10, requires ATP hydrolysis (ATPM) of at least 8.39 and caps flux bounds at 100; fluxes are in mmol $gDW^{-1}h^{-1}$ [17]. The 163-reaction allowed set comprises eight complete subsystem annotations (glycolysis/gluconeogenesis, pentose phosphate pathway, citric acid cycle, pyruvate metabolism, oxidative phosphorylation, anaplerotic reactions, glyoxylate metabolism and methylglyoxal metabolism), two anchors (ATPM and dihydroxyacetone phosphotransferase, DHAPT) and 28 transport reactions. It was declared before the exact phase and includes anchors and transports used by earlier numerical solutions of the same task. All other counted reactions are fixed to zero, while all 1,877 mass-balance equations, 2,712 variables and 2,373 counted identities are retained. The GLCDpp-unavailable variant fixes GLCDpp to zero and changes nothing else; it is a model variant motivated by PQQ biochemistry [18,19], not a simulated knockout of either gene. Common maximum subnetwork sizes are 10, 11, 15 and 16. Broader ATP pools admit 1,201 allowed reactions from complete annotation categories or all 2,373 counted reactions, with size limits 10 and 15. The lysine task uses glucose, requires a lysine demand of at least 0.1 that is not counted and retains the reconstruction’s ATPM lower bound of 6.86; its pools admit 595 allowed reactions (central-carbon, amino-acid, nitrogen and inorganic-ion categories and declared transports) or all 2,373 counted reactions, with size limits 39 and 43. The earlier acetate-to-lysine task allows acetate uptake of at most 30.

The *P. putida* iJN1462 tasks use the recorded defined medium and cap of 100 [16], fix biomass to zero, restore the reconstruction’s fixed ATPM of 0.92, allow glucose uptake of at most 10 and close $CO_2$ and bicarbonate uptake. The export task additionally requires pyruvate export of at least 0.1. The allowed reaction set is defined by the 106 metabolites of 107 anchor reactions: the 89 identifiers of the *E. coli* 163-reaction allowed set that occur in iJN1462, plus 18 organism-specific glucose, redox and respiration anchors. Every counted reaction whose metabolites lie within this set is admitted, which adds 18 reactions to the anchors and gives 125 allowed reactions; all 2,145 mass-balance equations and 2,546 counted identities are retained, and no solver outcome determined pool membership. Minimum search started at size limit 32 with bisection; reaction sets were tested at the verified feasible upper size limit, one above it and the common size limit 16.

Full-reconstruction EDD-free feasibility problems impose no size limit and supply positives only after a complete counted-threshold audit. Protocol details and continuation limits are in Section 7.

#### 3.6 Budget series, per-reaction baseline and exact MILP replay

The size limit series used the frozen *P. putida* maintenance FBA family at threshold $10^{-7}$ and size limits 10 to 24, one process and call record per size limit, starting only from the earlier 10-reaction minimum network, with 600 s per exact solver, 900 s per proof check and at most 64 reaction set feasibility problems; the same family was rerun at threshold $10^{-3}$. A solver-free monitor compared every accepted point with every qualified infeasibility proof of the same family; across 310 qualified exclusions and 1,059 exact points it found no contradiction. The per-reaction baseline asked, for each allowed reaction $j$, whether a network within the size limit activates $j$, under the same evidence gate with 30 s per solver and 180 s per check (30 s and 150 s for *E. coli*), followed by one rerun at 90 s and 360 s of any unresolved feasibility problem. The exact MILP replay re-derived 17 qualified infeasibility proofs and 4 positive controls from their frozen specifications (reproducing every specification digest), encoded activity as $a = f + b$, $v \geq \varepsilon f + \ell b$, $v \leq u f - \varepsilon b$ with binary $a, f, b$, whose projection equals the exact constraint formulation for finite bounds, and solved them with exact SCIP 10.0.2. The certified setting disabled presolving, cutting planes and conflict analysis and checked each certificate with VIPR [20]; the default exact setting kept them and produced no checkable certificate. Each run had 600 s.

#### 3.7 Exact network enumeration and numerical comparator

To count networks, Z3 enumerated the frozen *P. putida* maintenance FBA family and both *E. coli* ATP families at threshold $10^{-7}$ over exact rationals with the Boolean prefix counter, one network size at a time. Each returned rational point was checked against the frozen, untightened and original models, and a blocking clause then excluded exactly its support, until Z3 reported UNSAT. $N(C)$ is the number of distinct supports with at most $C$ active counted reactions, minimal and non-minimal; a support is inclusion-minimal if no other support of the family is a proper subset of it. For each size, the feasibility problem for a further support of that size that differs from every enumerated one passed the verification procedure (Z3 and cvc5 reporting infeasibility and an Ethos-checked proof) for *P. putida* sizes 10–22, *E. coli* GLCDpp-available sizes 10–16 and GLCDpp-unavailable sizes 14–16. At size 23 this feasibility problem, with 68,290 blocked supports, did not finish within 2,000 s in either solver, so the counts at size limits 23 and 24 rest on Z3 alone. The *P. putida* sizes 19 to 24 were split into 4 or 8 cubes on the activity of 2 or 3 reactions, each cube blocking the supports already found; a size counted as exhausted only when every cube ended in UNSAT, and the split reproduced all 76 supports of size 13. A reaction set loop on the same encoding asked one fresh Z3 feasibility problem per round whether any unseen reaction is active within the size limit; its times are the like-for-like comparison with full enumeration. As a numerical comparator, Gurobi 12.0.3 solved the same linear-activity model with presolve off, NumericFocus 3, feasibility, integrality and optimality tolerances of $10^{-9}$ and a solution pool in mode 2 with room for 200,000 solutions, and ran a direct reaction-search loop and per-reaction minimisation of network size on it. Every Gurobi point was re-solved as a linear program with its rounded activity pattern fixed and audited exactly before it was counted. The genome-scale closure attempt used the same gate on the 1,201-reaction and unrestricted *E. coli* ATP families at size limit 10 (7,200 s per solver, 9,000 s per process); diagnostic cvc5 runs on the same saved feasibility problems either produced no proof or produced the full proof with cvc5’s internal proof checking disabled, and only the latter, checked by Ethos, could qualify.

#### 3.8 Numerical reliability reanalysis and growth checks

Our earlier floating-point pipeline denotes the numerical analyses of this project that preceded the exact evidence rule and whose exclusions rested on floating-point solver statuses; its protocols and results are preserved in Sections 9 and 10. A solver-free script read every recorded floating-point negative decision (an infeasible feasibility problem, an excluded reaction, a closed reaction set, a reported optimum or minimum lower bound) and the strongest independent route that later checked it: exact rational infeasibility proof or exactly audited point, analytical truth, fully audited floating-point point, second solver, re-solve without presolve, or partial audit. Repeated methods, seeds and phases asking the same question count once. Growth predictions used the unrestricted iJN1462 FBA problem of the application with the recorded glucose medium, ATPM fixed at 0.92 and the reconstruction’s Core2 biomass reaction allowed (Section 5); genotypes switch off the reactions whose gene–protein–reaction rules become false. Optima are floating-point (Gurobi 12.0.3, presolve off, tolerances $10^{-9}$), with and without loopless constraints, and every floating-point infeasibility status was treated as unverified. The same applies to the search of the unrestricted GLCDpp-unavailable *E. coli* model (all 2,373 counted reactions), run with Gurobi (presolve off, NumericFocus 3, IntegralityFocus 1, tolerances $10^{-9}$) and SCIP (presolve off): every point they returned was rebuilt and audited exactly; exact claims are lower bounds from rational steady states at 90% of each optimum, audited with zero tolerance against every constraint and bound of the unrestricted problem.

#### 3.9 Comparisons

The earlier numerical benchmark compared direct searches for additional reactions, single-reaction testing (membership probing), maximum coverage, a fixed hybrid and a state-flip adaptation of the reaction-enumeration method in DEXOM (diversity-based enumeration of optimal context-specific metabolic networks) and integer-cut enumeration on 14 analytical and *E. coli* core-model [5] targets, each with three computational seeds (42 target–seed instances and 252 method runs). Each policy had 12 s including construction and auditing, at most 96 feasibility problems and 4 s per call, using Gurobi 12.0.3 with one thread and tolerances of $10^{-9}$. Numerical minimum bounds in that benchmark supply only provisional lower bounds; its statuses keep their floating-point scope and are distinguished from the exact verification procedure (Sections 9 and 10).

The matched exact comparison used unseeded CENSUS direct reaction search and a brave-reasoning adaptation with clingo 5.8.0, an answer-set programming solver, and its exact-linear-arithmetic extension clingo-lpx 1.3.0.post1 [21,22] on identical FBA and TFA families of the *E. coli* core model at size limits 34 and 37, threshold $10^{-6}$ and computational seeds 0 and 1, with the order of methods alternated across seeds. Each method had 30 s of discovery including construction, grounding, auditing and process overhead; expansion had at most 12 feasibility problems with 10 s deadlines. Both then received one residual qualification with 20 s per exact solver and 120 s for the external check, under hard process deadlines that included proof export. Neither received a precomputed verified solution. This is an adaptation to a common physical target, not a timing of the original Meneco or Fluto packages, and failed targets remain in the denominators. The focused follow-up used Boolean prefix counters, 45 s per solver and 240 s per check, and was not substituted into the comparison. The rerun removed the subnetwork-search cap, repeated both methods with 30, 60 and 120 s of discovery (60 s for the FBA targets only), and qualified each final completeness problem with 20 or 60 s per solver and with both cardinality encodings.

#### 3.10 Using CENSUS and accounting

A user supplies a metabolic model in SBML or JSON, a task (bounds on exchange, demand and maintenance reactions), an allowed reaction set, an activity threshold and a maximum subnetwork size, optionally with a loopless or TFA layer. CENSUS freezes the resulting family with digests, runs the loop of Box 2 of the main article with Z3, cvc5 and Ethos, and returns the confirmed and not-yet-excluded reaction sets, every accepted point, every exported feasibility problem and proof, and a verifier that rechecks them without a solver. The exact loop needs no commercial solver; Gurobi was used only for the earlier floating-point comparators and for the growth checks. The toy control of Fig 1 of the main article and the *P. putida* reaction set at size limit 10, which closes after one subnetwork search and one infeasibility proof, serve as worked examples. Every solver call, proof check and failed attempt was recorded with its cost under enforced process deadlines (Sections 5, 8 and 10).

#### 3.11 Software

Analyses used Python 3.11.15, Gurobi 12.0.3 (gurobipy) for floating-point discovery in the earlier phases, PySCIPOpt 6.2.1 for the earlier independent numerical checks, Z3 4.15.8 and cvc5 1.4.1 for exact constraint solving, Ethos for independent proof checking (commit 08e4aa40c4f8a6e00833f10e8d8985777e424027) and clingo 5.8.0 with clingo-lpx 1.3.0.post1. The exact MILP replay used SCIP 10.0.2 built with exact solving, the SoPlex 8.0.2 linear-programming solver, the MPFR 4.2.1 multiprecision arithmetic library, and the VIPR certificate checker (commit 30f2951). Reanalysis scripts read recorded evidence without starting new optimisation runs. Rechecking infeasibility proofs additionally requires the pinned Ethos checker. Dependency versions and instructions for extracting the archives and rechecking the results are provided in docs/census/TOOLCHAIN.md and docs/census/REPRODUCE.md of release v0.3.0.

#### 3.12 The exactly verified numerical counterexample

The asymmetric evidence rule was adopted after one of our own negative results proved wrong. In an earlier floating-point analysis (Gurobi 12.0.3 with one thread, feasibility and integrality tolerances of $10^{-9}$, presolve off, NumericFocus 3 and IntegralityFocus 1) of a nongrowing *E. coli* task that converts acetate into lysine, an expansion run declared every reaction outside its starting network absent at size limits 39 and 40. Replacing cytochrome $bo_3$ oxidase (CYTBO3_4pp) in that network by cytochrome bd oxidase (CYTBDpp), a reaction the run had excluded, gave a feasible 39-reaction network. Fixing its zero fluxes and integer activities leaves a rational linear system whose solutions form a one-dimensional interval. The midpoint of that interval satisfies all 9,000 linear rows of the constructed native model and the bounds and integrality requirements of all 9,832 variables with zero tolerance, in both the original and the exported model (Fig M). Its constraint satisfaction can be checked without rerunning an optimisation. Six standalone linear-programming profiles also returned feasible points, whereas the mixed-integer run had reported infeasibility at the root relaxation; the failure therefore lies in the mixed-integer solution path, although no internal cause was identified (Section 10).

##### 3.13 Full minimum-size and reaction-set matrix

**Table F. Minimum network sizes and reaction set bounds in the restricted allowed reaction sets, the 1,201-reaction allowed set and the unrestricted *E. coli* model.**

| Model and variant | Task | Layer | $\varepsilon$ | $k^{\star}$ | Reaction-set bounds at size limit $C$ | EDD/EDA |
| --- | --- | --- | --- | --- | --- | --- |
| *E. coli*, GLCDpp available | ATP | FBA | all three | 10 | 10: 11; 11: 12; 15: 52; 16: 57[d] | − at 10, 11, 15; + at 16 |
| | ATP | loopless | both | 10 | 10: 11; 15: 14–148 | − at 10; ? at 15 |
| | ATP | TFA, $\delta = 0$ | both | 10–15 | 10: 0–11; 15: 16–148 | − at 10; ? at 15 |
| *E. coli*, GLCDpp unavailable | ATP | TFA, $\delta > 0$ | $10^{-7}$ | 18 | 18: 19 | |
| *E. coli*, 1,201-reaction allowed set | ATP | FBA | $10^{-7}$ | 10 | 10: 11 | − at 10 |
| *E. coli*, unrestricted | ATP | FBA | $10^{-7}$ | $\leq 10^{e}$ | 10: 11–2,193[e] | ? at 10 |
| *E. coli*, GLCDpp unavailable | ATP | FBA | $10^{-7}$ | 15 | 10, 11: empty; 15: 16; 16: 24 | − at 15; + at 16 |
| | ATP | FBA | $10^{-6}$ | 15 | 15: 16; 16: 24[a] | − at 15; + at 16 |
| | ATP | loopless; TFA, $\delta = 0$ | both | 15 | 15: 16; 16: 21–24[a] | − at 15; + at 16 |
| | ATP | TFA, $\delta > 0$ | both | 18 | 18: 19; 19: 27 | − at 18; + at 19 |

| Model and variant | Task | Layer | $\varepsilon$ | $k^{\star}$ | Reaction-set bounds at size limit $C$ | EDD/EDA |
|---|---|---|---|---|---|---|
| *P. putida* | Maintenance | FBA | all three | 10 | 10: 11; 11: 17; 12: 29; 13: 35; 14: 36; 15: 39; 16–21: 42; 22: 54; 23: 70; 24: 79[b] | EDD − at 10–21; optional at 22–24 |
| | Maintenance | loopless | both | 10 | 10: 11; 11: 17; 16: 42; 22: 52–54; 23: 70; 24: 79[a] | EDD − at 10, 11, 16; optional at 22–24 |
| | Pyruvate export | FBA, loopless | both | 22 | 16: empty; 22: 23–114; 23: 57–114 (56–114 at $10^{-6}$); 24: 75–114 (69–114 FBA, 68–114 loopless at $10^{-6}$) | EDD required at 22–29[c]; dispensable from 30 |

Single numbers are qualified values; $a$–$b$ gives lower and upper bounds on $k^{\star}$, or confirmed and not-yet-excluded sizes of the reaction set. [a]Outer bound transferred from the closed FBA reaction set through the checked family inclusion; at size limit 16, fructose-bisphosphate aldolase (FBA), phosphofructokinase (PFK) and pyruvate kinase (PYK) remain unresolved under loopless and TFA constraints. [b]Closed at $10^{-7}$ and $10^{-3}$; the $10^{-6}$ reaction set lies between them and is therefore identical. [c]EDD-free export tested at $10^{-7}$; an infeasibility proof at $10^{-7}$ also holds at $10^{-6}$. [d]Closed at $10^{-7}$ by exact enumeration of all 212 and 406 networks, each of which is also feasible at $10^{-3}$, and at $10^{-3}$ by direct independently checked infeasibility proofs; the $10^{-6}$ reaction sets lie between them (Table C). [e]Numerically closed at 11 (Gurobi and SCIP, presolve off) with a numerical minimum of 10 (Gurobi, presolve off; SCIP also found 10); no exact infeasibility proof finished within 9,000 s. Both broader *E. coli* rows have GLCDpp available. “All three” denotes thresholds $10^{-7}$, $10^{-6}$ and $10^{-3}$. Each entry gives a size limit $C$ and the reaction set bounds at $C$. “Empty” means that a qualified minimum lower bound exceeds the size limit. “Both” denotes thresholds $10^{-7}$ and $10^{-6}$ with identical values. TFA, $\delta > 0$ (TFA with a positive driving-force margin) requires $\left|\Delta_r G'\right| \geq \delta$ for every active reaction with a Gibbs-energy estimate, with $\delta = 10^{-3}$ or 1 kJ $mol^{-1}$ (identical results). EDD/EDA: − excluded, ? unresolved, + confirmed; for *P. putida* only EDD was tested. The GLCDpp-unavailable values at $10^{-7}$ are reproduced at $10^{-3}$. Unions are specific to the allowed reaction set: in the unrestricted GLCDpp-unavailable model the exact confirmed reaction sets already contain at least 18 reactions at size limit 15 and 27 at size limit 16. Size limits specify numbers of active reactions; unless stated otherwise the *E. coli* allowed reaction set has 163 reactions, and the *P. putida* pool has 125. The GLCDpp-unavailable minimum of 15 at $10^{-7}$ bounds the higher-threshold and constrained families from below. All values are regenerated from the recorded evidence by the recorded reanalysis script.

### 4 Curation pilot

#### 4.1 Protocol, freeze and amendments

The pilot asked, for genome-scale models that wrongly predict growth of a deletion mutant, which compact routes bypass the deleted gene, whether a biochemically supported correction removes all of them, and whether the correction improves predictions it was not chosen for. The protocol was approved on 3 November 2026 before any CENSUS calculation of the pilot. The machine-readable frozen protocol (SHA-256 `ac46b87e3fb0692d79e6933d5c491a9212f15e1e2c89be8c1d2ab95291374891`) records model digests, media, tasks, counted sets, corrections with their literature basis (59 quotations rechecked against local copies of the sources), size limits, computational limits and held-out sets. The held-out evaluation plan (SHA-256 `2ed29fdc286c4d154c676841e1b524d9f6a12aca9c5caff75b5f8d583beece16`) was frozen before any blind computation; the evaluation code refuses blind strata unless given the frozen-protocol digest.

Declared computational limits were 1,800 s per solver call plus 900 s for proof export, 3,600 s per proof check, at most 64 discovery searches per reaction set, and 48 h of wall time on at most 32 cores. Eight pipelines (six primary cases and two secondary plasmid-free analyses) finished after 20.0 h. Across them, 4,619 pairs of verified solutions and checked proofs and 38 Z3-only decisions were cross-checked without contradiction or disagreement between solvers.

Amendment A1 (3 November 2026, before the first case calculation) recorded implementation decisions: no thermodynamic check of carbamate kinase in the control, because the pilot has no TFA layer; elimination of counted reactions only, because an activity threshold does not constrain uncounted reactions; demand pseudo-reactions uncounted; iJN1462 analysed as distributed, including 17 genes of the TOL plasmid pWW0 that *P. putida* KT2440 lacks, with a plasmid-free sensitivity analysis of *carAB* and *proB* outside the pre-specified decision; and corrections to the literature basis (Section 4.2). A1 also added a numerical comparator stage and declared alternative corrections run for comparison.

Amendment A2 (3 November 2026, after the first minimum-size stage and before relaunch) followed a computational result. In all six primary cases the smallest verified solution had the size predicted during design, and Z3 decided the refutation one reaction below it in 22–171 s, but cvc5 reached its 2,700 s process limit every time, so no minimum was proved. Because the declared size limits were defined relative to a proved $k^{\star}$, later stages could not start. A2 made the limits absolute ($U$, $U+1$, $U+2$, with $U$ the size of the smallest verified solution), added the size-independent certification of corrections, obtained wild-type growth witnesses within the sign pattern of the numerical optimum (followed by an exact audit against the unrestricted problem) and allowed one retry of each minimum-size proof with a six-hour solver limit and a three-hour checking limit. A2 changed no question, case, correction, held-out set or evaluation criterion.

#### 4.2 Cases, tasks and correction basis

Table G lists the cases. Every task adds an uncounted reaction removing the precursor at no less than 0.1 mmol $gDW^{-1}h^{-1}$ (the binary rational nearest to 0.1). The *E. coli* medium is the glucose medium of the main analyses with GLCDpp unavailable and ATP maintenance bounded only below by zero; the *P. putida* medium is the glucose medium of the main analyses with ATP maintenance fixed at 0.92. Biomass reactions are fixed to zero, and flux bounds are limited to $\pm 100$. The pilot's counting rule differs from that of the other analyses, which count transport reactions: every reaction whose metabolites lie in one compartment is counted except exchange, demand, sink and biomass reactions, whereas transport and other reactions spanning compartments, including respiration and ATP synthase, remain constrained but uncounted; Amendment A1 confirmed that demand pseudo-reactions are uncounted. Under this rule, *E. coli* has 1,542 counted reactions, 1,407–1,408 after exact elimination and 1,079–1,080 after one certified elimination of 328 numerically blocked reactions; *P. putida* has 1,722, 1,568 and 1,100 (1,536 and 1,099 in the plasmid-free model). Numerically blocked uncounted reactions were kept.

The literature basis recorded these qualifications before any run. Bell’s *gpsA* strain differs in background from BW25113, and the earlier account of Hsu and Fox is partly in tension with it [23,24]. Glucose control of glycerol use rests on fructose 1,6-bisphosphate inhibition of glycerol kinase rather than on $EIIA^{Glc}$ [25]. The local *prs* source lists NAD rather than nicotinamide mononucleotide among the required supplements [26]. Carbamate kinase (b0521) and oxamate transcarbamoylase (*allFGH*) both belong to anaerobic allantoin degradation [27–29], and the direction restriction of carbamate kinase is regulatory rather than absolute: overexpressed carbamate kinase can replace carbamoyl-phosphate synthetase [30]. GrowMatch classed *ΔfolD* as growing [31], in conflict with later reports [32,33]; the *folD* non-growth label is therefore contested.

**Table G. Cases of the curation pilot. The deletion removes every reaction whose gene–protein–reaction rule becomes false.**

| Case (removed reaction) | Precursor task | Phenotype evidence | Pre-specified correction | Earlier diagnosis |
| --- | --- | --- | --- | --- |
| iML1515 *gpsA*, b3608 (G3PD2) | Glycerol 3-phosphate | No growth on glucose minimal medium; glycerol does not rescue on glucose [23,24] | GLYK off on glucose [23,25]; GAPP removal run for comparison | None found |
| iML1515 *folD*, b0529 (MTHFC, MTHFD) | Formyl transfer, 10-formyl-THF to THF | Essential; replaced only by heterologous *fhs* [32,33] | FTHFLi removed (no *fhs* in *E. coli*); GARFT forward only | Partly known: PurN reversal [34] |

| Case (removed reaction) | Precursor task | Phenotype evidence | Pre-specified correction | Earlier diagnosis |
| --- | --- | --- | --- | --- |
| iML1515 *prs*, b1207 (PRPPS) | PRPP | $\Delta$*prs* requires several supplements [26] | R1PK removed; the route appears only in suppressors [35] | Known in older models [31,34] |
| iJN1462 *carAB*, PP_4723, PP_4724 (CBPS) | Carbamoyl phosphate | RB-TnSeq fitness $-3.4$ to $-4.2$ on three carbon sources [16] | CBMKr (PP_0999) in the ATP-forming direction only | Same error known in *E. coli* models [31,36] |
| iJN1462 *proB*, PP_0691 (GLU5K) | L-Proline | RB-TnSeq fitness $-4.4$ to $-6.1$; proline auxotrophs [37] | ORNCD off on glucose (inducible, catabolic [38]) | None found for iJN1462; NACODA bypass flagged in *E. coli* [36] |
| iML1515 *carA*/*carB* (control), b0032, b0033 (CBPS) | Carbamoyl phosphate | No growth on glucose minimal medium [39,40]; arginine plus uracil needed [30] | CBMKr ATP-forming only and OXAMTC removed; CBMKr direction alone run as the published fix [36] | Known; GrowMatch suppressed both reactions [31] |

#### 4.3 Minimum-size proofs and incomplete reaction sets

Table H gives the minimum-size results. In the first run, every proof one reaction below the smallest verified solution reached its 2,700 s limit after Z3 had decided it. In the six-hour retries, five proofs completed; the *proB* proofs failed when cvc5 exceeded its 40 GB memory limit, and the plasmid-free *carAB* proof reached the six-hour limit. The reaction sets at the three size limits remained incomplete in every case: discovery added verified participants until the search cap or time limit, but the final proof that no further reaction can participate did not finish. Their brackets are given in Table H; the outer bound is the whole possible set.

**Table H. Minimum subnetwork sizes in the curation pilot. Times are for the six-hour retry of the proof one reaction below the smallest verified solution. “Total” is the wall time of the retry, including proof export and checking. Confirmed sets are the verified participants at $U$, $U+1$ and $U+2$; the not-yet-excluded set is the whole possible set in every case: 1,080 counted reactions for *gpsA*, *prs* and *carA*/*carB*, 1,079 for *folD*, 1,100 for *P. putida* and 1,099 for the plasmid-free model.**

| Case | Minimum | Smallest verified solution | Z3 (s) | cvc5 (s) | Proof (MB) | Ethos (s) | Total (h) | Confirmed sets |
| --- | --- | --- | --- | --- | --- | --- | --- | --- |
| *gpsA* | 9 | ALCD19, EDA, EDD, G6PDH2r, GAPP, GLYK, HEX1, NADTRHD, PGL | 72 | 1,349 | 98.0 | 1,267 | 2.26 | 9, 34, 156 |
| *folD* | 9 | ACALD, ENO, F6PA, FTHFLi, GAPD, PFL, PGI, PGK, PGM | 115 | 1,470 | 147.7 | 2,218 | 3.21 | 18, 53, 171 |
| *prs* | 10 | G6PDH2r, GND, GNP, HEX1, NADTRHD, PGL, PPM, R15BPK, R1PK, RPI | 21 | 1,674 | 78.0 | 667 | 3.31 | 10, 24, 146 |

| Case | Minimum | Smallest verified solution | Z3 (s) | cvc5 (s) | Proof (MB) | Ethos (s) | Total (h) | Confirmed sets |
| --- | --- | --- | --- | --- | --- | --- | --- | --- |
| *carA*/*carB* | 6 | CBMKr, G6PDH2r, GNP, HEX1, NADTRHD, PGL | 44 | 584 | 70.6 | 998 | 1.22 | 6, 26, 149 |
| *P. putida carAB* | 12 | ACALD, ATPM, CBMKr, EDA, EDD, ENO, GAPD, GNK, PDH, PGK, PGM, PYK | 73 | 3,014 | 189.8 | 1,274 | 5.80 | 12, 40, 143 |
| *P. putida proB* | $\leq 22$ | ACGK, ACGS, ACONTa, ACONTb, AGPR, ATPM, CS, EDA, EDD, ENO, G5SADs, GAPDi_nadp, GLUDy, GNK, ICDHyr, NACODA, OAADC, P5CR, PDH, PGK, PGM, PPC | 166 | failed[a] | – | – | 3.42 | 28, 57, 146 |
| Plasmid-free *carAB* | $\leq 13$ | ATPM, CBMKr, EDA, EDD, FBA, FBP, GDPMANNDH, GNK, MAN1PT2, MAN6PI, PDH, PMANM, TPI | 85 | limit[b] | – | – | 6.25 | 23, 58, 143 |
| Plasmid-free *proB* | $\leq 22$ | As *proB*, with GAPD and PYK instead of GAPDi_nadp and OAADC | 146 | failed[a] | – | – | 3.45 | 28, 56, 143 |

[a]cvc5 exceeded its 40 GB memory limit. [b]Six-hour solver limit reached. Z3 decided every listed problem as infeasible; those decisions are reported but were not used as proofs. The minimum *P. putida carAB* route uses ACALD, whose gene rule in iJN1462 includes pWW0 plasmid genes; without them the smallest verified solution has 13 reactions.

#### 4.4 Corrections, counterfactual fixes and residual routes

Table I lists every corrected and counterfactual family. Certification combines an exact rational Farkas certificate on the native linear constraints (Gurobi multipliers checked with fraction arithmetic) with a Z3, cvc5 and Ethos proof of the task without a size limit or activity threshold. Infeasibility without a threshold implies infeasibility at every threshold, and infeasibility without a size limit implies it at every size. The three residual routes are verified flux distributions audited with zero tolerance:

*folD*, FBA-traced fix (10 reactions)

ACALD, F6PA, FTHFLi, GLYOX3, HEX7, LDH_D, MGSA, PFL, TPI, XYLI2.

*proB*, ORNCD off (22 reactions)

ACGK, ACGS, ACONTa, ACONTb, AGPR, ATPM, CS, EDA, EDD, ENO, G5SADs, GAPDi_nadp, GLUDy, GNK, ICDHyr, NACODA, OAADC, P5CR, PDH, PGK, PGM, PPC (the plasmid-free model has an analogous 22-reaction route). The route runs from N-acetylglutamate synthase (ACGS), N-acetylglutamate kinase (ACGK) and N-acetyl-$\gamma$-glutamyl-phosphate reductase (AGPR) to NACODA, which iJN1462 annotates as *N*-acetylornithine deacetylase (PP_5186) but writes as `acg5sa_c + h2o_c -> ac_c + glu5sa_c`, and then through G5SADs and P5CR to proline, bypassing ProB and ProA. The acetylornithine deacetylase step itself is the separate reaction ACODA. Annotation and stoichiometry of NACODA disagree; we report this as a curation lead, not as a biological bypass.

*carA*/*carB*, CBMKr ATP-forming only (42 reactions)

ADSL2r, AICART, AIRC2, AIRC3, ALLTAMH2, ALLTN, ASPTA, CAT, F6PA, FUM, GAPD, GARFT, GHMT2r, GLNS, GLUDy, GLUPRT, HCO3E, HEX1, HXAND, IMPC, MDH, MTHFC, MTHFD, NTD11, OXAMTC, PGCD, PGI, PGK, PPA, PRAGSr, PRAIS, PRASCSi, PRFGS, PSERT, PSP_L, PUNP5, R15BPK, R1PK, UGCIAMH, URDGLYCD, URIC, XAND. The FBA-traced fix (CBMKr blocked) leaves a 42-reaction route that differs in three reactions.

For the residual families, the size-limited questions at the declared limits below the residual size remained unresolved: Z3 decided them, but cvc5 reached its limit. Corrected wild-type growth has exact lower bounds of 0.876962 $h^{-1}$ for *gpsA*, *folD* and *prs* (the uncorrected value), 0.872847 for the *carA*/*carB* correction, 0.974134 for *P. putida carAB* (uncorrected 0.980182) and 0.980182 for *proB*.

**Table I. Corrected and counterfactual mutant families. “Every route removed” means that a Farkas certificate and an independently checked proof without a size limit both exist; proof size and checking time refer to that proof.**

| Case | Family | Edits | Outcome |
| --- | --- | --- | --- |
| *gpsA* | Pre-specified | GLYK off on glucose | Every route removed (0.59 MB, 0.93 s) |
| | Compared alternative | GAPP removed | Every route removed (0.60 MB, 0.97 s) |
| | FBA-traced | ALCD19, GAPP, GLYK, NADTRHD blocked | Every route removed (0.59 MB, 0.91 s) |
| *folD* | Pre-specified | FTHFLi removed; GARFT forward only | Every route removed (0.36 MB, 0.58 s) |
| | FBA-traced | ACONTa, ACONTb, CS, EDA, EDD, ENO, FUM, G6PDH2r, ICL, MALS, MDH, ME2, PGL, PGM, SUCDi blocked | 10-reaction residual route |
| *prs* | Pre-specified | R1PK removed | Every route removed (0.36 MB, 0.59 s) |
| | FBA-traced | HEX7, PPM, R15BPK, R1PK, XYLI2 blocked | Every route removed (0.36 MB, 0.58 s) |
| *P. putida carAB* | Pre-specified | CBMKr ATP-forming only | Every route removed (0.43 MB, 0.67 s) |
| | FBA-traced | CBMKr blocked | Every route removed (0.43 MB, 0.66 s) |

| Case | Family | Edits | Outcome |
|---|---|---|---|
| *P. putida proB* | Pre-specified | ORNCD off on glucose | 22-reaction residual route |
| | FBA-traced | ACGK, ACGS, AGPR, NACODA blocked | Every route removed (0.43 MB, 0.67 s) |
| *carA*/*carB* | Pre-specified | CBMKr ATP-forming only; OXAMTC removed | Every route removed (0.35 MB, 0.56 s) |
| | Published single fix | CBMKr ATP-forming only | 42-reaction residual route |
| | FBA-traced | CBMKr blocked | 42-reaction residual route |
| Plasmid-free *carAB* | Pre-specified; FBA-traced | As for *carAB* | Every route removed (0.43 MB each) |
| Plasmid-free *proB* | Pre-specified; FBA-traced | As for *proB* | 22-reaction residual route; every route removed |

#### 4.5 Held-out evaluation

Blind labels were not consulted before the evaluation plan was frozen. For *E. coli*, the blind set is the deletion-mutant growth screen on 30 carbon sources [40]; oxaloacetate cannot be expressed in the model, leaving 29 conditions and 37,526 scored gene–condition pairs. Low growth follows the original study’s rule (mean minus three standard deviations of the normalised endpoint). A label is robust when at least one corroborating source, RB-TnSeq data for the Keio strains [41] or the iML1515 growth dataset [17], gives an unambiguous call and all such calls agree with it. For *P. putida*, the blind set comprises 96 RB-TnSeq conditions of the October 2026 Fitness Browser release [42] other than glucose, acetate and *p*-coumarate, with 107,974 labelled pairs. Mean gene fitness below $-2$ is labelled non-growing, above $-1$ growing, and intermediate values are excluded; robust labels have at least two replicate experiments that agree individually. A model mutant is non-growing when its growth is below 0.1 of the wild type of the same model on the same condition.

Each correction was compared with 1,000 random edits matched edit by edit in type (reaction removal or direction restriction) and condition scope, drawn from counted reactions that can carry flux in the uncorrected wild type on glucose and admitted only when the edited wild type kept at least 0.1 of its growth. The empirical one-sided $p$ is $(1+n)/1{,}001$, where $n$ random edits improve the Matthews correlation coefficient (MCC) at least as much; Holm adjustment covers the five panel cases. The positive control is reported outside this family because its Tong pairs are not blind and its diagnosis is published.

**Table J. Blind held-out evaluation. “Fixed”: false growth predictions turned into correct non-growth predictions. “New errors”: correct growth predictions turned into non-growth on robust and on all labels.**

| Case | Edit set | Pairs | Fixed | New errors | $\Delta$MCC | Holm $p$ |
|---|---|---|---|---|---|---|
| *gpsA* | GLYK off on glucose | 37,526 | 0 | 0/0 | 0 | 1.0 |

| Case | Edit set | Pairs | Fixed | New errors | $\Delta$MCC | Holm $p$ |
|---|---|---|---|---|---|---|
| *folD* | FTHFLi removed; GARFT forward only | 37,526 | 0 | 0/0 | 0 | 1.0 |
| *prs* | R1PK removed | 37,526 | 0 | 0/0 | 0 | 1.0 |
| *P. putida carAB* | CBMKr ATP-forming only | 107,974 | 146 | 0/0 | 0.0212 | 0.005 |
| *P. putida proB* | ORNCD off on glucose | 107,974 | 0 | 0/0 | 0 | 1.0 |
| *carA*/*carB* (control) | CBMKr ATP-forming only; OXAMTC removed | 37,526 | 0 | 0/0 | 0 | – |
| *proB*, not pre-specified | ORNCD and NACODA off | 107,974 | 70 | 70/79 | 0.0056 | – |

For *P. putida carAB*, the MCC increased from 0.578 to 0.599. The 146 corrected predictions comprise 74 for PP_4723 and 72 for PP_4724, of which 132 are on robust labels; by stratum, 69 occur on carbon sources, 75 on nitrogen sources and 2 in supplement conditions. No random edit reached the observed MCC change (unadjusted $p=0.001$). With non-growth thresholds of 0.01 and 0.3, the correction fixed 146 and 184 predictions, respectively, without new errors on robust labels, and the plasmid-free model gave 146 and none. Because only two genes change, the gene-level sign test has a minimum attainable $p$ of 0.25. The 42 remaining false growth predictions for these genes occur in the 21 conditions that supply arginine: arginine as carbon or nitrogen source, or amino-acid mixtures containing it. The *E. coli* cases *gpsA*, *folD* and *prs* have no viable Keio mutants [43], so the blind set cannot contain a false growth prediction for them; their corrections changed no other gene’s prediction. Adding NACODA removal to the *proB* correction, which the design notes proposed without a literature basis, fixed 70 pairs but created 79 new false non-growth predictions and was not pre-specified.

#### 4.6 Literature tests examined during design

Table K lists the case-specific tests. All were examined numerically during design or known from the literature at that time, so they are not blind. Two further tests, a fructose 1,6-bisphosphate-insensitive glycerol kinase allele [44] and NAD supplementation of $\Delta$*prs*, could not be expressed in the model. The corrected *folD* model still predicts growth of the *fhs*-complemented mutant without both purines and glycine, indicating a further capability not addressed by the correction.

**Table K. Case-specific literature tests (previewed). Entries give the number of tests whose predicted growth agrees with the reported outcome.**

| Case | Tests | Uncorrected | Pre-specified | Alternative |
| --- | --- | --- | --- | --- |
| *gpsA* | Glucose; glucose + glycerol; glucose + glycerol 3-phosphate; glycerol alone [23,24] | 2/4 | 4/4 | 3/4 (GAPP removed) |
| *folD* | $\Delta$*folD* on glucose; *fhs*-complemented mutant with or without adenine, glycine and formate [32] | 2/6 | 3/6 | 3/6 (PFL, OBTFL also off) |
| *prs* | Glucose; five-supplement medium and each single omission; $\Delta$*adk* on glucose [26,43] | 1/8 | 8/8 | – |
| *carA*/*carB* | Glucose; arginine; uracil; arginine + uracil [30,39] | 1/4 | 4/4 | 1/4 (published fix) |

#### 4.7 Numerical comparator and secondary analyses

Each exact problem of the pilot was also solved with Gurobi 12.0.3 (presolve off, NumericFocus 3, IntegralityFocus 1, tolerances $10^{-9}$) in two formulations. Of 668 problems, 620 have verified solutions, 12 have checked infeasibility proofs and 36 remained unresolved exactly. The indicator formulation agreed with all 632 decided problems. The linear formulation with flux bounds agreed with 626 and reported infeasibility for six problems with verified solutions: five final searches of the *carA*/*carB* reaction set at size 8 and one of the plasmid-free *carAB* set at size 14. Both formulations reported infeasibility for 35 of the 36 unresolved problems and a solution for the remaining one; these statuses remain unverified.

In the plasmid-free iJN1462, the *carAB* correction and the FBA-traced fix are again certified to remove every route, and removing ORNCD again leaves a 22-reaction route through NACODA. iJN1462 contains 17 genes of the TOL plasmid pWW0, which *P. putida* KT2440 does not carry; the minimum *carAB* route in the distributed model uses one of them, through ACALD. This is a curation note for the reconstruction.

### 5 Additional case-study analyses

#### 5.1 Pseudomonas maintenance reaction sets

The budget series used the frozen FBA maintenance family at floor $10^{-7}$, in which 114 of the 125 candidates can carry flux after exact zero elimination. Each budget ran in its own process and ledger, seeded only with the archived 10-reaction minimum network, with 600 s per exact solver and 900 s per proof check. Table B lists the closed unions. Every closure used exactly one qualified residual refutation; the union is monotone in the budget. The archived inner sets at budgets 22 to 24 (52, 70 and 79) are subsets of the closed unions. At a floor of $10^{-3}$, all 15 unions, the minimum of 10 and the first-participation budgets are identical. Of the 114 candidates, 79 have an exact first-participation budget (11 at 10, 6 at 11, 12 at 12, 6 at 13, 1 at 14, 3 at 15, 3 at 16, 12 at 22, 16 at 23 and 9 at 24); the other 35 are excluded at every budget up to 24. A solver-free scan compared 310 qualified exclusions with 1,059 exact points from this series, the per-reaction baseline and the archived application and found no contradiction.

**Table B. Closed participation unions and exact network counts of the *P. putida* maintenance FBA family at floor $10^{-7}$. CPU time includes solving, proof checking and driver overhead. $N(C)$ counts every network with at most $C$ active counted reactions. Discovery queries count successful feasibility problems, excluding the final exclusion problem and its solver and proof-checker executions; “Minimal” gives the number of inclusion-minimal networks among them and “Min. union” the number of reactions they use. [a]Exhaustion decided by Z3 alone; all other counts have a qualified check of exhaustion for every size.**

| Budget $C$ | $\lvert A(C)\rvert$ | Discovery queries | Qualified refutations | CPU s | EDD | $N(C)$ | Minimal | Min. union |
|---|---|---|---|---|---|---|---|---|
| 10 | 11 | 1 | 1 | 22 | − | 2 | 2 | 11 |
| 11 | 17 | 5 | 1 | 48 | − | 8 | 5 | 16 |
| 12 | 29 | 11 | 1 | 63 | − | 34 | 8 | 19 |
| 13 | 35 | 14 | 1 | 72 | − | 110 | 12 | 19 |
| 14 | 36 | 14 | 1 | 82 | − | 308 | 15 | 21 |
| 15 | 39 | 16 | 1 | 87 | − | 788 | 16 | 21 |
| 16 | 42 | 18 | 1 | 103 | − | 1,825 | 17 | 24 |
| 17 | 42 | 17 | 1 | 138 | − | 3,981 | 19 | 26 |
| 18 | 42 | 18 | 1 | 95 | − | 8,219 | 21 | 28 |
| 19 | 42 | 17 | 1 | 103 | − | 16,229 | 22 | 28 |
| 20 | 42 | 18 | 1 | 107 | − | 30,850 | 22 | 28 |
| 21 | 42 | 18 | 1 | 122 | − | 56,422 | 22 | 28 |
| 22 | 54 | 20 | 1 | 280 | + | 99,258 | 28 | 41 |
| 23 | 70 | 23 | 1 | 375 | + | 167,548[a] | 89 | 63 |
| 24 | 79 | 22 | 1 | 255 | + | 270,828[a] | 268 | 73 |

#### 5.2 E. coli support counts and reaction sets

Exact enumeration (described in the methods of the main article) counted every network of the *P. putida* maintenance family up to budget 24 (Table B) and of both curated *E. coli* ATP families up to budget 16 (Table C). The union of the enumerated networks equals the closed CENSUS union at every budget. Enumeration costs grow with the number of networks: summed over sizes, exhausting the *P. putida* family took 1,054 s at budget 16 and 93,435 s at budget 24, whereas the union loop on the same encoding took 68.9 s (19 queries) and 221 s. With GLCDpp available, the union loop on the same encoding reached 52 and 57 at budgets 15 and 16 after 14 and 19 queries, ending in Z3 UNSAT and matching the enumerated unions; the 4 and 8 inclusion-minimal networks use 23 and 31 reactions.

The GLCDpp-available family was then rechecked at floor $10^{-3}$. Every one of the 406 networks with at most 16 reactions admits an exact witness whose active fluxes are all at least $10^{-3}$, so the two floors give the same networks. Residual refutations posed directly at $10^{-3}$ were qualified at budgets 15 and 16 (cvc5 52.4 and 58.2 s; Ethos 11.5 and 11.2 s; proofs of 10.8 and 11.0 MB) and close the unions at 52 and 57. Because the GLCDpp-unavailable unions at $10^{-3}$ are again 16 and 24 and lie inside them, exactly 36 and 33 reactions are lost at that floor, the same sets as at $10^{-7}$.

At floor $10^{-7}$, a Gurobi comparator on the identical mixed-integer model (described in the main article) failed on these families. Its solution pools contained many members whose activity indicators were zero on reactions that still carried flux of about $10^{-7}$: with flux bounds of 100, an indicator accepted as zero at an integrality tolerance of $10^{-9}$ admits exactly the activity floor. Every such member failed the numerical audit. The members that passed are all among the enumerated networks, but they include every network only at *P. putida* budgets 10 to 12 and *E. coli* budgets 10 and 11, at most 19% of the networks at the larger *P. putida* and GLCDpp-available budgets, and all but one network at each GLCDpp-unavailable budget; the expansion loop declared a union smaller than the exact one closed at 9 of the 16 family–budget pairs (Table C). Per-reaction minimum network sizes were too high for 3 of the 160 reactions whose exact value is known (*P. putida* MDH 23 instead of 16 and LDH_D 27 instead of 23; *E. coli* ACKr 19 instead of 14) and never too low.

#### 5.3 The Gurobi comparator at floor $10^{-3}$

The comparator was rerun on the same 16 family–budget pairs with identical code and settings (Gurobi 12.0.3, presolve off, NumericFocus 3, IntegralityFocus 1, feasibility, integrality and optimality tolerances of $10^{-9}$, seed 0) and only the activity floor changed to $10^{-3}$, at which every exact union and network count is unchanged. The failures disappeared (Table C). The expansion loop closed on exactly the exact union at all 16 pairs, against too-small closures at 9 pairs at $10^{-7}$; its prescribed route returned no wrong infeasibility status (76 at $10^{-7}$), and every closing status was confirmed by both recheck routes. The fixed-pattern linear-programming check rejected no mixed-integer point, so no cut from an irreducible infeasible subsystem was needed (881 at $10^{-7}$). Every solution pool returned exactly $N(C)$ distinct networks and was flagged exhaustive at all 16 pairs, whereas at $10^{-7}$ it was flagged exhaustive while missing networks at 11 pairs. None of the 40,145 pool members failed the numerical audit (2,238 of 2,462 at $10^{-7}$), and every returned network passed the exact audit. A formulation with Gurobi’s indicator constraints was also exact at all 16 pairs at $10^{-3}$. At $10^{-7}$ its pools were exact at all 12 pairs run, but its expansion loop needed 455 wrong infeasibility statuses to be overturned by recheck routes and 4 of 11 expansions reached their 1,500 s limit without closing. At $10^{-3}$ the integrality leak of $10^{-7}$ is $10^{-4}$ times the floor; at $10^{-7}$ it equals the floor. These are numerical labels that agree with exact truth on these 16 pairs, from one seed and one solver version; they are not certificates.

**Table C. Exact network counts and the Gurobi comparator at activity floors $10^{-7}$ and $10^{-3}$. $N(C)$ and $|A(C)|$ are exact, with a qualified check of exhaustion for every size, and are identical at both floors. “Minimal” gives the number of inclusion-minimal networks and the number of reactions they use. For each floor, the Gurobi columns give the union at which the expansion loop declared closure (at $10^{-7}$ with the number of mixed-integer solves), the number of pool members and the number of distinct exactly valid networks among them. Code and settings are identical at both floors.**

| | | | | | **Gurobi, $10^{-7}$** | | | **Gurobi, $10^{-3}$** | | |
| --- | --- | --- | --- | --- | --- | --- | --- | --- | --- | --- |
| Family | $C$ | $N(C)$ | $\lvert A(C)\rvert$ | Minimal | Expansion | Pool | Valid | Expansion | Pool | Valid |
| *P. putida* | 10 | 2 | 11 | 2/11 | 11 (3) | 2 | 2 | 11 | 2 | 2 |
| | 11 | 8 | 17 | 5/16 | 17 (58) | 44 | 8 | 17 | 8 | 8 |
| | 12 | 34 | 29 | 8/19 | 29 (89) | 346 | 34 | 29 | 35 | 34 |
| | 13 | 110 | 35 | 12/19 | 33 (72) | 216 | 21 | 35 | 115 | 110 |
| | 14 | 308 | 36 | 15/21 | 33 (119) | 83 | 12 | 36 | 335 | 308 |
| | 15 | 788 | 39 | 16/21 | 30 (71) | 335 | 30 | 39 | 881 | 788 |
| | 16 | 1,825 | 42 | 17/24 | 40 (109) | 534 | 30 | 42 | 2,117 | 1,825 |
| | 17 | 3,981 | 42 | 19/26 | 28 (67) | 190 | 17 | 42 | 4,777 | 3,981 |
| | 18 | 8,219 | 42 | 21/28 | 33 (100) | 279 | 15 | 42 | 10,212 | 8,219 |
| | 19 | 16,229 | 42 | 22/28 | 30 (92) | 236 | 28 | 42 | 20,897 | 16,229 |
| *E. coli*, GLCDpp available | 10 | 2 | 11 | 2/11 | 11 (3) | 2 | 2 | 11 | 2 | 2 |
| | 11 | 5 | 12 | 2/11 | 12 (60) | 59 | 5 | 12 | 6 | 5 |
| | 15 | 212 | 52 | 4/23 | 38 (81) | 62 | 6 | 52 | 260 | 212 |
| | 16 | 406 | 57 | 8/31 | 42 (78) | 45 | 2 | 57 | 488 | 406 |
| *E. coli*, GLCDpp unavailable | 15 | 2 | 16 | 2/16 | 16 (3) | 1 | 1 | 16 | 2 | 2 |
| | 16 | 7 | 24 | 6/24 | 24 (10) | 28 | 6 | 24 | 8 | 7 |

#### 5.4 Independent check of the frozen families against the model files

A cross-check that never imports our model loader read iJN1462.xml and iML1515_split.xml with python-libsbml 5.20.5 and iML1515.json with the Python standard library, re-parsed them with cobrapy 0.29.1 and solved linear programs with SciPy’s HiGHS interface. Entry by entry, the stoichiometry of the frozen families matches the model files exactly: 10,575 of 10,575 nonzero coefficients over 2,712 reactions and 1,877 rows for *E. coli* (both files) and 11,642 of 11,642 over 2,929 reactions and 2,145 rows for *P. putida*, with no coefficient mismatch and no entry present on one side only. With the frozen bounds imposed on both sides, every task is feasible and every linear-programming optimum agrees within $5.6 \times 10^{-17}$: ATP maintenance of 8.39 needs at least 0.357 glucose in *E. coli* (23.5 ATP per glucose) and maintenance of 0.92 needs at least 0.0423 glucose in *P. putida* (21.75 ATP per glucose). The task and medium bounds came from our own pipeline, so a wrong task specification would be reproduced rather than detected. The SBML file iML1515_split.xml, read here as a second *E. coli* source, is not used to build any family of this study; the study’s iML1515 input is iML1515.json, identical to the current BiGG Models file apart from a trailing newline.

#### 5.5 Unrestricted E. coli analysis

At budget 10 and floor $10^{-7}$ with GLCDpp available, the 1,201-candidate ATP pool (894 candidates after exact zero elimination, all 1,877 balance rows) closed exactly at 11 reactions: the residual query over 883 unseen candidates was refuted by Z3 (18.0 s) and cvc5 (7,667 s), and Ethos accepted the 80.8 MB proof in 432 s. A qualified refutation at budget 9 (Z3 11.4 s, cvc5 5,981 s, Ethos 407 s, 72.7 MB) fixes the minimum at 10. Rerun with cvc5’s internal proof checking disabled, the same queries took 1,069 and 866 s and their proofs again passed Ethos (397 and 474 s); without proof production they took 1,041 and 850 s. In the unrestricted model (2,193 candidates after exact zero elimination), Z3 and cvc5, the latter also without proof production, reached the 9,000 s process deadline on both queries. Gurobi (presolve off, NumericFocus 3, IntegralityFocus 1, tolerances $10^{-9}$) declared the residual infeasible in 86.8 s and budget 9 infeasible in 60.9 s, and SCIP with presolve off declared the residual infeasible in 955.9 s; the numerical union is the same 11 reactions.

#### 5.6 GLCDpp-unavailable minimum and budget-16 union in *E. coli*

In the curated GLCDpp-unavailable family at floor $10^{-7}$, a qualified refutation at budget 14 (Z3 and cvc5 UNSAT; Ethos check of a 55.6 MB proof in 242.9 s) and the archived 15-reaction point fix the minimum at exactly 15, so the closed budget-15 union of 16 is the minimum union. Before this query, the phase reran the archived budget-13 refutation and reproduced its query digest, SMT texts and statuses. The budget-16 union closed at 24 with one qualified residual refutation (Ethos 712.6 s); relative to the budget-15 union it adds EDD, EDA, phosphofructokinase, fructose-bisphosphate aldolase, pyruvate kinase, glucose-6-phosphate dehydrogenase, 6-phosphogluconolactonase and NAD transhydrogenase.

#### 5.7 GLCDpp-unavailable results at floor $10^{-3}$ and in the unrestricted model

At floor $10^{-3}$, all 10 retained exact witnesses of the curated GLCDpp-unavailable family re-audit (smallest active flux 4.195). Direct qualified refutations at that floor (Z3 and cvc5 UNSAT, Ethos correct) at budget 14 and of the budget-15 and budget-16 residual queries reproduce the minimum of 15 and the closed unions of 16 and 24; EDD and EDA are absent at 15 and present at 16. The GLCDpp-available side was rechecked at $10^{-3}$ after enumeration (see below).

In the unrestricted model (iML1515 with GLCDpp fixed to zero, all 2,373 counted reactions, the same balance rows), an exact 15-reaction network uses the same fermentative route as in the pool. Gurobi returned an optimum of 15 with zero gap in three runs and declared budget 14 infeasible in 8 of 8 settings at floor $10^{-3}$ and 7 of 8 at $10^{-7}$; SCIP with presolve off declared budget 14 infeasible at $10^{-3}$ after 1,416 s and reached its limit at $10^{-7}$. These lower bounds are numerical only. A second exact 15-reaction network exports dihydroxyacetone through two transport reactions (DHAtpp and DHAtex) that lie outside the candidate pool and does without DHAPT and triose-phosphate isomerase. The exact inner sets of the unrestricted model therefore contain at least 18 reactions at budget 15 and at least 27 at budget 16, the latter including a nucleoside triphosphatase (NTP1); EDD and EDA are witnessed at 16. Gurobi with presolve off, NumericFocus 3, IntegralityFocus 1 and tolerances of $10^{-9}$ declared the budget-15 residual query at $10^{-7}$ infeasible although the dihydroxyacetone network satisfies the identical model with zero violation in floating point, is accepted as a starting solution and is feasible with its binaries fixed; the wrong status reproduced on a re-solve (3,058 nodes) and under 5 of 7 single-parameter changes, and only a different random seed and default tolerances found the point.

#### 5.8 One exact query per candidate reaction

The per-reaction baseline asked one exact membership question per admissible candidate under the same evidence gate (Table D). It returned the same unions as CENSUS. Replaying it while skipping candidates already covered by an earlier witness needed 105, 102 and 150 queries in sorted order (102.3 and 150.2 on average over 1,000 random orders at budgets 11 and 16) and the same number of refutations. At budget 16, 65 of the 72 nonparticipants were unresolved at the primary 30 s limit and qualified on one rerun at 90 s and 360 s. In *E. coli*, 48 of 185 proof checks reached the 150 s primary checker limit. All runs shared a loaded 72-core machine.

**Table D. Individual reaction tests versus CENSUS on the same targets. The columns headed Queries count feasibility-problem attempts, including reruns, rather than individual solver or proof-checker executions.**

| | | **One query per candidate** | | | **CENSUS** | | |
|---|---|---|---|---|---|---|---|
| Family | $C$ | Queries | Refutations | CPU s | Queries | Refutations | CPU s |
| *P. putida* maintenance | 10 | 114 | 103 | 2,165 | 2 | 1 | 22 |
| *P. putida* maintenance | 11 | 114 | 97 | 2,477 | 6 | 1 | 48 |

| | | **One query per candidate** | | | **CENSUS** | | |
|---|---|---|---|---|---|---|---|
| Family | $C$ | Queries | Refutations | CPU s | Queries | Refutations | CPU s |
| *P. putida* maintenance | 16 | 179 | 72 | 5,309 | 19 | 1 | 103 |
| *E. coli* GLCDpp unavailable | 15 | 201 | 130 | 30,929 | 2 | 1 | ≈480 |

CENSUS used 600 s solver limits in *P. putida*; its *E. coli* figure is the 219 s of archived ledger time plus the 260.5 s proof check of its single refutation. The per-reaction route used 30 s per solver with one rerun at 90 s. At $C=16$, the 179 individual-test attempts use 179 Z3 executions, 137 cvc5 executions and 72 Ethos checks. The 19 CENSUS problems use 19 Z3 executions, one cvc5 execution and one Ethos check.

#### 5.9 Numerical negative decisions versus independent checks

A solver-free reanalysis read 392 recorded evidence files from our earlier floating-point pipeline (11 September to 5 October 2026). Its unit is a distinct question: one decision target, defined by the problem, formulation, activity threshold, size limit and the reaction, union, minimum or infeasibility query concerned, counted once however many methods, seeds and phases asked it. Each question was assigned to the strongest independent route that later checked it, and a contradiction from any route took precedence. Of 11,275 distinct questions, 722 were tested exactly or against analytical truth: 621 were confirmed, 94 contradicted and 7 unresolved. These were 532 questions on constructed controls, all confirmed; 96 on the *E. coli* core model, of which 89 were confirmed, 1 contradicted and 6 unresolved; and 94 on whole genome-scale networks (iML1515 or iJN1462), of which 93 were contradicted, 1 was unresolved and none was confirmed. Weaker independent routes (exhaustive floating-point subset LPs, fully audited floating-point points, a second solver, re-solves without presolve and partial audits) checked 49 further questions, bringing the total to 771: 649 confirmed, 112 contradicted and 10 unresolved. With these routes included, 108 genome-scale questions were checked: 103 were contradicted, 1 was confirmed and 4 were unresolved. Of 9 numerically closed unions tested exactly, all 4 at genome scale were contradicted, 2 core-model FBA closures were confirmed and 3 thermodynamic core closures were only partly checked. Of 26 genome-scale minimum-size or infeasibility questions, 13 were checked: 8 were contradicted (4 exactly, 1 by a fully audited floating-point point and 3 by a partial audit), 4 were unresolved and 1 was corroborated only by a second floating-point solver; none was confirmed exactly.

Contradictions include exclusions made while a badly scaled parsimony row (a dense row with right-hand side of about $3.6 \times 10^8$) was active and an optimum reported with aggressive presolve that a feasible point contradicted. These counts describe where checks were made, on controls and on doubtful or decisive claims, and are not an estimate of a general error rate; a genome-scale exclusion counts as contradicted only if some later feasible point happened to use that reaction.

#### 5.10 Exact MILP replay with certificates

Seventeen qualified refutations and four positive controls were replayed in exact SCIP 10.0.2. Across 58 runs, every decided status matched the archived SMT status, and every positive control returned a point that passed the exact audit. With presolving, cutting planes and conflict analysis disabled, 14 of the 17 refutations were decided within the 600 s SCIP limit and their VIPR certificates verified, solving plus checking taking up to 797 s; the *P. putida* budget-16 residual refutation and the two *E. coli* GLCDpp-unavailable refutations (budget-13 minimum and budget-15 residual) were undecided, whereas Z3 had decided them in 3.6 to 25 s. On the 14 decided queries the certified route was faster than the archived SMT route on 7, about equal on 1 and 1.8 to 19 times slower on 6; its certificates were 0.26 to 659 times the size of the CPC proofs (median 18 times) and reached 3.6 GB. Default exact SCIP decided both *E. coli* refutations (27.5 and 110.8 s) but produced no checkable certificate: with cuts and conflict analysis enabled, all 6 certificates were rejected by the current VIPR tools.

#### 5.11 Positive driving-force margin

Under the archived non-strict TFA constraints, the retained GLCDpp-unavailable witnesses have 9 or 10 active reactions at $\Delta_r G' = 0$. Requiring $|\Delta_r G'| \geq \delta$, that is, TFA with a positive driving-force margin ($\delta = 10^{-3}$ or 1 kJ $mol^{-1}$), makes those witnesses infeasible. Because three water and proton transport reactions have $\Delta_r G'$ fixed at (numerically) zero, the FBA family with these reactions set to zero bounds the positive-margin family from outside. In that family, qualified refutations exclude every network with up to 17 reactions at floors $10^{-7}$ and $10^{-6}$, and an 18-reaction witness lifts exactly into the positive-margin family, so the minimum with a positive margin is 18 in both GLCDpp variants. The positive-margin budget-18 union of 19 reactions (closed) has no EDD or EDA and uses an ethanol fermentation; the positive-margin budget-19 union of 27 (closed) contains both. When the three reactions with $\Delta_r G'$ fixed at zero may carry flux at equilibrium, the three retained GLCDpp-unavailable TFA witnesses (two at budget 15, one at 16) lift with every other active reaction at $|\Delta_r G'| \geq 1$ kJ $mol^{-1}$.

#### 5.12 EDD-free export, floor-free refutations and the loop law

Within the 125-candidate pool, EDD-free pyruvate export is impossible at budgets 24, 26, 28 and 29 under FBA and at 29 under loopless constraints (qualified refutations), and exact EDD-free witnesses exist at 30 in both layers; the EDD-free export minimum is therefore 30. The 15 decisive refutations of the archived *P. putida* analysis were re-qualified with activity defined as $v_j \neq 0$, without a floor. Including ATPM in the loop law left the *P. putida* loopless minimum (10) and the budget-10 and budget-11 unions (11 and 17) unchanged, and all 10 retained *E. coli* loopless witnesses remained exact.

#### 5.13 Growth predictions in iJN1462

Growth was computed on the unrestricted iJN1462 FBA problem of the application with the archived glucose medium (glucose uptake at most 10, $CO_2$ and bicarbonate uptake closed, ATPM fixed at 0.92 and flux cap 100). The reconstruction’s objective biomass reaction (WT3) consumes reduced PQQ; the archived medium closes the sink that supplies the PqqA precursor peptide, so WT3 cannot carry flux, and we therefore used the Core2 biomass reaction. Restoring the sink and using WT3 gives the same conclusions to three digits. Table E lists the predictions. In *Δedd*, the growth-optimal parsimonious point uses periplasmic glucose oxidation, gluconokinase and a cyclic oxidative pentose phosphate pathway (2.74 mol of 6-phosphogluconate decarboxylated per mol glucose, phosphoglucose isomerase reversed) and passes surplus NADPH to NADH by transhydrogenase; in the wild type, EDD carries 0.87 and 6-phosphogluconate dehydrogenase 0.13 per glucose. Without 6-phosphogluconate dehydrogenase, growth continues through histidine biosynthesis and degradation with ATP synthase at the flux cap, so that rate depends on the cap. These are steady-state predictions without capacity, regulatory or kinetic constraints. Removing the three reactions whose annotation we questioned (GAPDi_nadp, GLYCTO1 and GLYCLTDy) changes *Δedd* growth by less than 0.002%; they are not needed for the false-positive growth.

**Table E. Predicted growth of iJN1462 (Core2 biomass, $h^{-1}$).**

| Carbon source | Genotype | FBA optimum | Relative to wild type | Exact lower bound |
| --- | --- | --- | --- | --- |
| Glucose | wild type | 0.98028 | 1 | 0.882252 |
| Glucose | *Δedd* | 0.95856 | 0.978 | 0.862703 |
| Glucose | *Δeda* | 0.95856 | 0.978 | 0.862703 |
| Glucose | *ΔgapA ΔgapB Δedd* | 0.95856 | 0.978 | 0.862703 |
| Glucose | *Δgnd Δedd* | 0.46123 | 0.471 | 0.415106 |
| Succinate | wild type | 0.52931 | 1 | 0.476377 |
| Succinate | *Δedd* | 0.52931 | 1.000 | 0.476377 |

Optima are floating-point (Gurobi 12.0.3) and identical with loopless constraints. Exact lower bounds are growth rates of rational steady states that passed a zero-tolerance audit against every row and bound of the unrestricted problem, with and without loopless constraints. In vivo, the first three mutant genotypes do not grow on glucose, and *Δedd* grows on succinate.

#### 5.14 Matched comparison replay

In the earlier run with 30 s of discovery and a 12-query expansion cap, brave reasoning closed two of the eight targets and expansion none: both closures were the FBA budget-37 union of 71 reactions, where brave reasoning finished at 29.65–29.67 s and expansion exhausted its cap (Fig 7d of the main article). The rerun did not reproduce this difference. Without the expansion query cap, both methods closed no target at 30 s of discovery with 20 s qualification limits, 2 of the 4 FBA targets each at 60 s (4 of 4 with 60 s qualification limits) and 2 of 8 each at 120 s. With the Boolean cardinality counter in qualification, both closed 2 of 8 targets at 30 s and 4 of 8 at 120 s. Brave reasoning needed 31 to 41 s of discovery on the FBA budget-37 targets, against 29.65–29.67 s in the earlier run; expansion needed 19 to 22 queries and 23 to 53 s. At budget 34, both methods submitted the same 40-reaction residual query in every run; its Ethos check took 206 to 232 s or reached the 240 s limit with the arithmetic cardinality encoding and about 6 s with the Boolean counter. No TFA target yielded a point to either method within 120 s; a Boolean-counter query found an exact 36-reaction TFA point at budget 37 that includes phosphofructokinase in 28 to 32 s.

#### 5.15 Study phases and cost accounting

Each phase froze its sources and inputs with digests and declared a call cap before its first call; every solver call, external check and failed attempt consumed a persistent, parent-owned ledger under enforced child-process deadlines. The exact *E. coli* ATP study recorded 172 solver API calls and external checks, including 79 setup calls and unsuccessful exports, references and proofs. The setup, matched, transfer, physical-constraint and focused follow-up phases of the validation campaign used 404 reserved operations: 362 solver API calls, 28 external proof checks and 14 attempts that stopped before reaching the solver API. The *P. putida* phases reserved 230 operations: 201 solver API calls and 29 external proof checks. Standard-library reanalysis, which starts no solver, rechecked 48, 196 and 133 exact points and 116, 313 and 201 exported SMT queries in these three studies. Original and focused continuation phases kept separate protocols and budgets, and unknowns, construction failures and interrupted checks left the affected classifications unresolved (Sections 7, 8, 9 and 10). The budget series used 1,952 CPU s in total (Table B).

### 6 Controlled FBA and TFA benchmark

This section documents the controlled FBA/TFA benchmark summarised in the main text (Methods and Results). It concerns one model (*E. coli* core), one medium, one task and one discovery engine (Z3) on a shared machine, and every cell is a single run ($n=1$). All statements concern this representation under TFA with zero driving-force margin ($\delta=0$), not physiology. Evidence levels: W, an exactly validated rational witness (confirmed); Q, infeasibility reported by Z3 and cvc5 for the same saved query (equal SHA-256) plus an Ethos-checked cvc5 proof (certified); U, unresolved, including every infeasibility result from Z3 alone; N, archived floating-point statuses, never promoted. A support is the set of active counted reactions of a feasible flux distribution. Timeouts are censored: a timed-out run supplies lower bounds only, and nothing is imputed for it.

#### 6.1 Benchmark question and model families

For one fixed model, task, counted reaction set $J$, activity threshold $\varepsilon$ and absolute size limit $C$, the benchmark asks how much computation establishes the reactions that take part in at least one TFA ($\delta=0$) support. The primary endpoint was the time to a complete TFA reaction union at a declared evidence level; support counts, the time to exhaustive enumeration, partial reaction bounds and cost components were secondary endpoints. The frozen (primary) family is the core-model family of the main-text comparison (Fig 7; Table L). Its TFA layer nests structurally in the FBA family: it adds 944 variables, 399 rows and 433 indicators, every FBA variable keeps its bounds and type, every FBA row is present verbatim, there are no FBA indicators, and $J$ and $\varepsilon$ are identical. The size limits $C \in \{36, 37, 39\}$ were fixed from the smallest exactly validated TFA support available at preparation (36 reactions, not a proven minimum) and were not recomputed when smaller supports were found.

The frozen TFA parameters contain two floating-point residues, which the protocol kept as archived. The standard and transformed Gibbs energies of water transport (H2Ot) are fixed at $-2^{-49}$ kJ $mol^{-1}$, so in exact arithmetic water export is infeasible; a floating-point solver would be expected to treat this value as zero within its tolerance (reasoning from the protocol; no such solver was used). The standard Gibbs energy of acetaldehyde transport (ACALDt) is $-9/2^{48}$ kJ $mol^{-1}$. After the primary campaign, the sensitivity family core_glucose_floor_1e-06_debris0 (debris0 in Figs O and P) was declared before any of its runs. It sets these ten values, the only nonzero constants of magnitude below $10^{-9}$ in the frozen TFA family, to exact zero together (Table L). Everything else, including the FBA family, $J$, $\varepsilon$ and the nesting shape, is identical, and the nesting was rechecked. The two families are different models: a Z3 infeasibility result in the frozen family and a validated witness for the same support in the sensitivity family are not in conflict, and no comparison treats them as a solver contradiction. The H2Ot and ACALDt edits were never run separately, so no result is attributed to either edit alone. Every validated witness of the frozen family stays exactly valid in the sensitivity family under the declared transfer, which shifts the two residue variables by the residue and, for 93 of the 186 records, resets the direction indicators of an inactive residue reaction to "no flux".

**Table L. Frozen (primary) family and declared sensitivity family. Hashes are the leading digits of the SHA-256 fingerprints of the constraint sets.**

| Item | Frozen (primary) family | Sensitivity family (debris0) |
| --- | --- | --- |
| Model, medium, task | *E. coli* core; M9 glucose, glucose uptake ≤ 10; v(BIOMASS) ≥ 0.05, no objective | identical |
| Counted reactions, activity | 75 non-exchange reactions, net flux; $\varepsilon = 4722366482869645/2^{72}$ (binary double of $10^{-6}$) | identical |
| FBA family | ad6d7e9e… | identical (the same family) |
| TFA family | TFA ($\delta = 0$), d755f232… | TFA ($\delta = 0$), 31b94407… |
| Thermodynamic data | eQuilibrator component-contribution estimates; cytosol [$10^{-6}$, 0.1] M, extracellular [$10^{-8}$, 0.1] M; each $Z_{CC} \in [-1.96, 1.96]$; no transport exempted | identical |
| DGSTD_H2Ot and DG_H2Ot, bounds | $-2^{-49}$ kJ $mol^{-1}$ | 0 |
| CC_DGSTD_H2Ot, both sides | $-2^{-49}$ | 0 |
| DGSTD_ACALDt, bounds | $-9/2^{48}$ kJ $mol^{-1}$ | 0 |
| CC_DGSTD_ACALDt, both sides | $-9/2^{48}$ | 0 |
| Nesting in the FBA family | +944 variables, +399 rows, +433 indicators; verified | same shape; verified |
| Size limits $C$ | 36, 37, 39 | 36, 37, 39 (not recomputed) |
| Engine | Z3 4.15.8 (QF_LRA, exact rationals, one thread); cvc5 1.4.1 and Ethos for level Q | identical |

The ten changed values are the lower and upper bounds of DGSTD_H2Ot, DG_H2Ot and DGSTD_ACALDt and both sides of the rows CC_DGSTD_H2Ot and CC_DGSTD_ACALDt. The FBA family contains no nonzero constant of magnitude below $10^{-9}$.

#### 6.2 Procedures and run limits

All arms used the same family, $J$, $\varepsilon$ and absolute $C$, and Z3 4.15.8 in exact rationals with one thread and the run seed for discovery. A, FBA support enumeration: after each support, an exact-pattern cut forbids exactly that set of active counted reactions (not flux vectors, directions or supersets), and the run ends with an exhaustion query. B, a standalone process that repeats the FBA enumeration of A within its own deadline and then asks, for each FBA support, whether any TFA ($\delta = 0$) point has exactly that support, with magnitudes, directions, concentrations and uncounted reactions free (existential fixed-support filter); a failed extension of one FBA flux vector never rejects a support. C, direct TFA support enumeration as in A. D, CENSUS under TFA, ending with the residual participation query. E, CENSUS under FBA with the same implementation, an additional control. Timed runs received no witnesses, unions or exclusions from other arms. Each run had 1,800 s of wall time for its whole process group, including proof export (cvc5) and proof checking (Ethos), and 8 GiB of memory; a run started only if the remaining campaign budget of 6 h covered its full 1,800 s. An exhaustive enumeration or a complete union requires level Q on the final exhaustion or residual query.

Table M gives the run matrix of both campaigns. The FBA arms A and E were not rerun for the sensitivity family, whose FBA family is the frozen one. The final targeted diagnostic ran the existential fixed-support query of B on six certified FBA supports, tested in the sensitivity family at $C=36$, with a fresh Z3 worker, seed 0, one thread, 1,800 s per support end to end, a 10,800 s batch budget and no retries; its manifest was frozen before launch. The six supports are both FBA supports of size 34 (positions 399 and 407 of the seed-0 enumeration), the two that contain AKGDH and SUCOAS (298 and 394) and the only two that contain FRD7 and SUCDi (454 and 455). All six are aerobic: each contains O2t, CYTBD and NADH16.

**Table M. Run matrix and completion status of both campaigns. Cells give the state of each run (arm, size limit $C$, seed). Completed runs show wall time and evidence level; timed-out runs (censored at 1,800 s) show the number of reactions confirmed by exactly validated witnesses in that run. Every other planned cell was not started.**

| Family, arm | $C=36$, seed 0 | $C=37$, seed 0 | $C=39$, seed 0 | $C=36$, seed 1 |
| --- | --- | --- | --- | --- |
| Frozen, A (FBA enumeration) | completed, 93.6 s, Q | completed, 282.0 s, Q | timeout; 71 observed, incomplete | completed, 89.5 s, Q |
| Frozen, B (FBA enumeration + TFA filter) | timeout; 49 | timeout; 49 | timeout; filter not started | not started |
| Frozen, C (TFA enumeration) | timeout; 46 | timeout; 36 | timeout; 50 | not started |
| Frozen, D (CENSUS, TFA) | timeout; 41 | timeout; 41 | timeout; 43 | timeout; 46 |
| Frozen, E (CENSUS, FBA) | completed, 38.6 s, W+Q | completed, 13.2 s, W+Q | completed, 14.2 s, W+Q | not started |
| Sensitivity, B | timeout; 56 | timeout; 50 | timeout; filter not started | timeout; 56 |
| Sensitivity, C | timeout; 38 | timeout; 37 | timeout; 57 | not started |
| Sensitivity, D | timeout; 36 | timeout; 52 | timeout; 0 | timeout; 0 |

Frozen campaign (26 November 2026): 45 planned runs (arms A–E × three size limits × seeds 0–2), 17 executed (6 completed, 11 timed out) and 28 not started; 20,332.8 s of the 21,600 s budget were used. Sensitivity campaign (26–27 November): 27 planned runs (arms B–D × three size limits × seeds 0–2; seed 2 was added by an amendment before any main run), 11 executed, all timed out, and 16 not started; 19,806.7 s were used. Final diagnostic (27 November): 6 of 6 supports run (Table O), batch wall time 5,523.9 s of 10,800 s. No run used an automatic retry.

#### 6.3 Complete FBA unions and TFA bounds

The FBA endpoints were met at level Q. Arm A enumerated 508 FBA supports at $C=36$ (2 of size 34, 47 of size 35 and 459 of size 36; the same set for seeds 0 and 1) and 3,208 at $C=37$; both exhaustion queries are certified, with proofs of 20.2 and 46.9 MB. At $C=39$ the count remained open: A reached 45,755 supports and the FBA stage of B 45,893, of which the sequence of A is an exact prefix, so 45,893 is the largest valid lower bound. A and E certified identical FBA unions of 65 and 71 reactions at $C=36$ and 37, and E certified 71 reactions at $C=39$. Under FBA, ten reactions are certified excluded at $C=36$ (ACKr, ACt2r, FRUpts2, FUM, FUMt2_2, GLNabc, ICL, MALS, MALt2_2 and PTAr) and four at $C=37$ and 39 (FRUpts2, FUMt2_2, GLNabc and MALt2_2); these exclusions hold only at the stated $C$.

No TFA ($\delta=0$) endpoint was met in either family at any size limit, so every TFA reaction set is an inner set of confirmed reactions (Table N, Figs O and P). Outer sets come from the certified FBA unions through verified nesting, minus any reaction-level exclusion. Pools are formed post hoc: the pool at $C$ collects the distinct confirmed supports with $|S| \leq C$ from all runs at size limits up to $C$. In the frozen family, the pools contain 49, 49 and 58 reactions at $C=36$, 37 and 39. No benchmark run certified a TFA exclusion in this family. Two reactions are nevertheless excluded by earlier evidence on the same saved problem. The direct exact queries of Section 10.11 asked whether any TFA ($\delta=0$) solution with at most 37 active counted reactions uses FRD7, or SUCDi. Both were certified infeasible: Z3 and cvc5 reported infeasibility for the same query, and Ethos accepted each cvc5 proof. Their constraint files are byte-identical to the benchmark's own reconstruction of these two questions in the frozen family, including both floating-point residues. Hence FRD7 and SUCDi take part in no frozen-family TFA support of size at most 37, and therefore in none of size at most 36. These certificates do not cover $C = 39$ or the sensitivity family. They are not benchmark runs and contribute no timing or completed endpoint. Before its deadline, B classified 264 of the 508 FBA supports at $C=36$ (54 confirmed) and 118 of the 3,208 at $C=37$ (63 confirmed). B left 210 ($C=36$) and 55 ($C=37$) supports with a Z3-only infeasibility result, because it defers their cvc5 and Ethos checks to the end of its filter loop, which ran to the deadline. B certified none of them; one of the 55 contains FRD7 and is excluded by the earlier certificate, and the other 264 stay unresolved. In the sensitivity family, the pools contain 58, 60 and 63 reactions. Confirmed supports of size 35 exist in both families (2 distinct supports in the frozen family, 8 in the sensitivity family). In the frozen family, 97 of the 186 confirmed witness records have an active flux exactly at the binary $\varepsilon$, as do 87 of the 257 records of the sensitivity family; each of these witnesses holds only at the frozen $\varepsilon$ or a smaller threshold, and a higher threshold would reject these particular flux distributions.

None of the 186 confirmed witness records of the frozen family (144 distinct supports) uses O2t. In the sensitivity family, 160 of the 257 records (141 of 226 distinct supports) use O2t, all 160 export water, O2t, CYTBD and NADH16 are confirmed at every size limit, and the pools gain 9, 11 and 5 reactions relative to the frozen pools at $C=36$, 37 and 39; no reaction confirmed in a frozen pool is missing from the corresponding sensitivity pool. These are counts from search pools that differ in what was classified and in throughput, not comparable rates. The absence of aerobic witnesses in the frozen family is consistent with its residues but is not certified: O2t remains unresolved in the frozen family at every size limit. On the same FBA supports, in the same order, B classified the first 111 supports at $C=36$ as 54 confirmed and 57 Z3-only infeasible in the frozen family and as 111 confirmed in the sensitivity family, and the first 28 at $C=37$ as 2 confirmed and 26 Z3-only infeasible against 27 confirmed and 1 Z3-only infeasible. Because the families are different models and Z3-only results are unresolved, these differences show what the sensitivity family admits, not what the frozen family excludes.

**Table N. FBA endpoints and TFA ($\delta=0$) bounds in both families. Confirmed reactions are pooled post hoc; outer sets come from the certified FBA unions through verified nesting, minus reaction-level exclusions. Support-count bounds are valid bounds, never estimates. † Certified by the earlier direct queries of Section 10.11 on the identical frozen-family problem ($C$ = 37; query SHA-256 47d0f448… for FRD7 and c27b3d0d… for SUCDi). At $C$ = 36 the exclusion follows from the size limit. These results come from outside the timed runs.**

| Family | $C$ | FBA supports; FBA union (Q) | TFA confirmed (W) / valid outer set | Unresolved reactions | TFA support count |
|---|---|---|---|---|---|
| Frozen | 36 | 508; 65 | 49 / 63 (FRD7, SUCDi excluded, Q†) | 14: ADK1, AKGDH, CYTBD, D_LACt2, LDH_D, MDH, ME1, ME2, NADH16, O2t, PPS, SUCCt2_2, SUCCt3, SUCOAS | 56 to 506 |
| Frozen | 37 | 3,208; 71 | 49 / 69 (FRD7, SUCDi excluded, Q†) | 20: the 14 above, ACKr, ACt2r, FUM, ICL, MALS, PTAr | 118 to 3,155 |
| Frozen | 39 | ≥ 45,893 (open); 71 | 58 / 71 | 13: ACKr, ACt2r, CYTBD, D_LACt2, FRD7, FUM, ICL, LDH_D, MALS, NADH16, O2t, PTAr, SUCDi | ≥ 144; no upper bound |
| Sensitivity | 36 | same FBA family | 58 / 63 (FRD7, SUCDi excluded, Q) | 5: AKGDH, ME2, SUCCt2_2, SUCCt3, SUCOAS | 157 (159 with transferred) to 506 |
| Sensitivity | 37 | same FBA family | 60 / 71 | 11: ACKr, ACt2r, AKGDH, FRD7, FUM, ICL, MALS, ME2, PTAr, SUCDi, SUCOAS | 194 (255) to 3,206 (Q at $C=36$ and the size-limit argument) |
| Sensitivity | 39 | same FBA family | 63 / 71 | 8: ACKr, ACt2r, FRD7, FUM, ICL, MALS, PTAr, SUCDi | ≥ 227 (≥ 314); no upper bound |

Lower bounds count distinct confirmed supports; in the sensitivity family they include P399 (Table O), and the value in parentheses adds the frozen-family supports that stay valid under the declared transfer. The sensitivity upper bounds are the certified FBA counts minus the two certified infeasible supports of size 36. At $C=37$ this uses the certificates obtained at $C=36$ and the fact that a fixed-support query has the same solutions at every $C \geq |S|$; no sensitivity-family certificate exists for a query at $C=37$. The frozen-family upper bounds at C = 36 and 37 subtract the 2 and 53 certified FBA supports that contain FRD7 or SUCDi, because a TFA support containing either reaction would contradict the certificates of Section 10.11. No Z3-only negative lowers any upper bound.

#### 6.4 Minimum size and certified exclusions

Table O gives the six diagnostic outcomes. Each saved query was checked against its own digest, its recorded SHA-256 and a rebuild from the family definition; all three agree for all six supports, and every support lies in the certified FBA set of A. P399, one of the two FBA supports of size 34, has an exactly validated TFA ($\delta = 0$) witness: it takes up O2t, exports water through H2Ot and has ACALDt inactive, and its smallest active flux is about $1.3 \times 10^{-2}$, so it remains a valid witness for any threshold up to that value, far above the benchmark value of $\varepsilon$. P399 confirms no new reaction: all 34 of its reactions were already confirmed in the sensitivity pool at $C = 36$. P454 and P455 are certified infeasible; each of these negatives excludes its own support only, and whether the pair FRD7 and SUCDi alone forces infeasibility was not tested. P407, P298 and P394 reached the 1,800 s limit without a point or a proof and remain unresolved.

**Minimum support size.** In the sensitivity family, the minimum TFA ($\delta = 0$) support size is 34. P399 gives the upper bound. The lower bound rests on three verified ingredients: (i) the exhaustive FBA enumeration at $C = 36$ is certified (exhaustion query a31eee41…, level Q, after 508 exact-pattern cuts), so every FBA support with $|S| \le 36$ is one of the 508, the smallest of which has size 34; (ii) the sensitivity family uses the frozen FBA family itself, so this certificate applies to it; (iii) its TFA family nests structurally in the FBA family, so a TFA point restricted to the FBA variables is an FBA point with the same counted support. A TFA support with at most 33 reactions would therefore be an FBA support smaller than 34, and none exists. The argument needs no size limit, because every smaller support lies below $C = 36$; 34 is also the FBA minimum. In the frozen family, the same argument gives the lower bound 34 and confirmed supports of size 35 give the upper bound; its two supports of size 34 were never classified, so its minimum lies in [34, 35].

**Reaction-level exclusion.** In the sensitivity family, no TFA ($\delta = 0$) support with $|S| \le 36$ contains FRD7 or SUCDi. This statement needs three ingredients, all verified: (i) the certified exhaustive FBA enumeration at $C = 36$; (ii) certified infeasibility of every FBA support that contains the reaction (exactly P454 and P455, for both reactions); and (iii) the verified nesting. It does not cover other size limits (at $C = 37$, 53 FBA supports contain FRD7 and 49 contain SUCDi, and only these two are certified infeasible), the task without a size limit, or the archived floating-point statuses, which use the same constraints at $C = 37$ and a threshold of $10^{-5}$ with floating-point solvers (level N). In the frozen family, the same two reactions are excluded at $C \le 37$ by a different certificate, the direct queries of Section 10.11 (Section 6.3). The two families are different models, so neither exclusion is attributed to the residues or to their removal. No other reaction qualifies: AKGDH and SUCOAS occur in two FBA supports each, both unresolved in the diagnostic, and ME2, SUCCt2_2 and SUCCt3 occur in 47, 6 and 8 supports, none of them certified infeasible. After the diagnostic, the sensitivity family at $C = 36$ has 58 confirmed reactions, a valid outer set of 63 and five unresolved reactions (Table N).

**Table O. Final targeted diagnostic: existential fixed-support TFA ($\delta=0$) query on six certified FBA supports, tested in the sensitivity family at $C=36$. Pnnn is the position of the support in the seed-0 FBA enumeration, followed by the leading digits of the SHA-256 of its sorted reaction identifiers. Wall times are end to end, including construction, solving, proof export and proof checking.**

| Support | Size | Reactions of interest | Outcome | Evidence | Wall (s) |
| --- | --- | --- | --- | --- | --- |
| P399 (13e75b37…) | 34 | size-34 support | confirmed (W) | exact witness, revalidated; satisfies the saved query 8d5ad40d… exactly | 101.7 |
| P407 (a6e07a42…) | 34 | size-34 support | unresolved (U) | process timeout; no point, no proof | 1,797.9 |
| P298 (e7499d7b…) | 36 | AKGDH, SUCOAS | unresolved (U) | process timeout; no point, no proof | 1,797.7 |
| P394 (2029c658…) | 36 | AKGDH, SUCOAS | unresolved (U) | process timeout; no point, no proof | 1,798.0 |
| P454 (e3aab9a6…) | 36 | FRD7, SUCDi | certified infeasible (Q) | Z3 and cvc5 infeasible on query b851e77f…; Ethos correct; proof 832,484 B | 14.3 |
| P455 (f9e64823…) | 36 | FRD7, SUCDi | certified infeasible (Q) | Z3 and cvc5 infeasible on query 37739ebe…; Ethos correct; proof 832,482 B | 14.3 |

#### 6.5 Exact satisfiability recheck of the stalled discovery queries

Each of the 14 direct TFA enumeration (C) and CENSUS (D) runs was censored during a single discovery query, which ran in the incremental Z3 session of the run (one thread, 1.00 CPU-second per wall second, small memory growth). These queries were called satisfiable because witnesses found by other runs answer them. To check this label, each query was rebuilt post hoc as a standalone query from the family, the size limit and every exact-pattern cut (C) or the condition that some unseen counted reaction is active (D). The sessions saved no query bytes, so this reconstruction is tied to each run by the recorded base SHA-256, the recorded number of cuts or unseen reactions and the shared cut code; rebuilding it is deterministic. Every cited witness was then evaluated exactly against the reconstructed query (rational arithmetic, tolerance 0, no solver); frozen-family witnesses entered the sensitivity queries through the declared transfer. Five evaluator controls passed, among them a blocked support failing exactly its cut, a support without an unseen reaction failing exactly the disjunction, a perturbed flux failing, and an untransferred frozen-family point being refused. All 14 queries keep the label satisfiable (Table P), and every sensitivity query is also satisfied by witnesses of that family alone. These censoring steps were therefore searches for a solution, not refutations. Steps that were never called satisfiable remain unresolved: the last filter step of the frozen B run at $C=37$ (Z3 unknown at the deadline), the filter steps in flight when the sensitivity B runs were stopped (one of them, at $C=37$, ran for at least 1,142.7 s), and the three timed-out diagnostic queries, for which no existing witness has the exact support. Whether the difficulty lies in the queries themselves or in the state of the incremental sessions was not tested.

**Table P. Exact satisfiability recheck of the 14 stalled discovery queries. In-flight time measures how long the query had run when the run ended; a ≥ sign marks a lower bound. Witnesses: cited supports that satisfy the reconstructed query exactly, of those cited; for the sensitivity family, the number found by that family alone is given in parentheses.**

| Family | Run | Reconstructed query | In flight (s) | Witnesses | Label |
| --- | --- | --- | --- | --- | --- |
| Frozen | C, $C=36$, seed 0 | 444a6eb3… (20 cuts) | ≥ 1,753.8 | 36 of 36 | satisfiable |
| Frozen | D, $C=36$, seed 0 | 79184fe9… (34 unseen) | 1,781.8 | 39 of 39 | satisfiable |
| Frozen | D, $C=36$, seed 1 | ea37c1e9… (29 unseen) | 1,679.0 | 2 of 2 | satisfiable |
| Frozen | C, $C=37$, seed 0 | 1a563171… (1 cut) | ≥ 1,770.8 | 117 of 117 | satisfiable |
| Frozen | D, $C=37$, seed 0 | 6c79b72d… (34 unseen) | ≥ 1,650.8 | 93 of 93 | satisfiable |
| Frozen | C, $C=39$, seed 0 | e3877fc3… (22 cuts) | ≥ 1,753.1 | 122 of 122 | satisfiable |
| Frozen | D, $C=39$, seed 0 | 200172e1… (32 unseen) | 1,527.1 | 140 of 140 | satisfiable |
| Sensitivity | C, $C=36$, seed 0 | 6d3cfe2b… (2 cuts) | ≥ 1,723.4 | 156 of 156 (154) | satisfiable |
| Sensitivity | D, $C=36$, seed 0 | d6e7c78a… (39 unseen) | ≥ 1,759.7 | 156 of 156 (154) | satisfiable |
| Sensitivity | D, $C=36$, seed 1 | 209b5a71… (75 unseen) | ≥ 1,796.3 | 158 of 158 (156) | satisfiable |
| Sensitivity | C, $C=37$, seed 0 | fc32db4d… (1 cut) | ≥ 1,763.1 | 253 of 253 (192) | satisfiable |
| Sensitivity | D, $C=37$, seed 0 | 7def4c04… (23 unseen) | ≥ 1,643.7 | 113 of 113 (103) | satisfiable |
| Sensitivity | C, $C=39$, seed 0 | e177ba9b… (33 cuts) | ≥ 1,668.8 | 280 of 280 (193) | satisfiable |
| Sensitivity | D, $C=39$, seed 0 | 0e59f505… (75 unseen) | ≥ 1,794.3 | 313 of 313 (226) | satisfiable |

In the frozen family, the censoring query took 85 to 99% of the 1,800 s budget, after 1 to 22 earlier queries that took 11 to 267 s in total; in the sensitivity family it took about 91 to 99.8%, and two D runs stopped on their first query without producing a witness.

##### 6.6 Costs

Only one timed pair has a common endpoint and matching evidence: E and A on the certified FBA union. E took 38.6 s and 13.2 s and A 93.6 s and 282.0 s at $C=36$ and 37 (single runs, $n=1$; E is the additional FBA control of the protocol). In the 38.6 s run, E spent 22.1 s on the cvc5 proof of its residual query; A spent most of its time on its exhaustion proof and its check. No TFA endpoint completed, so there is no TFA timing ratio in either direction. In the sensitivity family, the same first CENSUS query at $C=36$ returned in 35.0 s under seed 0 and did not return within 1,796.3 s under seed 1 ($n=1$ each). In the frozen family, about 45% of the wall time of B at $C=36$ went to opening a fresh Z3 session per support, an implementation cost of that arm; the median wall time per classified support at $C=36$ was 4.4 s in the frozen family and 9.2 s in the sensitivity family. The A and B timeouts at $C=39$ were mostly per-support harness work (about 64% unattributed runner time), not solver time. In the diagnostic, P399 took 101.7 s end to end (98.0 s of existential Z3 solving), and P454 and P455 took 14.3 s each (Z3 1.18 s, cvc5 proof production and export 6.79 s, Ethos 0.73 s). Every run also carries about 62–66 CPU-s of multithreaded linear-algebra work from a construction check. The machine (72 cores) was shared, and the effect of its load on timing was not measured.

#### 6.7 Completion status

Table Q records the endpoints that remained open at the end of the benchmark. Several declared options were never run: a diagnostic that solves the censoring queries with fresh, non-incremental Z3 and cvc5 processes, an incremental variant of B, and a TFA family with a positive driving-force margin (TFA, $\delta > 0$). Computation for this benchmark is closed; the runs that were not started stay not started. The campaign, sensitivity analysis and diagnostic make up the completed computational record. The earlier direct exact queries that exclude FRD7 and SUCDi in the frozen family (Section 6.3) predate the benchmark and are not among its runs.

**Table Q. Unmet completion targets of the controlled benchmark.**

| Target | Frozen (primary) family | Sensitivity family |
| --- | --- | --- |
| Complete TFA reaction union (the primary endpoint) | unmet at $C=36$, 37 and 39 (14, 20 and 13 reactions unresolved) | unmet at $C=36$, 37 and 39 (5, 11 and 8 unresolved) |
| Exhaustive TFA support count | unmet; bounds only (Table N) | unmet; bounds only |
| Time to a complete TFA union; any TFA timing comparison | not measurable (all B, C and D runs censored) | not measurable |
| Certification of Z3-only negatives | 210 + 55 supports of B not certified by B (checks deferred to the end of the loop); one of the 55 contains FRD7 and is excluded by the earlier certificate (Section 6.3) | 1 support of B unresolved |
| Minimum TFA support size | open in [34, 35] | 34 (Section 6.4) |
| Supports of size 34 | both unclassified | P399 confirmed; P407 unresolved |
| AKGDH and SUCOAS at $C=36$ | unresolved | unresolved (P298 and P394 timed out) |
| Exhaustive FBA support count at $C=39$ | unmet (at least 45,893) | same FBA family |

| Target | Frozen (primary) family | Sensitivity family |
| --- | --- | --- |
| Planned runs | 28 of 45 not started | 16 of 27 not started |
| Seed replication | only A and D at $C=36$ have two seeds | only B and D at $C=36$ |
| Effects of the individual edits | not applicable | not separable (joint H2Ot and ACALDt edit) |

#### 7 Earlier Pseudomonas putida protocol

The *Pseudomonas putida* KT2440 iJN1462 application uses the archived native reconstruction and defined-medium bounds [16]. It provides an independent-organism task comparison; the reconstruction had already appeared in the earlier numerical transfer study and was not an unseen statistical holdout. All 2,145 native balance rows and 2,546 counted reaction identities are retained. Biomass is fixed to zero, ATPM is restored to the source’s literal fixed value 0.92, glucose uptake is at most ten and flux bounds are capped at 100. $CO_2$ and bicarbonate uptake are closed. The maintenance task changes no other native task bound. The pyruvate task additionally sets the native pyruvate exchange lower bound to 0.1; this boundary reaction is uncounted. Fluxes use mmol $gDW^{-1} h^{-1}$.

Before native calls, 89 shared central-carbon/energy anchor reactions and eighteen organism-specific glucose, redox and respiration anchor reactions (107 in total) define 106 metabolites. Every counted native reaction whose metabolite set is contained in these metabolites is admitted, producing 125 candidates. Other counted reactions are fixed to zero, preserving their identities and every native row. No solver outcome determines pool membership. FBA and loopless families share identical physical constraints. The loopless layer supplies unbounded metabolite potentials and signed separating energies for potentially nonzero internal reactions, excluding ATPM and boundary reactions. A strict unit separation is a mathematical certificate, not a measured energy bound.

The separately frozen primary phase reserves at most 400 operations and 14,400 s. Each exact engine has a hard process deadline of 30 s, including construction, export and audit; the external checker has 180 s. Full-model base-only feasibility calls have 60 s and supply scientific positives only after a complete counted-floor audit. Minimum search starts with ceiling 32 and at most eight bisection queries. Direct union expansion has at most sixteen residual queries per endpoint, at the current witnessed upper ceiling, one slot above and common ceiling sixteen. Unresolved minima keep these as absolute-ceiling targets. EDD-present and EDD-absent queries at the common ceiling distinguish an empty family from nonempty membership or necessity decisions. Full-reconstruction EDD-absent feasibility queries impose no reaction budget.

Independent standard-library reanalysis completes before the focused phase is frozen. That phase reserves at most 220 operations and 14,400 s, with 90 s per exact engine and 360 s per external check. It permits at most six additional FBA minimum queries, extends the new FBA support into loopless variables and checks EDD-present/absent branches at the current witnessed upper ceiling and one slot above. All original short-deadline failures remain in the primary records. These follow-ups refine biological decisions and do not replace the matched performance benchmark.

Maintenance witnesses are freshly audited at $10^{-6}$, relative to the primary $10^{-7}$ floor. At ceilings ten, eleven and sixteen, at most 48 focused support-extension queries recover any missing parent participants, requiring each queried reaction explicitly. A fixed-support negative constrains only that chosen support. Lower-floor parent exclusions transfer to a higher-floor child only after physical-family inclusion is checked; closure requires complete higher-floor coverage of its outer set.

The unrestricted EDD-free FBA witness supports receive separate loopless extensions while retaining all native physical rows. Every accepted extension is checked against each nonzero internal reaction of the full reconstruction using one global metabolite-potential assignment. Zero-flux reactions impose no strict energy sign. This supplies a full-model loopless positive, whereas failure of an extension excludes only its selected support. All ledger events, complete rational points, actual SMT exports, proof references and failure records are preserved in the review archive.

#### 8 Earlier maintenance and export analyses

**Table A. Maintenance unions in the predeclared *P. putida* family. Equal endpoints denote qualified closure; higher-floor positives are freshly audited and parent negative evidence transfers only to a checked child.**

| Layer | Activity floor | Absolute ceiling | Participation bounds |
| --- | --- | --- | --- |
| FBA | $10^{-7}$ | 10 | 11 |
| FBA | $10^{-6}$ | 10 | 11 |
| FBA | $10^{-7}$ | 11 | 17 |
| FBA | $10^{-6}$ | 11 | 17 |
| FBA | $10^{-7}$ | 16 | 42 |
| FBA | $10^{-6}$ | 16 | 42 |
| LOOPLESS | $10^{-7}$ | 10 | 11 |
| LOOPLESS | $10^{-6}$ | 10 | 11 |
| LOOPLESS | $10^{-7}$ | 11 | 17 |
| LOOPLESS | $10^{-6}$ | 11 | 17 |
| LOOPLESS | $10^{-7}$ | 16 | 42 |
| LOOPLESS | $10^{-6}$ | 16 | 42 |

Both primary-floor maintenance minima are ten and both pyruvate minima are twenty-two. The original pyruvate FBA interval is 16–23 and the original loopless interval is 12–23. Empty ceiling-sixteen families raise both lower bounds to seventeen before the focused phase. New FBA ceiling-19 and ceiling-21 refutations and a ceiling-22 point resolve the FBA minimum; an audited loopless extension and checked inclusion resolve its child. The original short-deadline failures are not overwritten.

The independent-organism phases reserve 230 operations: 201 actual solver API calls and 29 external proof checks. Both ledgers close. Standard-library reanalysis checks 133 retained exact points and 201 actual SMT exports, independently reconstructs all frozen native/task and loopless families, replays equivalent zero deductions, binds every query to its actual worker input/result and validates all promoted refutation references. These records are computational evidence, not biological replicates. The complete machine-readable report is included in the deposit.

The full-model EDD-free queries impose no cardinality budget. A positive loopless support extension is checked against every nonzero native internal reaction, including reactions outside the candidate pool. A negative support extension constrains only that selected support. All higher-budget export unions remain open. Physical projection never transfers a candidate exclusion to an expanded reaction pool. Every source freeze, deadline, failure, complete point and proof is retained in the new review archive; earlier compressed releases remain immutable.

### 9 Earlier computational protocols

#### 9.1 The participation target

Let $F_{\varepsilon}$ contain all states satisfying the frozen stoichiometric, flux-bound, task and optional thermodynamic constraints. For each counted reaction $j \in J$, introduce binary activity $z_j$ with

$$
\begin{gathered}
z_j = 0 \Rightarrow v_j = 0, \\
z_j = 1 \Rightarrow v_j \geq \varepsilon \text{ or } v_j \leq -\varepsilon.
\end{gathered}
$$

In the final comparison, exclusive binary forward and backward activities $f_j, b_j$ enforce this relation through

$$
\begin{gathered}
z_j = f_j + b_j, \\
v_j \geq \varepsilon f_j + \ell_j b_j, \\
v_j \leq u_j f_j - \varepsilon b_j,
\end{gathered}
$$

where $\ell_j, u_j$ are the finite native flux bounds. Directions unable to attain the floor are disabled. The permitted intervals are $\{0\}$, $[\varepsilon, u_j]$ and $[\ell_j, -\varepsilon]$. This standard linear formulation replaces activity indicators while preserving all base thermodynamic indicators. Count each net reaction once. No secondary flux-parsimony objective is applied. A positive activity floor removes admissible counted fluxes strictly between zero and that floor; it is part of the family definition.

Define $k^{\star} = min_{F_{\varepsilon}} \sum_{j} z_j$ and the absolute-ceiling family

$$H_C=\{(v,z,\ldots)\in F_\varepsilon:\sum_j z_j\le C\},$$
$$A(C)=\bigcup_{(v,z,\ldots)\in H_C}\{j:z_j=1\}.$$

The near-minimum participation union is $A(k^\star+m)$ for integer $m\ge 0$. The final query models also impose an available qualified minimum lower bound as a redundant inequality. If $H_C$ is infeasible, its union is empty. An infeasible task, in contrast, provides no feasible near-minimum network family.

#### 9.2 Direct search and certificates

Maintain $A^-$, the union of validated witness supports, and $A^+$, the counted universe minus proven absences. Membership probing sets one unseen activity to one, retains its whole witness if feasible, and excludes that reaction only after qualified infeasibility. Expansion asks whether $\sum_{j\notin A^-} z_j\ge 1$ is feasible. Its infeasibility excludes every remaining unseen reaction in one call. Maximum coverage maximises that same sum; a qualified global integer upper bound below one proves that no unseen participant remains. A zero-gain incumbent without such a bound does not close the union. The fixed hybrid uses two coverage queries followed by membership probes.

All four policies preserve the target family across queries. Time limits with no decisive evidence leave unresolved reactions in $A^+$. A witness must satisfy the complete frozen problem, the activity relation, the ceiling and the specific query. Closure means $A^-=A^+$ and does not imply support-family exhaustion.

#### 9.3 Bounds with an unresolved minimum

An audited feasible support provides an upper cardinality bound $U$. A finite, eligible native minimisation bound provides an integer candidate lower bound $L$ by rounding upward with a stated numerical margin. A floating-point dual bound gives only a candidate: the containment below holds only if $L$ is a valid lower bound, which the numerical policy does not guarantee and which later counterexamples contradicted in two genome tasks. If $L\le k^\star\le U$, monotonicity gives

$$H_{L+m}\subseteq H_{k^\star+m}\subseteq H_{U+m}.$$

Accordingly, use witnessed positives from $H_{L+m}$ and absences proved over $H_{U+m}$ to bracket the true near-minimum union. A participant found only in the larger family is not promoted to a positive in the true family. An infeasible smaller family supplies the valid empty lower set. Across methods, combine positive evidence by union and outer sets by intersection only for identical targets. Agreement of these bounds can close participation while $L<U$. Artificially withheld minimum certificates are explicitly distinguished from naturally interrupted optimisation.

#### 9.4 Matched comparisons

Analytical matched families have identical counted universes, minimum cardinality $q$, union size $2q$ and two or $2^q$ alternative minimum supports. Widths are $q=8,16$. Metabolic comparisons use aerobic core-model glucose FBA/TFA and acetate FBA at $m=0,1,3$. All policies receive the same validated initial witness for a context and seed. Three solver seeds are computational repeats, not biological replicates.

The reaction-enumeration adaptation follows the state-flip principle in the archived DEXOM-Python source: attempt inactivation of initially active reactions and both permitted directions of initially inactive reversible reactions. Inactivation infeasibility is not used as union absence. Integer-cut enumeration excludes each complete counted support while retaining the common ceiling family, following the alternative-network enumeration principle used by MiNEA [45,46]. These are adaptations to a common net-reaction cardinality target, not performance measurements of the original packages or their expression objectives and directional representations.

Each benchmark policy has 12 s including query-model construction and auditing, at most 96 queries, and 4 s per native call. Shared cardinality conditioning has 45 s and is reported separately. We report closure rates, query counts, query wall time and end-to-end cost. Two-ceiling attempts are separate absolute targets; the subminimum analytical targets have empty truth unions. The matched $q=16$ query-count panel uses only the known construction ceiling $C=16$. Timeouts and rejected numerical attempts remain in the denominators. Paired time ratios are descriptive and shown only when both policies close; they cannot replace the closure-rate comparison. These timings begin from archived inputs and omit input loading and thermodynamic database preparation.

#### 9.5 Robustness and biochemical constraints

The glucose core robustness experiment uses FBA and TFA at activity floors $10^{-5}$, $10^{-6}$ and $10^{-7}$ mmol $gDW^{-1}h^{-1}$. Additional arms use presolve level two, net-flux coordinates multiplied by 100, TFA with a positive driving-force margin ($\delta=10^{-3}$ kJ $mol^{-1}$ on covered reactions), and a loopless layer. Scaling changes native net-flux bounds, row coefficients, task rates and the activity floor consistently; scaled witnesses must also pass the original physical-unit audit. Each robustness policy has 18 s per target and 5 s per call.

The loopless layer introduces unbounded auxiliary metabolite potentials $\mu$ and internal reaction energies $g=S_{int}^{T}\mu$. A nonzero forward or backward flux forces $g_j\leq-1$ or $g_j\geq1$, respectively; exchange and task reactions are excluded. No floor is imposed on uncounted background fluxes. A closed internal circulation $c$ would satisfy $c^{T}g=\mu^{T}S_{int}c=0$, contradicting strict opposition of energy and active cycle direction. These energies are separating certificates rather than measured Gibbs energies. This implements an established loopless principle [7]; it does not repair missing thermodynamic data.

#### 9.6 Whole-network tasks and independent numerical validation

The task pilot fixes all biomass reactions to zero and retains the full reconstruction. E. coli iML1515 supplies glucose and acetate ATP and lysine FBA contexts and glucose TFA contexts for both tasks. P. putida iJN1462 supplies a glucose ATP FBA transfer. ATP hydrolysis is at least 8.39 mmol

$g\,DW^{-1}\,h^{-1}$; ATPM upper bounds are released to 100 for this task, including iJN1462’s native fixed maintenance. The lysine demand is at least 0.1; its artificial drain is excluded from counting and native ATP maintenance is retained. All other non-exchange, non-biomass reactions are counted once at $\varepsilon = 10^{-7}$. Glucose and acetate uptake bounds are 10 and 30, respectively, and all flux bounds are capped at 100. Literal medium entries and trace-cofactor allowances are archived. Minimum preparation has 90 s; each query policy has 20 s and 5 s per call. Unresolved minima use the two-ceiling enclosure.

For every ATP context, a separate feasibility control closes substrate uptake through all exchanges except water and protons and retains the ATP demand. This control has no counted activity floor and has 30 s per native solve. Substrate-free ATP feasibility blocks a physiological ATP-routing interpretation under that model policy; its infeasibility does not prove absence of every possible internal cycle.

Gurobi 12.0.3 uses one thread, integrality and feasibility tolerances $10^{-9}$, zero MIP gaps and primary presolve zero. The final linear repeat adds NumericFocus=3 and IntegralityFocus=1. The earlier robustness matrix uses the original indicator activity formulation and its declared settings; those timings are not pooled with the final benchmark. The minimum supported feasibility tolerance is $10^{-9}$. The full independent primal audit permits absolute errors up to $10^{-8}$, a 10% margin at the lowest activity floor. Solver settings are read back from each call. All thermodynamic variables, Gibbs rows, shared uncertainty and active indicators are audited, together with activity, direction helpers, linear activity rows and query consistency. Rejected witnesses are retained without contributing membership evidence.

The initial comparator contained a reversible-bound restoration error, which was corrected in a separate recorded repeat. Subsequent indicator runs, a normalised indicator variant and the explicit linear variant exposed numerical contradictions even after positive witnesses passed independent audits. All attempts remain archived. A separately feasible counterexample overrides a reported absence or minimum lower bound; the affected certificate is withdrawn, rather than transferred to a pruned model. Genome-scale exclusions from the disputed Gurobi profile are withheld. This is a failure of these recorded configurations, not evidence about the correctness of the original DEXOM or MiNEA software.

Selected analytical, core and genome task problems are independently compiled with PySCIPOpt 6.2.1 and SCIP using explicit linear activity, preserved base indicators and full-primal reauditing. Independent minima have 45 s and membership tests 15 s. A complementary continuous counterexample search substitutes respiratory reactions in an otherwise fixed lysine support, retaining the full original FBA constraints and activity floor. These checks corroborate or refute selected numerical decisions; they are neither exact-arithmetic proofs nor a second-solver validation of every union. The non-GMP SCIP build reports a lower limit of $10^{-10}$ for internally requested LP tolerances; requested top-level feasibility tolerance is $10^{-9}$ and all returned primals receive the same independent audit.

Every native solve, including controls and failures, consumes a persistent phase ledger. The original phase cap is 3,500 calls. The repaired and linear benchmark and task repeats have separate caps declared before their first calls. These isolated budgets are not retrospective increases to an exhausted original budget. Sources, inputs, complete primals, source digests and unsuccessful attempts are retained. Reanalysis starts no optimiser.

#### 9.7 Exact refutation and independent negative promotion

The follow-up reconstructs a rational feasible point in the disputed acetate lysine support. Integer helpers and zero fluxes are fixed; rational Gaussian elimination solves all remaining equalities. Bounds and inequalities determine a one-dimensional feasible interval whose midpoint is checked against every original and exported native row. Exactness refers to binary rational native coefficients, not the precision of biological measurements. A separate rational Farkas-ray checker is tested against valid and invalid linear certificates; it is not an exact verification of a MIP search tree.

For new genome queries, exclusion promotion requires infeasibility from two independently compiled solver engines on an identical base digest, activity floor, counted universe, absolute ceiling and unseen-reaction constraint. An audited counterexample overrides either negative. A timeout leaves the negative unqualified. The cofactor study uses Gurobi primal simplex for independent feasibility checks and SCIP for discovery; the higher-floor pilot separately uses the original linear Gurobi policy. Its altered floor is a distinct family. Minimum preparation limits are 90 s for the first cofactor study and 30 s for the higher-floor pilot; absolute union queries and checks have 30 s limits. The latter study retains the full model and makes no relative-minimum assumption. Flux illustrations are normalized to a common ATP requirement and reaudited. The four numerical phases have call caps of 40, 120, 150 and 80; the brave-comparison phase has a 3,000-call cap. No cap is increased after execution begins. Two-engine agreement remains numerical corroboration rather than an exact global optimality proof.

#### 9.8 Reference-bound exact rational participation queries

The subsequent exact study uses continuous FBA base rows and Boolean signed-flux activity in quantifier-free linear rational arithmetic. Z3 4.15.8 and cvc5 1.4.1 compile the same neutral query independently [1–3,47]. Every frozen floating coefficient, bound and activity floor is interpreted as its exact binary rational value. We impose $a_j \Leftrightarrow (v_j \geq \varepsilon \vee v_j \leq -\varepsilon)$ together with $a_j \vee v_j = 0$ and sum real-valued Boolean indicators for cardinality. At $\varepsilon = 10^{-7}$ this describes the same signed activity intervals as the linear formulation. It introduces no numerical acceptance tolerance. Complete rational positive points are independently checked with Python `Fraction` against all original rows, bounds, task, activity and query conditions.

The biological study predeclares a 163-reaction candidate family from eight complete iML1515 subsystem annotations, two anchors and 28 explicit transport reactions. The subsystems are glycolysis/gluconeogenesis, pentose phosphate, citric acid cycle, pyruvate metabolism, oxidative phosphorylation, anaplerotic reactions, glyoxylate metabolism and methylglyoxal metabolism.

ATPM and DHAPT are the anchors. The catalog retains each selection reason. Every original counted reaction outside this pool is fixed to zero; all 1,877 native FBA rows, 2,712 variable identities, 2,373 counted identities, medium, ATP requirement and remaining bounds are retained. Native and GLCDpp-unavailable arms differ only in the declared enzyme availability. These restrictions define a curated family distinct from the unrestricted genome. Common absolute ceilings are 10, 11, 15 and 16. No relative-minimum claim is inferred until that arm’s minimum bracket closes.

Only dual-engine UNSAT agreement on the same query digest, followed by a successful external CPC refutation check, promotes an exclusion. cvc5 exports a full proof with no permitted trust steps and detailed DSL rewrites. The pinned Ethos checker is invoked with `--require-proof-of-false`; a reference command binds its global assumptions to the actual saved cvc5 SMT-LIB file [3,4]. An exact normalization helper, the reference-normalisation program `census_ref_normalize`, reconciles scalar division and unary-negative syntax; it belongs to the trusted base of every exclusion together with Ethos and the pinned CPC signatures. An independent standard-library parser resolves SMT-LIB let bindings and verifies both engines’ actual assertion multisets against the neutral query. A proof paired with weakened input is rejected. Checker success is relative to the archived CPC calculus; this study does not establish formal soundness of every calculus rule, use the Lean Logos checker, or validate biological measurements. Failed exports, reference checks and time-limited proofs remain archived without exclusions.

The first biological encoding leaves minimum brackets open when proof checks reach 60 s. A separate phase applies logically equivalent simplification: homogeneous native equalities with one undetermined nonzero term establish zero flux, with every deduction replayed exactly; exact constant folding then removes true ground assertions. Closed cycles with multiple undetermined fluxes remain. Tightening uses only these entailed zeros, preserves the original family and retains every row for positive auditing. The simplified encoding has a newly declared 150 s proof-check limit; both encodings request 30 s native solver limits and separate 600-call caps frozen before execution. Native proof production and internal checking can overrun the requested SMT limit; actual elapsed time and overruns are retained. External checker subprocesses have enforced deadlines. All solver and external checker invocations are serial and ledgered. We report proof-check cost separately from solving and retain both attempts, rather than treating their changed encodings and limits as a matched speed comparison. A separate proof-only extension rechecks three unchanged saved refutations with limits of 360, 360 and 900 s under its own eight-call cap; it does not rerun the SMT searches or rewrite the original timeouts. Direct unseen-participant queries accumulate witnesses without support-exclusion cuts or enumeration. A checked minimum lower bound above a target ceiling proves that target’s family, and hence its union, empty. Substrate-free ATP controls close all exchange uptake except water and protons and impose no activity floor.

For availability comparisons with possibly open unions, let $N$ and $G$ denote native and GLCDpp-unavailable participation. Sound set-difference bounds are

$$N^{-} \setminus G^{+} \subseteq N \setminus G \subseteq N^{+} \setminus G^{-}.$$

A reaction witnessed in the native family and excluded from the restricted outer set is therefore provably lost even if the native union remains open. Subtracting two incomplete inner sets would not establish such loss. A small analytical truth oracle checks all sound enclosures for three-reaction nested families.

#### 9.9 Matched rational comparison and focused qualification

The additional validation used identical frozen core glucose FBA/TFA families with ceilings 34 and 37, activity floor $10^{-6}$ and computational seeds 0/1. We compared unseeded expansion with a brave-reasoning adaptation using clingo 5.8.0 and clingo-lpx 1.3.0.post1 [21,22]. Native binary variables, indicator implications, physical rows and counted net-reaction identities were retained. This compared the direct-union principle with matched physical constraints, rather than timing the original Meneco or Fluto packages. Neither method received a precomputed witness. Order alternated across seeds. Discovery had a 30 s budget including construction, grounding/compilation, auditing and process overhead. Expansion used at most twelve queries with 10 s deadlines. Both methods then received one residual qualification pass with 20 s per exact engine and 120 s for external checking. The discovery proposal and proof-qualified closure were recorded separately; a qualified residual could also supply new positive points. Hard parent-owned process deadlines included proof export. Failed construction before the native API was distinguished from solver calls in the persistent ledger.

The first ASP qualification failed a reverse-flux control. Retained diagnostics isolated a guarded-equality integration limitation in the tested encoding/version. Replacing each guarded equality by two equivalent non-strict inequalities passed twelve controls covering signed alternatives, binary switches, looplessness and weakened-reference rejection. Rejected setups remained in the archive and cost accounting. A separate focused phase used an equivalent Boolean prefix counter for cardinality and an indexed independent SMT parser. Both are established implementation techniques. The parser retained the same assertion-multiset checks, and exhaustive small counter controls and the twelve native controls preceded scientific use. Focused deadlines were 45 s per solver, 240 s per checker and 30 s for initial conditioned witness queries. This follow-up was not substituted into the matched comparison.

#### 9.10 Broader pools, independent task and modelling sensitivity

Complete annotation categories expanded the ATP pool from 163 to 1,201 candidates; an unrestricted arm admitted all 2,373 counted identities. Both used the same glucose medium, nongrowing task and ATP demand of 8.39 with ceilings 10/15. Glucose lysine production at 0.1, including the archived ATPM maintenance lower bound of 6.86, provided an independent task. Complete central-carbon, amino-acid, nitrogen and inorganic-ion annotation categories and declared transports defined its 595-candidate arm; a second arm admitted all 2,373 counted identities. Ceilings were 39/43 and the demand was not counted. This task had been studied numerically and was not an unseen biological holdout. Each 39-reaction seed required a fresh exact solve and full-row audit. All families used activity floor $10^{-7}$; minimum lower-bound queries and open unions remained explicit outputs.

Sensitivity retained the 163-candidate ATP family, with GLCDpp allowed at ceiling 15 and unavailable at 15/16. FBA tested floor $10^{-6}$, looplessness tested $10^{-7}/10^{-6}$, and unconditioned TFA tested $10^{-7}$. Selected physical FBA points were additionally extended into loopless and TFA auxiliary variables at both floors. Fixing a physical vector or recorded binary state defined a conditioned subfamily: a valid extension was audited in the original unconditioned model, but a refutation excluded only that conditioned state. The TFA parent retained identical FBA flux bounds and balance rows. Loopless constraints used unbounded row-space energy separators over all potentially nonzero internal reactions except the task; they did not impose measured chemical energies. Literal bound-zero reactions needed no separator.

Parent exclusions transferred only through a checked family projection. Every physical variable and native row was matched, child bounds could only tighten, counted identities were identical, and the new activity floor could not be smaller. The replayed exact zero deductions and residual-query coverage were checked, along with the original dual decisions and reference-bound refutation. No such projection transferred candidate absences to an expanded pool. Additional points could be pooled only after an exact audit at the reported floor and ceiling. In particular, blocked TFA positives could witness the allowed TFA family after a fresh full-family audit. These are set inclusions, not a novelty claim for the underlying mathematics.

### 10 Earlier results and their verification

The following detailed records preserve the original experiment sequence and its unsuccessful targets. Numerical statements of certification use their original floating-point acceptance policy. They are not retrospectively promoted into the paper’s primary exact evidence gate. Later counterexamples, qualified refutations and model-family restrictions take precedence when interpreting the final scientific conclusions. In particular, statements below that describe a bracket or an open union as current reflect the state at the time of that phase; Section 5 supersedes them where a later analysis settled the question, for example the GLCDpp-unavailable minimum (later proved to be 15) and its budget-16 union (later closed at 24).

#### 10.1 Direct search under matched limits

The final common-formulation matrix contains 252 method runs: six methods on 42 absolute-ceiling targets over three solver seeds. The 42 targets comprise 15 analytical and 27 core-model targets. Three additional analytical lower ceilings arise because the width-16 independent-family minimum remains numerically bracketed by $[12,16]$ at the conditioning limit. Their known construction minima are 16, so these lower-ceiling families are empty. Every retained analytical answer agrees with the appropriate ceiling-specific reference. None of these empty families is interpreted as an infeasible metabolic task.

Expansion closes 33 targets, membership 27, maximum coverage 29, the fixed hybrid 32, reaction-state flipping 15 and integer-cut enumeration 15 (Fig K). On the 27 metabolic targets alone, the corresponding closure counts are 18, 12, 17, 17, zero and six. Failed primal audits and contradictory certificates remain in these denominators. In particular, 21 metabolic state-flip runs are rejected; the repaired implementation still encounters numerical evidence failures. The comparison therefore concerns the recorded implementations and solver profile, not a measured performance disadvantage of DEXOM-Python itself.

Among pairs in which both methods close, the median expansion query-wall time is 0.268 times membership time over 27 pairs. The corresponding coverage ratio is 0.307 over 22 pairs, while the hybrid ratio is 0.981 over 26 pairs. These conditional ratios omit unsuccessful pairs and should be read with the closure counts. They neither establish an unconditional speedup nor include all costs of preparing a new biological model.

At the known $C=16$ ceiling, the independent analytical family contains 65,536 minimum supports and a 32-reaction union. Expansion closes in 11 queries at all three seeds, while membership takes 26–27. Maximum coverage makes two queries but stops without a sufficient closure bound; its small query count is not success. Enumeration reaches 96 queries without closure. The two-support matched family has the same minimum and union but is exhausted in two additional enumeration queries. Thus family cardinality can affect enumeration while direct union discovery and exclusion remain a different workload.

#### 10.2 Core-model comparisons

The explicit linear repeat recovers the same FBA minima and participation unions at all three seeds: glucose has $k^*=34$ and union sizes 35, 58 and 71 at $m=0,1,3$; acetate has $k^*=41$ and sizes 47, 62 and 70. These results agree with the earlier frozen experiment. Combining compatible evidence from the different policies closes each FBA target, even when a particular policy does not close within its own budget.

Glucose TFA retains minimum 34 and closes the strict union at 35 for every seed. At $m=3$, the combined brackets are $[68,70]$, $[68,70]$ and $[66,71]$. Their open status reflects the 12 s budgets. The longer earlier experiment closed this union at 68; the new partial bounds are consistent with that result and do not establish a changed biological family.

Fourteen independent SCIP control and core solves corroborate the selected Gurobi decisions. Both solvers recover the F4 minimum of three and the glucose core minimum of 34 in FBA and TFA. At absolute ceiling 37, SCIP validates FBA witnesses for `FRD7`, `FUM` and `SUCDi`, but reports their TFA queries infeasible; `PFK` remains feasible in both arms. These SCIP statuses are floating-point decisions at threshold $10^{-5}$ (level N). Exact queries at the stored binary value of $10^{-6}$ later certified the FRD7 and SUCDi exclusions and left FUM unresolved (Section 10.11). This corroborates selected minimum and membership results, rather than independently resolving all reaction unions.

#### 10.3 Activity thresholds and direction constraints

The earlier robustness matrix contains 70 policy runs. At floors $10^{-5}$ and $10^{-6}$, glucose FBA retains minimum 34 and closes unions 35, 58 and 71. At $10^{-7}$, the $m=3$ result remains $[71,75]$. Four low-floor membership runs are rejected after active bits are returned without their required flux. A separate presolve-two membership run is rejected because a later valid witness contradicts an earlier absence. The five rejected runs are withheld, not converted to biological exclusions (Fig J).

Five representation comparisons for which both answers close agree after fluxes are restored to physical units. Coordinate scaling and presolve tests leave the declared family unchanged; changing the floor or adding direction constraints does not. Agreement of selected transformations cannot establish numerical invariance for every possible profile.

The loopless FBA family retains minimum 34 but reduces the $m=3$ union from 71 to 70, excluding `SUCDi`. TFA with a positive driving-force margin ($\delta=10^{-3}$ kJ $mol^{-1}$) instead raises the minimum from 34 to 36. Its strict union has 42 reactions and its $m=3$ union has 67 at ceiling 39. The latter is not directly a subset comparison with the baseline TFA ($\delta=0$) union at ceiling 37. Loopless TFA remains open under the recorded budget. These results show which modelling restrictions can change participation while preserving the distinction between different absolute targets.

#### 10.4 Independent task checks recover feasible networks and refute two reported minima

All seven planned whole-network task contexts are retained. The final task interpretation uses independently audited feasible points and SCIP minimum bounds; the disputed Gurobi genome lower bounds are withheld. The available minimum brackets are:

| Model | Carbon | Task / arm | Minimum bracket |
| --- | --- | --- | --- |
| iML1515 | Glucose | ATP / FBA | $[10,10]$ |
| iML1515 | Acetate | ATP / FBA | $[14,24]$ |
| iML1515 | Glucose | Lysine / FBA | $[24,39]$ |
| iML1515 | Acetate | Lysine / FBA | $[38,38]$ |
| iML1515 | Glucose | ATP / TFA | no audited incumbent |
| iML1515 | Glucose | Lysine / TFA | no audited incumbent |
| iJN1462 | Glucose | ATP / FBA | $[10,10]$ |

The two TFA preparations reach their limits without accepted feasible points and do not establish task infeasibility. The ATP minimum of ten is corroborated in both organisms. SCIP recovers an optimal 38-reaction acetate lysine network below Gurobi’s claimed minimum of 39, and a valid 39-reaction glucose lysine network below its claimed minimum of 43. The latter minimum remains open at the independent 45 s limit. These are computational repeats and model-conditioned counts, not measured cellular network sizes.

The counted universes contain 2,373 reactions for iML1515 and 2,546 for iJN1462. All Gurobi genome absence evidence from this profile is withheld. Retained positive witnesses give strict-union inner sizes of 11 for glucose ATP in iML1515, ten for glucose ATP in iJN1462, and 38 for acetate lysine; at $m=1$ the acetate lysine inner set contains 42 reactions. Their outer sets remain the full counted universes. The open acetate ATP and glucose lysine minima do not supply positives within the smaller lower-ceiling families. No whole-network union is claimed closed (Fig L).

All four substrate-free ATP controls are infeasible under their stated uptake restrictions, with no counted activity floor. These results remove one specific energy-generation failure under the declared policy. They do not establish general freedom from internal cycles or physiological availability of each reaction in the recovered ATP routes.

#### 10.5 Exact counterexamples

The normalised-indicator task attempt had reported an 18-reaction glucose ATP outer set. A later full-model minimum solve produced an audited 12-reaction network containing participants outside that set, while the allegedly safe pruned model reported minimum 18. The counterexample invalidates the pruning premise, so the restricted optimum cannot be transferred to the original family. This attempt remains preserved as a failed qualification.

The explicit linear formulation also reports an incorrect acetate lysine closure. Replacing `CYTBO3_4pp` with `CYTBDpp` yields a feasible 39-reaction network, although the expansion run had declared every reaction outside its original support absent at ceilings 39 and 40. The continuous witness has exactly zero inactive flux, minimum active flux 1.524 and maximum balance residual $7.11 \times 10^{-15}$. A separate audit verifies every one of the constructed native model’s 9,000 linear rows and the bounds of all 9,832 variables. Reloading the exported LP reproduces infeasibility at the root relaxation without a start, whereas supplying the independently validated point returns an accepted feasible solution. Disabling cuts does not repair the failure; disabling scaling reaches the limit without an accepted point. These bounded diagnostics localise the contradiction to numerical solution of the unchanged model, but do not establish a generally reliable replacement profile.

These failures show why validated positives do not, by themselves, validate solver-reported negatives. The study retains the supported core and analytical findings, withdraws contradicted genome claims, and records numerical qualification as an unresolved prerequisite for broader application. Across the retained publication evidence, 3,547 witness records pass reauditing; records include reused points across methods. There are no accepted-primal or ceiling-specific analytical-reference failures after qualification. All 89 relocated historical evidence files and the frozen source digests remain unchanged.

#### 10.6 Reaction sets with an open minimum

The F4 control deliberately withholds its known $k^{\star}=3$ certificate. Supplying $[2,3]$ at $m=0$ yields participation sizes $[0,3]$, and supplying $[3,4]$ yields $[3,4]$. Supplying $[3,4]$ at $m=1$ instead produces the same four-reaction union at both bounding ceilings. The participation bracket therefore closes while the supplied minimum bracket remains open.

This is a constructive validation of the containment rule, not a naturally interrupted biological example. The glucose lysine and acetate ATP applications give naturally interrupted independent minimum brackets, but their participation enclosures remain broad. Together, these results establish the correctness and current practical limits of carrying the minimum uncertainty into the requested reaction union.

#### 10.7 An exact witness refutes an exclusion

The acetate lysine counterexample can be strengthened beyond a floating-point feasibility audit (Fig M, panels a and b). Fixing its zero fluxes and integer activities leaves 46 nonzero continuous coordinates and a rank-45 rational equality system. Exact elimination gives a one-dimensional feasible interval. Choosing an interior point rather than the approximate boundary produces a 39-reaction network containing `CYTBDpp`, outside the disputed closed union. All 9,000 native linear rows, every bound and all integer requirements for 9,832 variables hold exactly. A separate check passes the exported LP as well. Coefficients are interpreted as their exact binary rational native values; no numerical feasibility tolerance is used. The minimum active flux is 2.905. Reconstruction and verification start no optimiser.

The first equality reconstruction preserves the approximate free coordinate and misses the ATPM lower bound by less than floating-point resolution. It remains archived as a failed exact attempt. The final interior point verifies every inequality and avoids treating the passing approximate audit as an exact proof. Its feasibility conclusively refutes the corresponding infeasibility decision, irrespective of the solver’s subsequent behaviour.

Six standalone LP profiles, using primal simplex, dual simplex and barrier with and without scaling, all return independently audited feasible points. Three explicit MIP root profiles reach 15 s without an incumbent; they avoid the archived root-infeasibility decision but establish no replacement exclusion certificate. A higher-floor cold test at $\varepsilon = 10^{-5}$ also remains open, although the same rational point is exactly feasible in that altered family. These tests narrow the failure to the MIP execution path without identifying an internal solver cause or validating a general repair.

#### 10.8 Brave reasoning on identical support families

We align clingo brave consequences and CENSUS expansion on 54 analytical targets: widths $q = 4, 8, 16$, coupled and independent families, ceilings $q-1, q, q+1$, and three solver seeds. The Boolean encoding describes the same admissible supports as the flux model, retaining the independent c-route’s token-capacity constraint. The construction minimum $q$ is shared analytically. Each method receives 8 s including construction; CENSUS calls have 2 s limits and at most 40 queries. No exponential support list is constructed.

CENSUS starts from a constructive all-a flux witness when that witness fits the ceiling; clingo receives the support encoding without a supplied witness. Neither method short-circuits below-minimum targets using the analytical reference. Common fixture generation, encoding translation and seed construction precede the method timers; native model creation, ASP grounding, solving and CENSUS primal audits are timed. The measurements therefore include the stated initialization choices and do not isolate intrinsic solver performance.

Expansion closes all 54 targets; brave reasoning closes 48 (Fig M, panels c and d). Every returned enclosure contains the analytical truth. All six open brave targets belong to the independent width-16 family at ceilings 15 or 16. Brave reasoning nevertheless has the lower overall median query wall time, 0.0116 s versus 0.0405 s. Total recorded wall times are 48.77 s and 4.94 s, respectively, with the six 8 s interruptions driving the difference. Closure and cost therefore need separate comparison. An ASP solve contains internal consequence searches, so its one native API call is not a directly comparable unit of work to one MILP query; consequence updates and wall time are retained separately. These measurements concern an explicit brave-reasoning adaptation on shared support families, not the original Meneco or Fluto software.

#### 10.9 Cofactor availability

The native glucose ATP witness uses `GLCDpp`. Its model GPR is `b0124 or b0837`, corresponding to Gcd and YliI; PQQ dependence is relevant to both enzyme assignments [18,19]. We therefore define a separate availability sensitivity by fixing `GLCDpp` to zero while preserving all other rows, bounds, counted reactions and task conditions. This is a model-policy comparison motivated by established biochemistry, without a new gene-essentiality or experimental claim.

The native family has an audited ten-reaction respiratory witness. The GLCDpp-unavailable family has an audited fifteen-reaction fermentative witness involving `F6PA`, `GLCptspp` and `LDH_D` (Fig N, panels a and d). The latter count remains an incumbent. At $\varepsilon = 10^{-7}$, SCIP again certifies the native minimum of ten, but the independently compiled Gurobi primal-simplex query at nine reactions remains open. The stricter two-engine promotion gate therefore does not close the new minimum bracket. Raising the floor to $10^{-5}$ preserves both witnesses but also fails to produce matching independent minimum certificates within 30 s per solve. This earlier analysis therefore inferred no minimum-cardinality increase from disabling `GLCDpp`; a qualified refutation at budget 14 later fixed the GLCDpp-unavailable minimum at exactly 15 (Section 5).

Explicit ceilings permit direct union work without resolving that minimum. Six whole-network targets remain open: the native ceilings 10 and 11 have witnessed inner sets of eleven and outer sets of 2,372; GLCDpp-unavailable ceilings 10 and 11 have empty witnessed inner sets and outer sets of 2,371, while ceilings 15 and 16 have fifteen witnessed participants and the same broad outer sets (Fig N, panel b). An empty witnessed set does not imply an empty family. Literal bounds forbidding both activity directions provide the small analytical exclusions. A SCIP point at native ceiling 11 fails the full primal audit and contributes no membership evidence.

Normalizing both illustrated points to ATP demand 8.39 and reauditing the complete model gives glucose uptake 8.39 for the ten-reaction respiratory support and 4.195 for the fifteen-reaction fermentative support. Their respective ATP-to-glucose ratios are one and two (Fig N, panel c).

These are feasible witness properties rather than globally optimal yields. The GLCDpp-unavailable witness also lifts unchanged to the GLCDpp-available family. At the common ceiling 15, accepted points establish at least 23 GLCDpp-available participants and fifteen GLCDpp-unavailable participants. Because the remaining participation bounds were open, their set difference could not establish which reactions are lost beyond the explicitly blocked enzyme; exact enumeration later closed both unions, and exactly 36 reactions are lost at ceiling 15 (Section 5).

The follow-up consumes 317 logged native calls across five separately declared phases. All ledgers close, source freezes remain unchanged, and reanalysis rechecks accepted primals, analytical enclosures and both exact native-point proofs. Genome union closure and a generally reliable negative-certificate policy remain unresolved.

#### 10.10 Exact bounds for ATP maintenance

The exact candidate study retains all 1,877 native FBA rows and 2,712 variables while fixing counted reactions outside the predeclared 163-reaction pool to zero. It provides a tractable application of direct participation queries to a biologically annotated family, rather than a certificate for the unrestricted reconstruction (Fig 3 of the main article). All accepted points satisfy every original row and bound with zero tolerance; both actual solver exports independently match the neutral query.

The native minimum closes at 10 counted reactions. With GLCDpp unavailable, the minimum bracket at this stage is 14–15; a later exact query closed it at 15. The original simplified phase records a 12–15 bracket: its next refutation reaches the 150 s checker limit. The separate extension rechecks that unchanged saved proof without restarting either SMT search; the passing refutation raises the lower bound. The fifteen-reaction feasible point remains the upper bound. These certificates establish a larger minimum in this curated family, without asserting a fifteen-reaction optimum or transferring the lower bound to the genome.

The native unions at absolute ceilings ten and eleven contain 11 and 12 participants. At ten, the union includes both glucose-porin copy identifiers, the PQQ-dependent dehydrogenase and the $bo_3$ respiratory route. At eleven, CYTBDpp is additionally witnessed. Reference-bound refutations exclude every remaining candidate at those ceilings. The GLCDpp-unavailable family is proved empty at both ceilings. Thus the enzyme is necessary under these particular task, candidate and reaction-budget conditions; this is not a gene-essentiality experiment.

At ceilings fifteen and sixteen, native participation remains bounded by 52–148 and 57–148 reactions, respectively. The corresponding GLCDpp-unavailable bounds are 16 and 24–146. Larger GLCDpp-available proofs and the GLCDpp-unavailable ceiling-sixteen proof exceed their checker deadlines. Their exact solver agreement is retained but supplies no promoted exclusion. 5 of the eight targets close after the proof-only extension, including the two empty families. Every successful query adds an unseen participant directly; no support-exclusion cuts or exhaustive network inventory are used.

At common ceiling fifteen, the set-difference enclosure identifies at least 36 native participants excluded by the GLCDpp-unavailable policy, with an upper bound of 132 on the full loss set. This inference uses GLCDpp-available witnessed membership and the GLCDpp-unavailable outer set, and remains valid while the GLCDpp-available union is open. It does not require subtracting incomplete witnessed unions. In the unavailable arm, EDD and EDA are excluded at ceiling fifteen and occur together in a fully checked sixteen-reaction witness. Monotonicity therefore proves their minimum participation ceiling is sixteen, even though the task minimum remains in its open bracket. This is an absolute reaction-cost threshold, not a resolved near-minimum allowance. Lost membership is conditional on the fixed reaction budget: it may reflect the cost of replacing the compact respiratory route and of adding side routes or circulations, rather than a loss of physiological capacity.

Both substrate-free ATP controls have matching exact UNSAT decisions and externally checked refutations. They retain every base row and the ATP demand, close exchange uptake except water and protons, and impose no activity floor. These controls rule out ATP generation under that specified substrate-free policy; they do not establish strict looplessness of every productive witness.

This round records 172 native API and external-check invocations, including 79 setup calls and unsuccessful exports, references and proofs. Standard-library reanalysis checks 48 exact solver points and 116 exported SMT queries; repeated points and controls are not biological observations. All ledgers close and frozen sources remain unchanged. Native API calls exceed the requested 30 s limit in 1 cases; complete elapsed times and proof sizes are retained. Proof checking is a substantial separate cost, so this study is not a matched performance claim about the two encodings. The first encoding, its open brackets and the earlier two review archives are preserved unchanged.

#### 10.11 Matched exact reasoning comparison

The additional campaign completed 36 target-method runs, including sixteen matched core runs. Brave reasoning supplied proof-qualified closure in 2 of 8 targets and expansion in 0 of 8 (Fig 7d of the main article). Both closures were the core FBA ceiling-37 union of 71 participants, one per computational seed. At ceiling 34, both methods witnessed 35 participants but retained an outer set of 75. At ceiling 37 expansion ended with 56–75 and 63–75 bounds. Every matched TFA target remained 0–75 under the original deadlines; zero inner membership reported failure to obtain an accepted point, not model infeasibility. Discovery proposals were not promoted without the independent negative gate.

Across eight runs, expansion spent 120.2 s in discovery and 190.4 s in qualification, whereas brave reasoning spent 208.5 and 186.8 s. These descriptive totals include construction, process and audit costs and retain all censored runs. Closure and runtime rankings differed. Neither the direct-union principle nor a universal speed advantage is established as a CENSUS innovation.

The separately declared Boolean-counter phase closed the FBA ceiling-34 union at 35 participants. At ceiling 37, FRD7, FUM, SUCDi and PFK each had exact FBA witnesses. The thermodynamic queries certified FRD7 and SUCDi exclusions: Z3 and cvc5 reported infeasibility for the same saved query, and Ethos accepted each cvc5 proof. FUM (infeasible in Z3 only; cvc5 reached its limit) and PFK (both solvers reached their limits) remained unresolved by these queries. A later exact 36-reaction solution at the same size limit uses PFK (Section 2.3); FUM remains unresolved (Section 6.3). The zero-flux preprocessing before these queries derived no new zero, because its 56 zeros are fixed by the bounds themselves and no parameter value changed. These queries are therefore the frozen-family questions of the controlled benchmark at $C = 37$, and the two exclusions are included in its bounds (Table N). They do not apply to the sensitivity family or to $C = 39$. A base-only TFA point also passed a fresh counted-universe audit with 38 reactions at floor $10^{-6}$. Thus the exact TFA family was feasible, while existence at the tested smaller ceilings remained unresolved. A checked refutation rejected the rounded auxiliary binary state of the earlier numerical 34-reaction record. It excluded only that conditioned state, without ruling out a different state at the same ceiling. Focused results did not replace the original matched-run outcomes or establish an exact core minimum.

#### 10.12 Task transfer and larger counted pools

The 1,201-candidate and unrestricted 2,373-reaction ATP arms had full-row rational witnesses at ceilings 10/15. The 595-candidate lysine arm first reconstructed the recorded 39-reaction support exactly, then supplied a 38-reaction point in the focused ceiling-38 query. This point also passed the unrestricted lysine family’s full audit, providing a feasible upper bound of 38 there. The artificial lysine demand was excluded from counting and maintenance remained enforced. No additional minimum lower bound qualified, so neither lysine witness was described as optimal. Compatible task points were pooled only after an exact family audit; every broader-pool union remained open. This extended positive evidence beyond the original ATP family without transferring its candidate exclusions to a larger reaction pool.

#### 10.13 A participation threshold robust to loopless and thermodynamic restrictions

Exact projection checks matched 2,712 physical variables, 1,877 parent FBA rows and 2,373 counted identities in each ATP child family. With GLCDpp unavailable, at ceiling 15, full child-model witnesses covered all sixteen parent participants. The parent residual refutation excluded every other admissible reaction. Consequently the union was exactly sixteen under FBA at floor $10^{-6}$, and under loopless and TFA policies at both $10^{-7}$ and $10^{-6}$ (Fig 4 of the main article). Neither EDD nor EDA participated at ceiling 15; their exact extended sixteen-reaction witness established first participation at 16 under both added policies. At this stage the GLCDpp-unavailable minimum was bracketed by 14–15 and its ceiling-16 union was open; both were settled later (minimum 15, union 24).

The native loopless family retained the minimum of ten and the closed eleven-participant ceiling-10 union at both floors. Both selected native ten-reaction FBA flux vectors failed their conditioned TFA extension queries with checked refutations. These rejections did not establish that the entire native TFA ceiling-10 family was empty. GLCDpp-unavailable TFA positives lifted to the GLCDpp-available family after a fresh audit, supplying feasible fifteen-reaction networks. The earlier FBA loss bound of at least 36 participants was not promoted unchanged into the added model policies. The biochemical conclusion remained a declared reaction-availability sensitivity, without a gene-knockout or physiological prediction.

#### 10.14 Evidence and cost accounting

The new setup, campaign, counter qualification and focused phases used 404 reserved operations: 362 actual solver API calls, 28 external checks and 14 attempts that stopped before the native API. All persistent ledgers closed. Standard-library reanalysis checked 313 actual SMT exports and 196 retained exact points, replayed every conditioning and family projection, and verified all promoted negative records. The 5 focused conditioned negatives were kept separate from 3 unconditioned ones. The 338 selected solver-free tests passed. Failed setup controls and hard deadline terminations remained archived. Exactness and external refutation checking retained their declared binary-rational and CPC-calculus scope.

### 11 Figure atlas

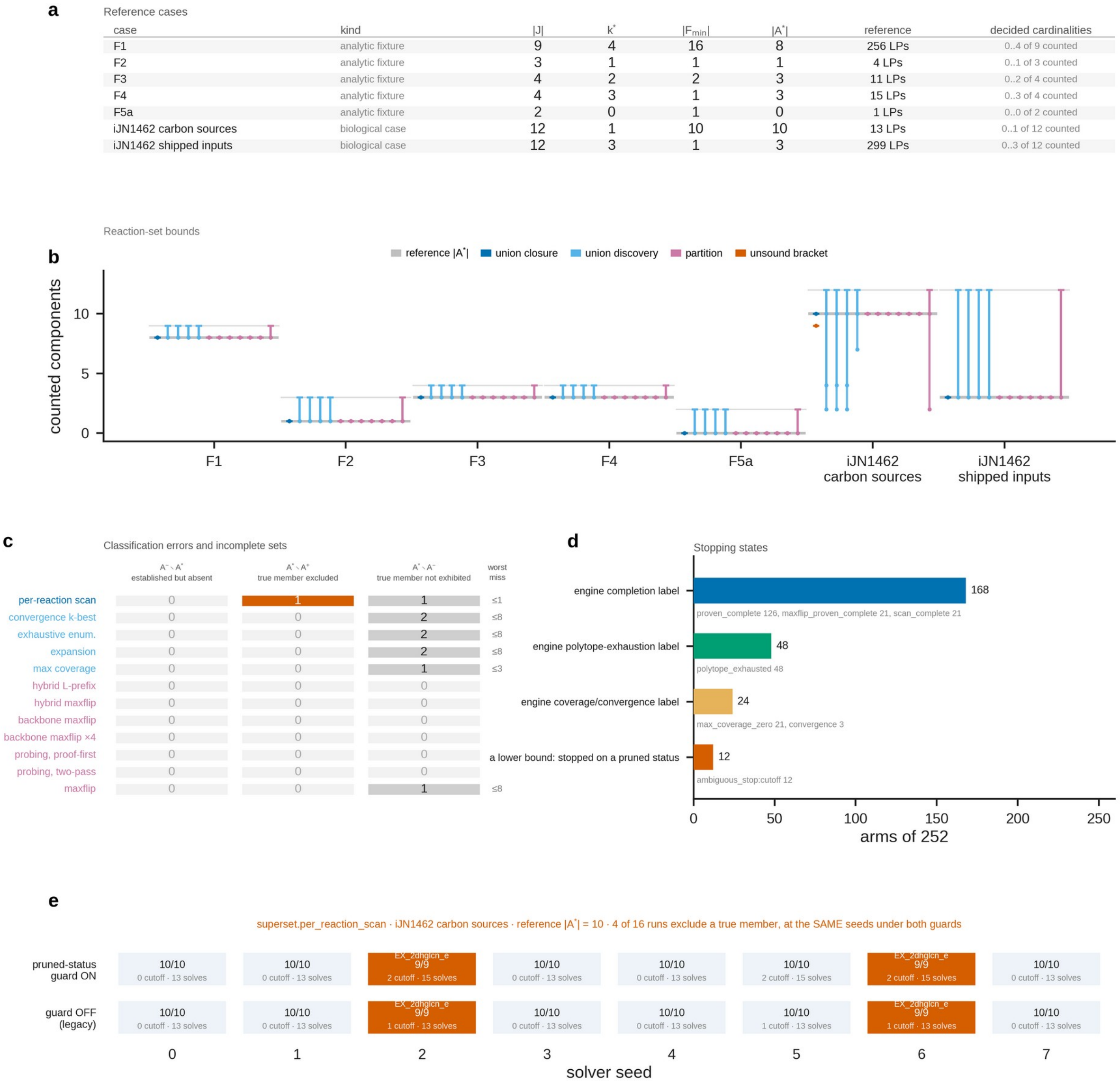

**a** Reference cases

| case | kind | $\|J\|$ | $k^*$ | $\|F_{min}\|$ | $\|A^*\|$ | reference | decided cardinalities |
|---|---|---|---|---|---|---|---|
| F1 | analytic fixture | 9 | 4 | 16 | 8 | 256 LPs | 0..4 of 9 counted |
| F2 | analytic fixture | 3 | 1 | 1 | 1 | 4 LPs | 0..1 of 3 counted |
| F3 | analytic fixture | 4 | 2 | 2 | 3 | 11 LPs | 0..2 of 4 counted |
| F4 | analytic fixture | 4 | 3 | 1 | 3 | 15 LPs | 0..3 of 4 counted |
| F5a | analytic fixture | 2 | 0 | 1 | 0 | 1 LPs | 0..0 of 2 counted |
| iJN1462 carbon sources | biological case | 12 | 1 | 10 | 10 | 13 LPs | 0..1 of 12 counted |
| iJN1462 shipped inputs | biological case | 12 | 3 | 1 | 3 | 299 LPs | 0..3 of 12 counted |



**c** Classification errors and incomplete sets

| | $A^- \setminus A^*$ established but absent | $A^* \setminus A^+$ true member excluded | $A^* \setminus A^-$ true member not exhibited | worst miss |
|---|---|---|---|---|
| per-reaction scan | 0 | 1 | 1 | ≤1 |
| convergence k-best | 0 | 0 | 2 | ≤8 |
| exhaustive enum. | 0 | 0 | 2 | ≤8 |
| expansion | 0 | 0 | 2 | ≤8 |
| max coverage | 0 | 0 | 1 | ≤3 |
| hybrid L-prefix | 0 | 0 | 0 | |
| hybrid maxflip | 0 | 0 | 0 | |
| backbone maxflip | 0 | 0 | 0 | |
| backbone maxflip ×4 | 0 | 0 | 0 | |
| probing, proof-first | 0 | 0 | 0 | |
| probing, two-pass | 0 | 0 | 0 | |
| maxflip | 0 | 0 | 1 | ≤8 |



**e** superset.per_reaction_scan · iJN1462 carbon sources · reference $|A^*| = 10$ · 4 of 16 runs exclude a true member, at the SAME seeds under both guards

| solver seed | 0 | 1 | 2 | 3 | 4 | 5 | 6 | 7 |
|---|---|---|---|---|---|---|---|---|
| pruned-status guard ON | 10/10<br>0 cutoff · 13 solves | 10/10<br>0 cutoff · 13 solves | EX_2dhglcn_e<br>9/9<br>2 cutoff · 15 solves | 10/10<br>0 cutoff · 13 solves | 10/10<br>0 cutoff · 13 solves | 10/10<br>2 cutoff · 15 solves | EX_2dhglcn_e<br>9/9<br>2 cutoff · 15 solves | 10/10<br>0 cutoff · 13 solves |
| guard OFF (legacy) | 10/10<br>0 cutoff · 13 solves | 10/10<br>0 cutoff · 13 solves | EX_2dhglcn_e<br>9/9<br>1 cutoff · 13 solves | 10/10<br>0 cutoff · 13 solves | 10/10<br>0 cutoff · 13 solves | 10/10<br>1 cutoff · 13 solves | EX_2dhglcn_e<br>9/9<br>1 cutoff · 13 solves | 10/10<br>0 cutoff · 13 solves |

**Fig A. Exact references expose classification errors and incomplete coverage.**

**a**, The case inventory separates analytical and restricted biological references. Every subset up to the minimum size was decided for each reference. **b**, Witnessed and possible participation sets are compared with the exhaustible reference. Dots indicate $|A^-|$, bars $|A^+|$ and thin grey lines the counted reaction set $|J|$; coincident bounds at the reference indicate an exact set. **c**, False establishment, false exclusion and an unclosed bracket are counted separately. An unclosed bracket denotes incompleteness rather than a classification error. **d**, Recorded stopping states distinguish proof from a computational limit. None of the 252 runs establishes complete enumeration of all alternative subnetworks. **e**, Seed dependence exposes the restricted-carbon false exclusion. The common-profile replay contains 252 arms across seeds 0–2. No false establishment was recorded, but one strategy excluded a reference member. Agreement on qualifying cases therefore does not establish universal strategy soundness.

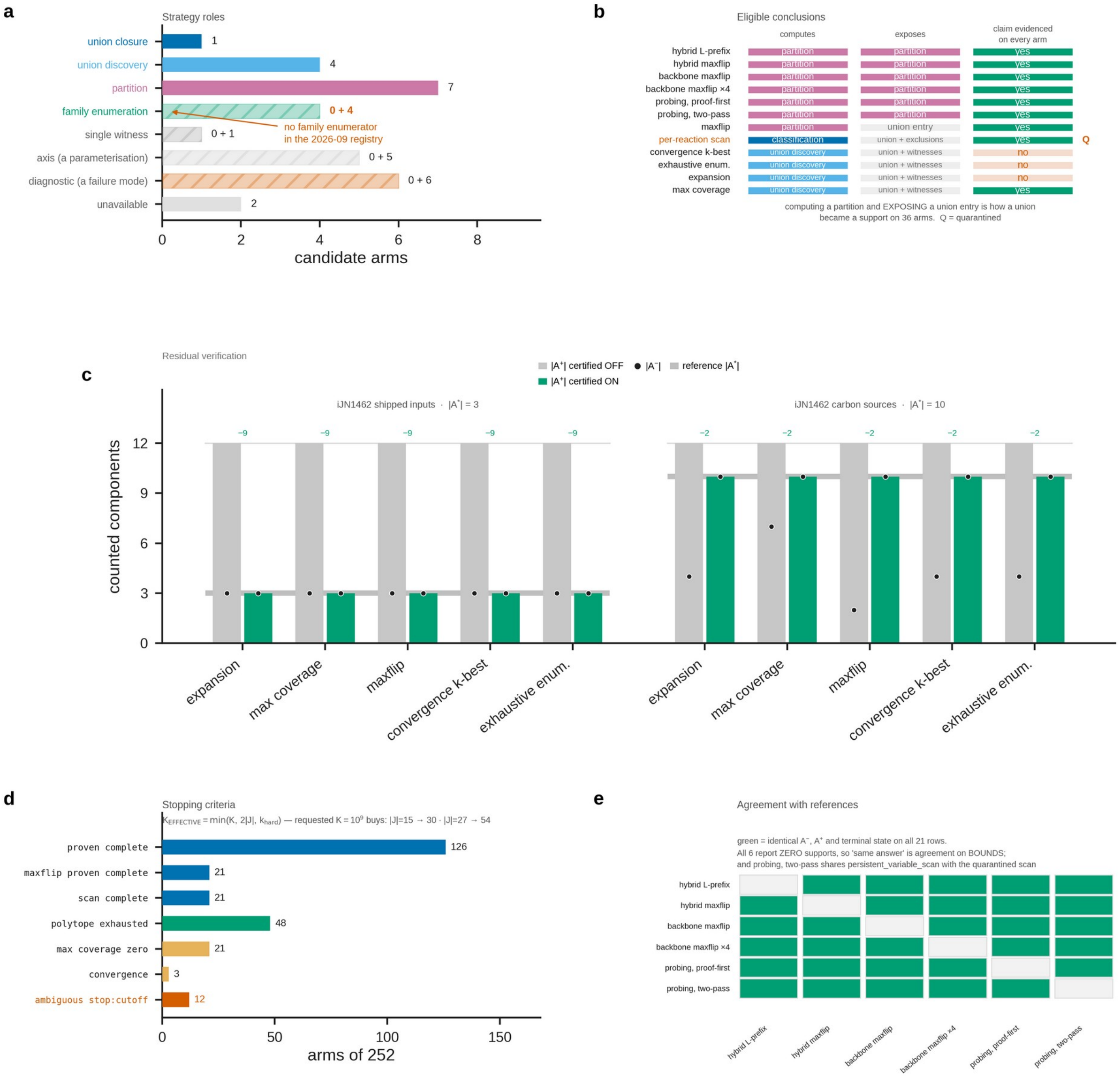



**Fig B. Coverage depends on the pipeline and certification pass.**

**a**, Strategies grouped by their evidentiary role; hatching identifies strategies added after the September registry. **b**, Eligibility for reaction or family claims. **c**, Paired runs with the residual certification pass disabled and enabled on the same restricted biological cases. Bars indicate $|A^+|$ and dots $|A^-|$; the pass reduces the outer set from $J$ to the reference union on all ten paired cases. **d**, Reported convergence criteria. **e**, Agreement of reaction bounds with the references. On the two 12-reaction biological cases, all five superset strategies recover the exact participation union when the pass is enabled. This result concerns the union and does not make every strategy a complete family enumerator. Comparisons use recorded single-threaded, fixed-seed runs; no replicate uncertainty is implied.

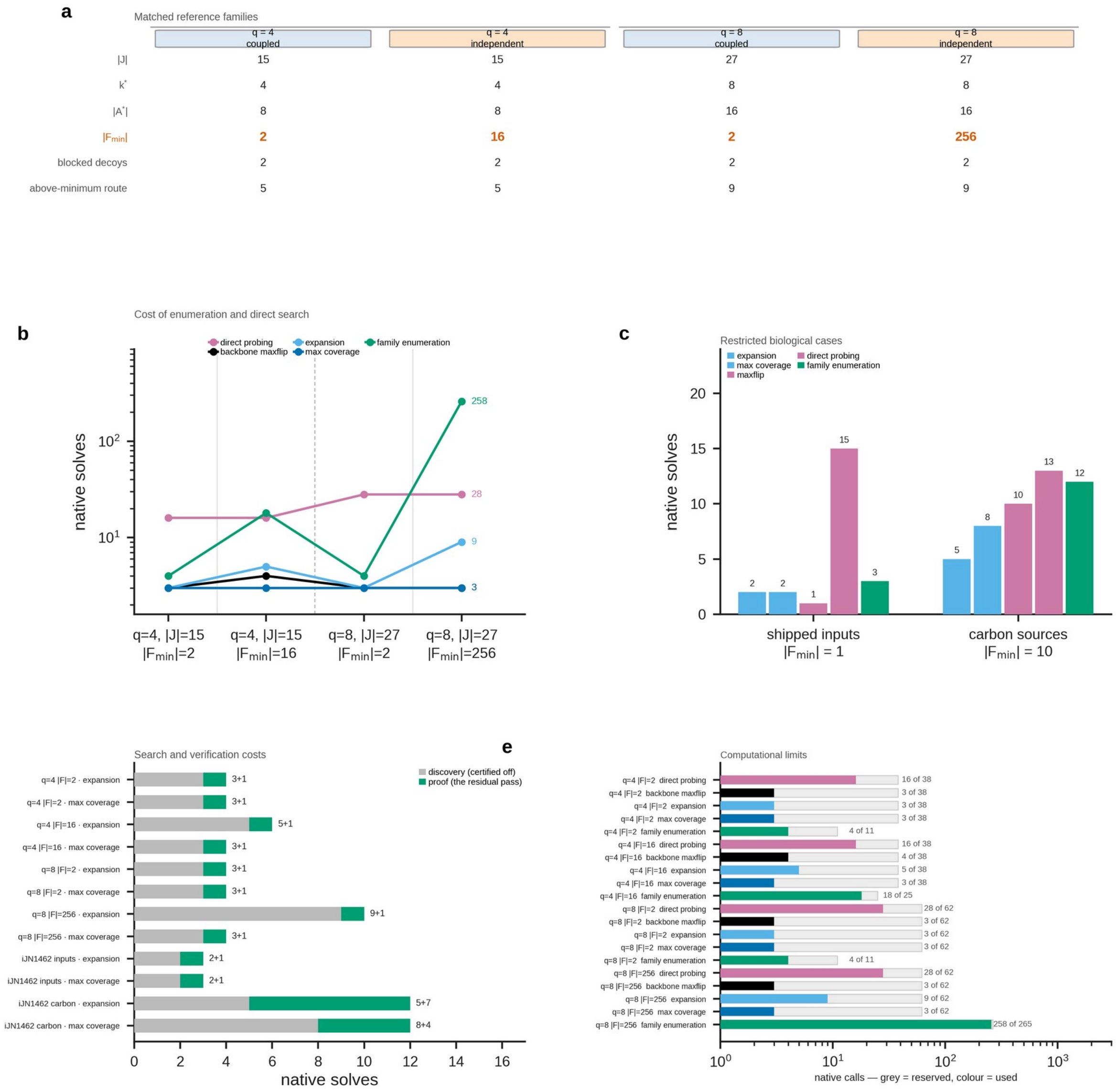


**Fig C. The requested object determines which computation is paid for.**

**a**, Matched analytical cases hold the counted pool, minimum cardinality and participation union fixed while changing the number of networks. **b**, Native solve counts across these matched families. **c**, Costs on the two restricted biological cases. **d**, Additional cost of the residual certification pass. **e**, The distinction between discovery budgets and proof requirements. Limits were $2|J|+8$ for seeders and $|F_{min}|+9$ for enumeration; no run reached its limit. Complete family enumeration scales with the constructed family size in these controls; union discovery need not. These exact controls calibrate the computational object, not a genome-wide timing law.

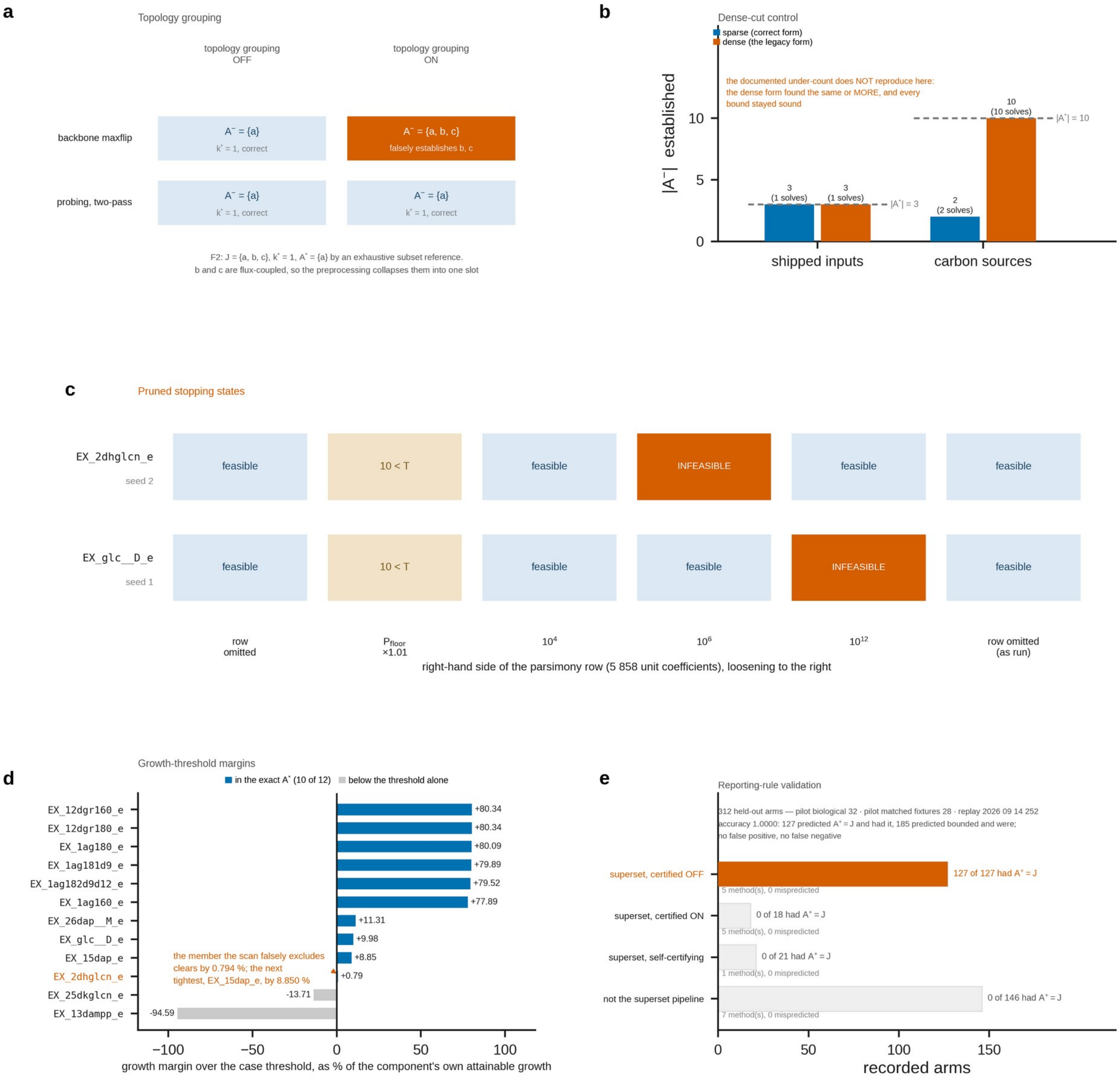


**Fig D. Diagnostics separate demonstrated defects from unsupported explanations.**

**a**, Topology grouping changes the counted family on the affected analytical arm. **b**, The dense-cut warning did not reproduce as an unsound result on these biological cases. **c**, Pruned stopping states cannot establish exhaustion without an eligible proof re-solve. Relaxing an upper bound cannot remove feasible solutions; the contradictory stopping states identify a numerical or execution defect. **d**, Threshold margins are inspected separately from solver statuses. **e**, A rule derived from pipeline structure predicts the reporting state on 312 recorded arms. The outer set remains $A^+ = J$ for superset pipelines with the certification pass disabled and without individual reaction tests. This reporting rule does not predict runtime; diagnostic findings apply to the named instances and configurations.

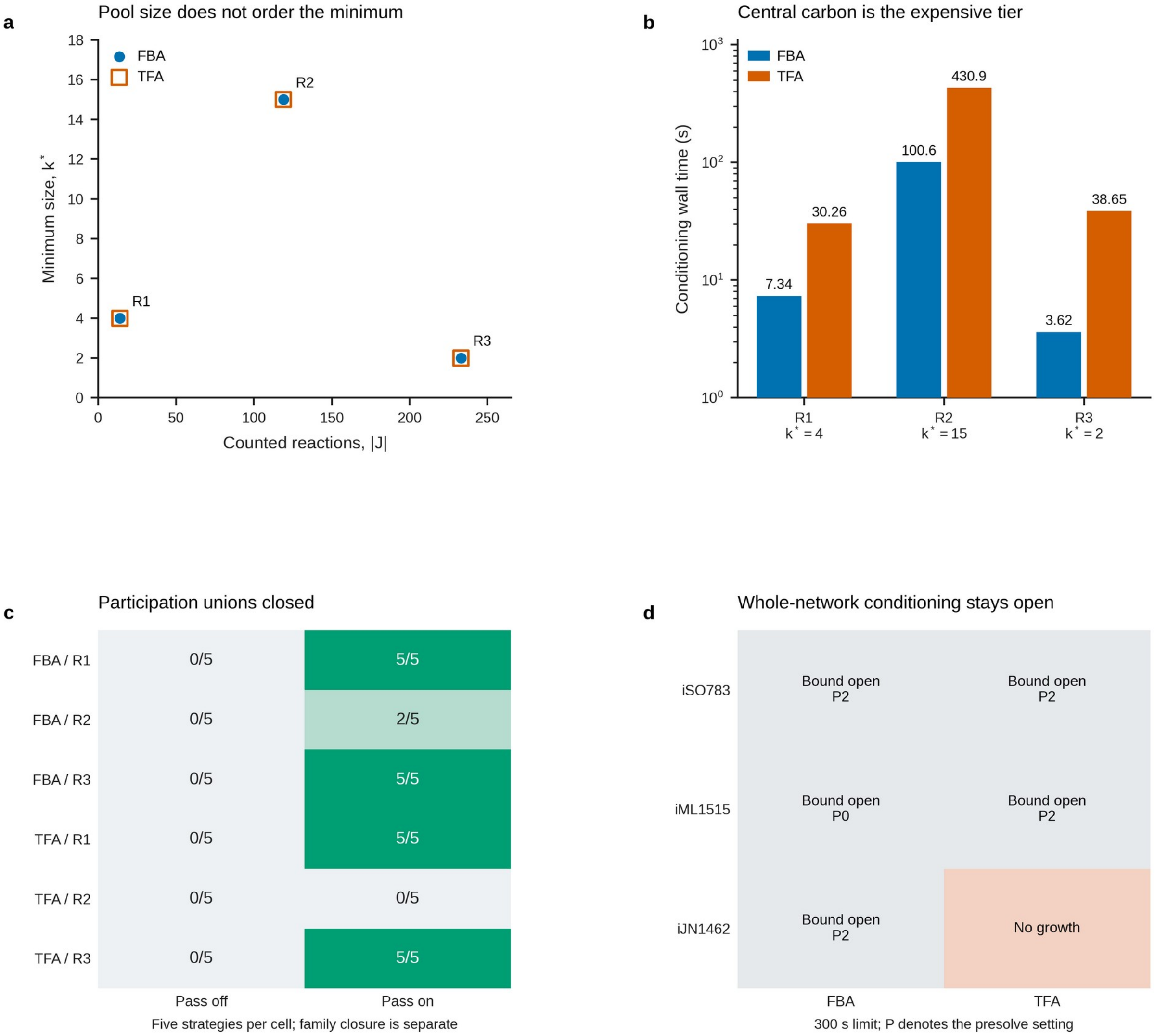


**Fig E. A larger counted pool need not be harder to condition or classify.**

**a**, iML1515 tiers R1 (citric acid cycle), R2 (central carbon) and R3 (alternate carbon) contain 14, 119 and 233 counted reactions; both FBA and TFA certify minima of 4, 15 and 2. **b**, Conditioning wall time includes the cardinality and subsequent conditioning solves; the vertical axis is logarithmic. **c**, Number of closed participation unions among five strategies, with the certification pass off or on. All 60 cells are represented; union closure is distinct from family enumeration. **d**, Whole-network conditioning at the 300 s limit. P0 and P2 denote presolve settings. The contradicted iML1515 P2 optimum is excluded and its P0 outcome is shown. iJN1462/TFA is refused for zero growth. These are fixed-seed measurements, not replicated timing estimates.

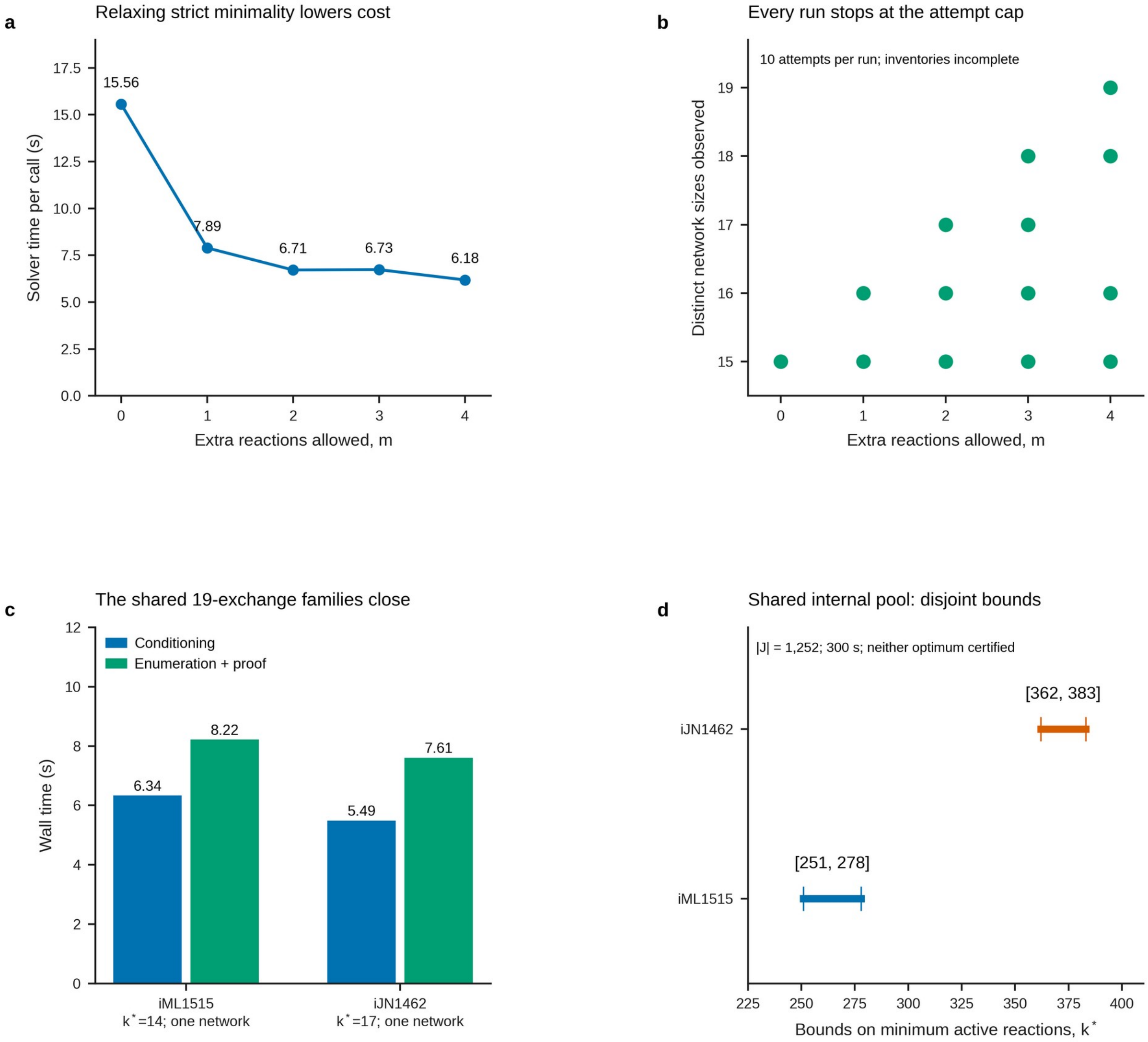


**Fig F. Near-minimal slack and organism identity test different limits.**

**a**, Solver seconds per call for iML1515/R2 at allowances $m=0,\ldots,4$, with ten attempts per run. Allowing one extra reaction lowers measured per-call cost from 15.561 to 7.893 s on this instance. **b**, Distinct observed network sizes. Every run reaches its attempt cap, so these are incomplete inventories rather than family-size estimates. **c**, Conditioning and enumeration-plus-proof wall times on the same 19 uptake exchanges in two organisms. Each family is proof-complete and contains one network. **d**, Cardinality bounds on the shared 1,252 internal reactions after 300 s: $[251,278]$ for iML1515 and $[362,383]$ for iJN1462. These are optimisation bounds, not confidence intervals. Neither internal-pool optimum is certified. All panels use presolve disabled and seed 0; timing differences are descriptive.

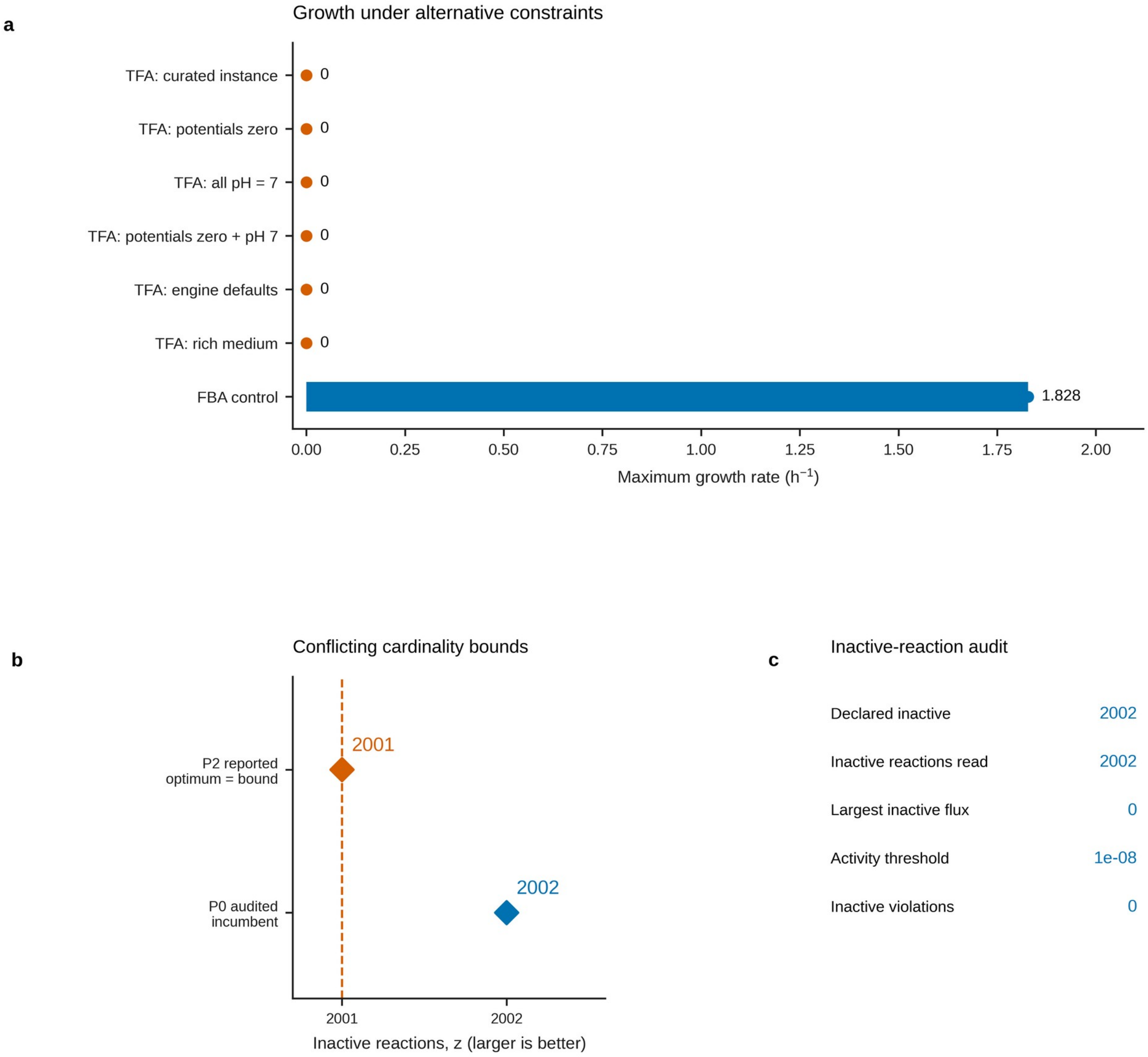


**Fig G. Feasibility and numerical soundness precede biological interpretation.**

**a**, iJN1462 has zero growth in each tested thermodynamic configuration, including zero compartment potentials, uniform pH, engine defaults and a rich medium; the FBA control grows at 1.828 $h^{-1}$. This identifies a failure of the declared thermodynamic instance, not a biological inability to grow. **b**, On iML1515’s 2,375-reaction internal pool, presolve 2 reports an optimal inactive-reaction count and bound of 2,001. An independently recounted presolve-0 incumbent reaches 2,002; the time-limited P0 master still has an upper bound of 2,078. **c**, All 2,002 declared-inactive reactions were read and have exactly zero recorded flux. This recount supports the cardinality contradiction; it does not certify the P0 optimum or constitute an exact-arithmetic feasibility proof.

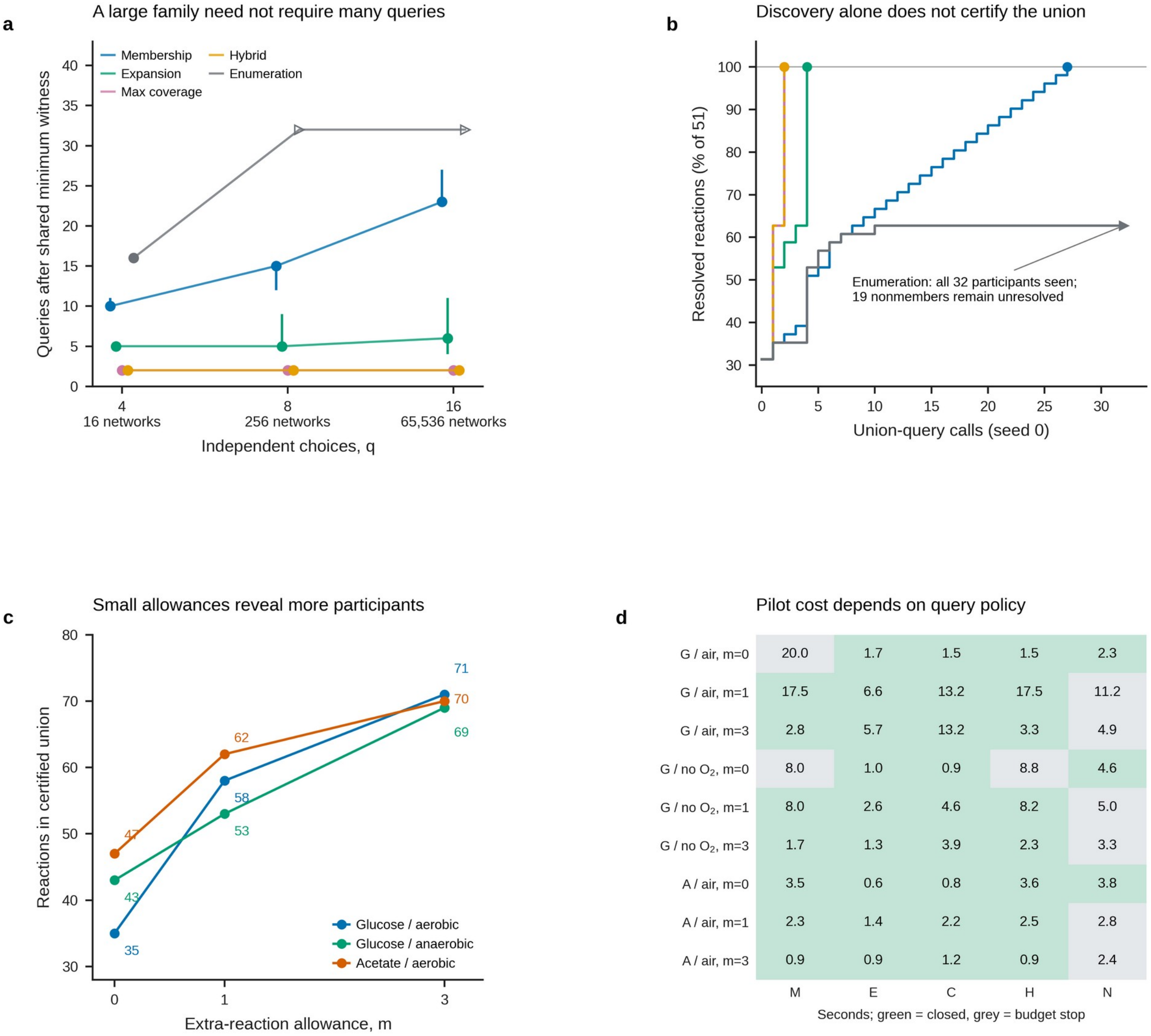


**Fig H. Direct union queries separate reaction coverage from network enumeration.**

**a**, Query calls on the independent matched controls at widths 4, 8 and 16, whose analytical family sizes are 16, 256 and 65,536. Points are medians and lines span the three seeds; right-pointing symbols denote the 32-query cap without a certified union. Shared minimum-cardinality conditioning is excluded. **b**, Resolution of the 51 counted reactions for width 16 at seed zero. Maximum coverage and the hybrid close after two additional queries. The capped enumerator witnesses every true participant but leaves 19 nonmembers unresolved. **c**, Certified reaction-union sizes in the core FBA pilot at allowances $m=0,1,3$. All methods reaching closure agree. Acetate without oxygen cannot meet the declared growth floor and is not plotted as an empty union. **d**, Query wall times in seconds, including model construction and witness auditing. M: membership; E: expansion; C: maximum coverage; H: hybrid; N: enumeration. G and A denote glucose and acetate. Green cells certify the union; grey cells remain open at the declared wall or call cap. All arms use the same initial minimum witness, a 20 s wall budget and at most 32 queries. The pilot has one seed per condition; timing differences are descriptive. These are solver-qualified FBA results under the declared activity floor, not thermodynamic or exact-arithmetic certificates.

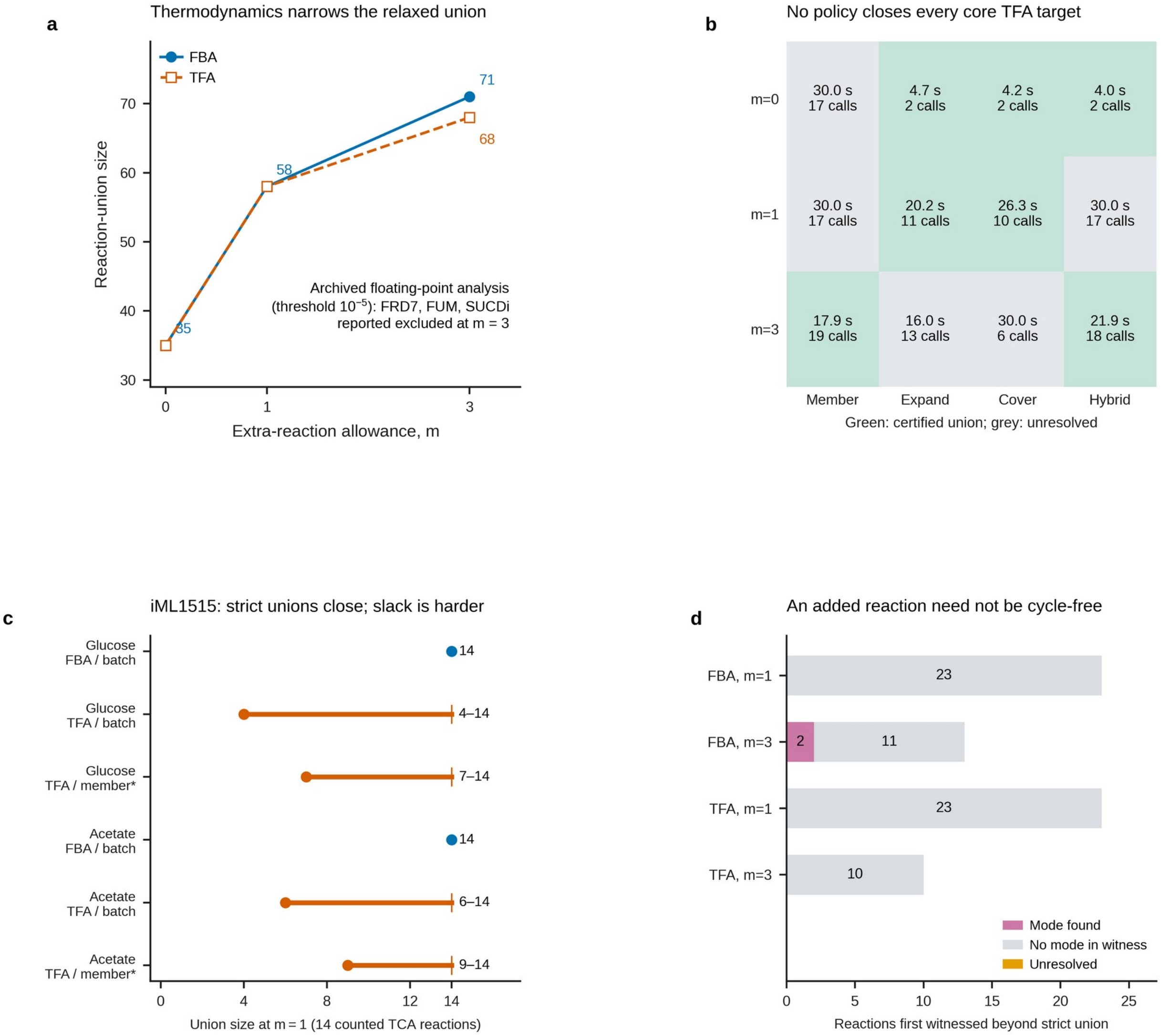


**Fig I. Direct queries transfer to frozen thermodynamic families.**

**a**, Matched core-model unions under aerobic glucose, with $k^{\star}=34$ in both arms. The archived floating-point analysis (threshold $10^{-5}$) reports FRD7, FUM and SUCDi as excluded under TFA at $m=3$. Exact queries at threshold $10^{-6}$ later certified the FRD7 and SUCDi exclusions; FUM remains unresolved (Sections 6.3 and 10.11). **b**, Core TFA query wall times and calls, excluding shared conditioning. Green cells certify the union; grey cells remain open. All policies have 30 s per target and 8 s per query. **c**, Inner–outer union-size brackets at $m=1$ for 14 counted TCA reactions in the full iML1515 background. Both arms certify a four-reaction strict union under each medium. Batch combines evidence from the two primary policies, each capped at 60 s with 15 s queries. Member* denotes the separately declared follow-up with 220 s per target and 20 s queries; timings are not compared across these budgets. Pooling all available witnesses gives final brackets $[7,14]$ and $[10,14]$ for glucose and acetate. Points denote witnessed members and right ticks include unresolved members. **d**, Core reactions first witnessed beyond the strict union, assayed for a direction-compatible internal cycle in one retained witness. A detected mode does not prove exclusive cycle dependence; a negative assay concerns only that witness’s directions. The native TFA inequalities allow zero Gibbs energy. All measurements use seed zero and one thread; the figure reports numerical certificates under the frozen constraints.

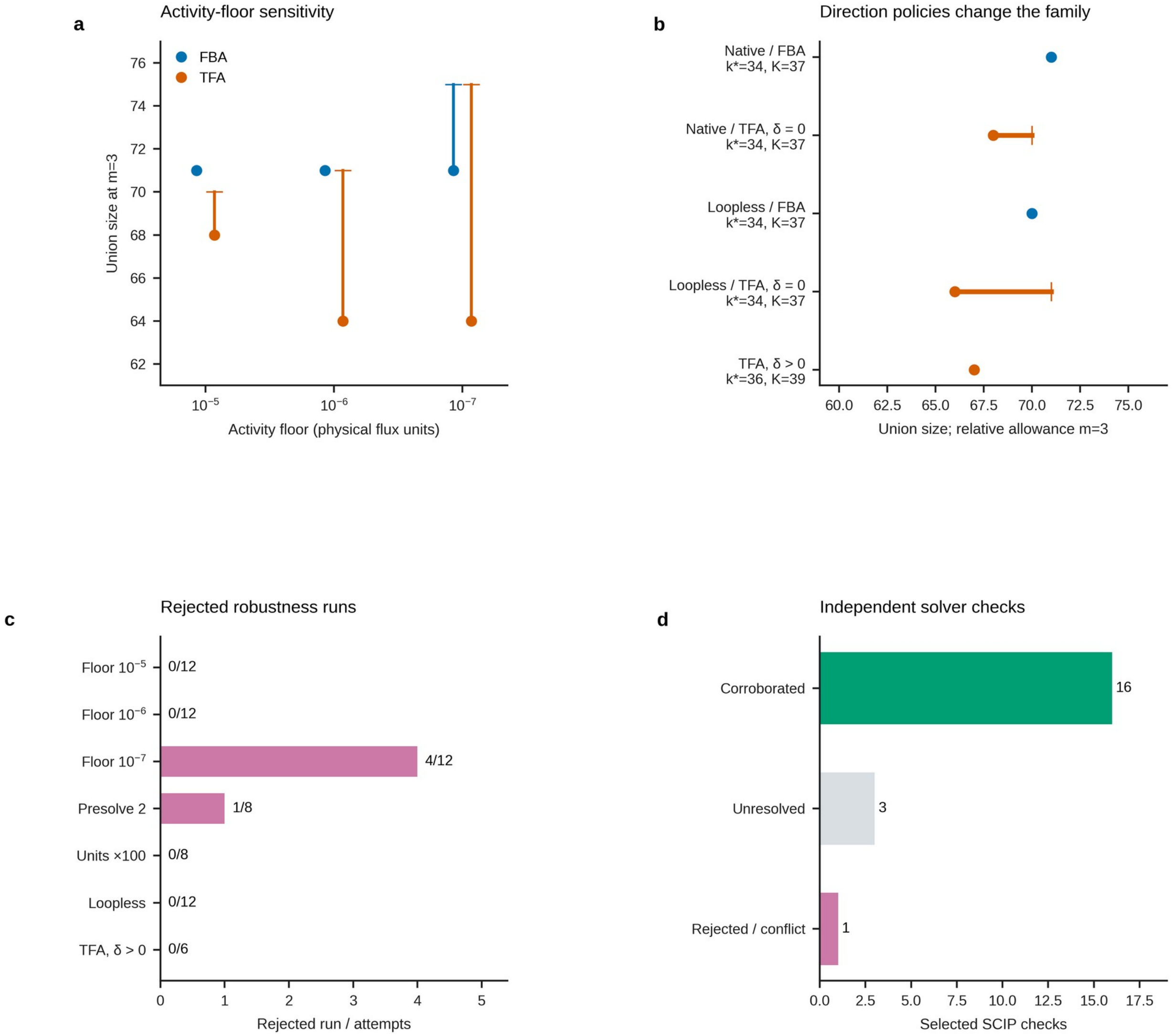


**Fig J. Participation certificates depend on the declared numerical and biochemical family.**

**a**, Glucose core union brackets at $m=3$ across activity floors. Points are witnessed sizes; ticks include unresolved reactions. **b**, Native and loopless families and TFA with a positive driving-force margin ($\delta=10^{-3}$ kJ $mol^{-1}$). Labels give each proved minimum and its own $m=3$ ceiling; different absolute ceilings must not be treated as a subset comparison. **c**, Independently rejected policy runs among all predeclared robustness attempts. Rejection covers invalid primals or contradictory membership evidence and withholds the run’s closure claim. **d**, Selected decisions independently compiled with SCIP. Unresolved or rejected checks remain visible. Robustness policies have 18 s per target and 5 s per call. Certificates use floating-point tolerances, including a 10% audit margin at the lowest activity floor.

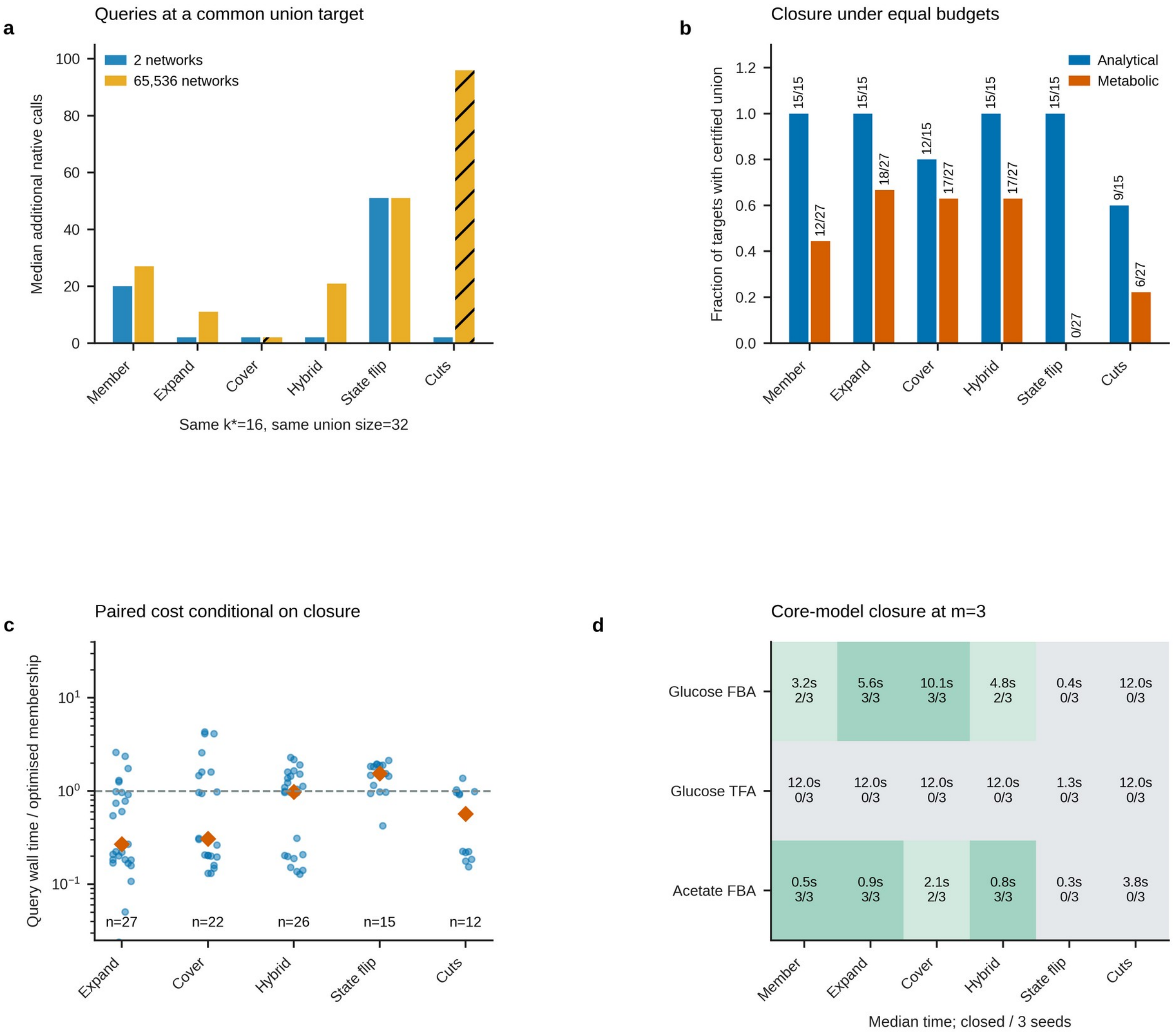


**Fig K. The benchmark compares the same participation target.**

**a**, Median query counts over three seeds in width-16 matched analytical families. Both have $k^* = 16$ and a 32-reaction union, but contain two or 65,536 minimum supports. Hatching denotes incomplete certification. **b**, Closure fractions over all analytical and metabolic targets; rejected and time-limited attempts remain in denominators. **c**, Paired query-wall-time ratios to optimised membership. Only pairs in which both policies close are shown; diamonds give medians and labels give the number of pairs. This conditional comparison must be read alongside closure rates. **d**, Median query wall times and closure counts over three seeds for core-model $m = 3$ targets. All methods share a validated initial witness, a 12 s budget, 4 s queries and at most 96 calls. Conditioning and construction costs are tabulated separately. State flip and cuts adapt published DEXOM and MiNEA principles to the common net-reaction family; these are not timings of the original packages. The final matrix uses explicit linear activity, NumericFocus=3 and IntegralityFocus=1. Earlier repeats and numerical failures are retained. Subminimum lower ceilings, introduced when the native minimum remained open, are included in panel b.

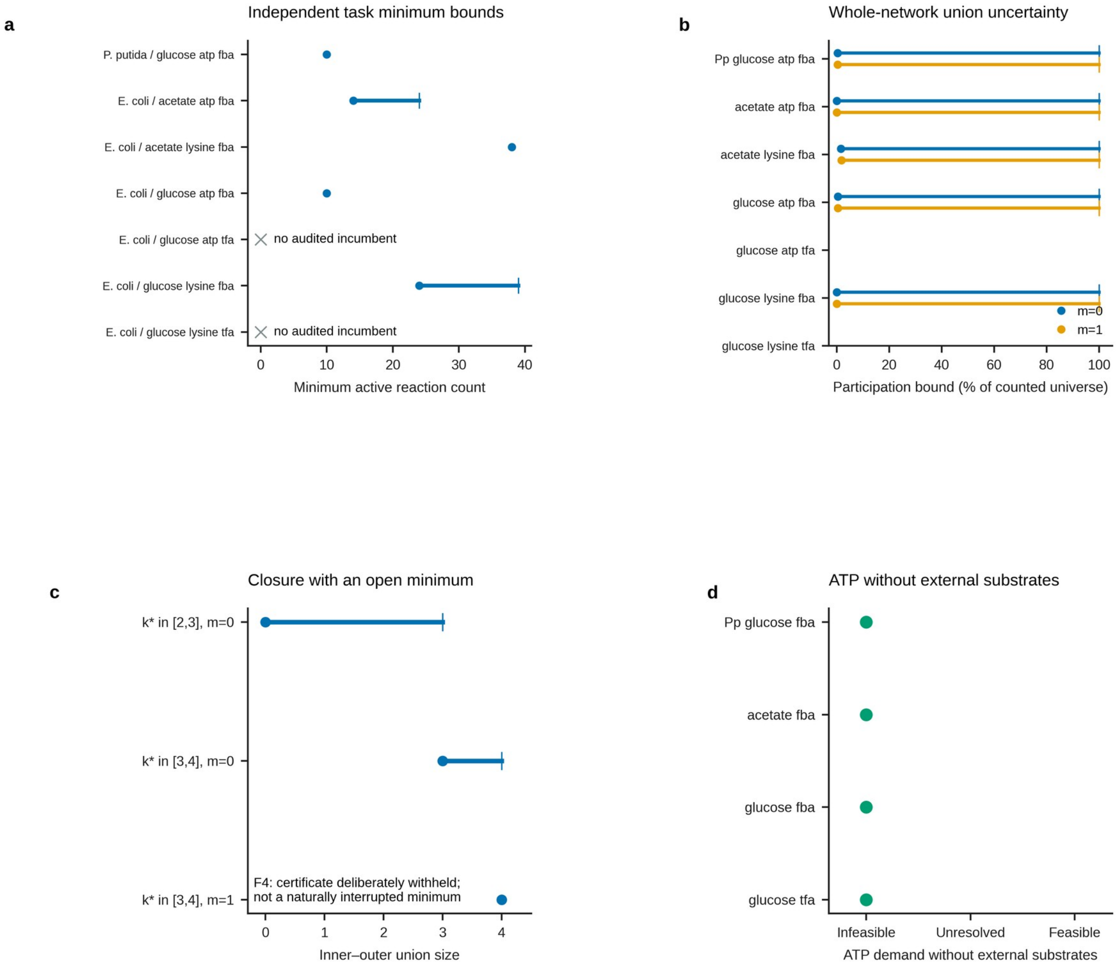


**Fig L. Task qualification reports what the computation establishes.**

**a**, Minimum-cardinality brackets for all seven predeclared nongrowing tasks. A cross marks a preparation without an audited incumbent. Shown lower bounds use the independent SCIP checks; disputed Gurobi genome lower bounds and all its genome exclusions are withheld. SCIP finds 38 reactions for acetate lysine and a glucose lysine witness with 39 reactions, refuting the Gurobi minima of 39 and 43. Full reconstructions are retained; all non-exchange, non-biomass reactions except the artificial product drain are counted. **b**, True near-minimum union bounds at $m=0,1$, normalised by the counted universe. When the minimum remains in $[L,U]$, positive evidence comes only from ceiling $L+m$ and negative evidence only from $U+m$. Missing rows indicate that conditioning supplied no audited incumbent. **c**, F4 controls with a deliberately withheld minimum certificate. The $[3,4]$, $m=1$ case can close participation while the supplied minimum bracket remains open. This is not a naturally interrupted minimum. **d**, ATP feasibility after closing all substrate uptake except water and protons, without a counted activity floor. A feasible control blocks a physiological ATP-routing claim under that model policy. Gurobi task preparations have 90 s and query policies 20 s with 5 s calls; the independent SCIP minimum checks have 45 s. These are bounded model applications, not experimentally validated metabolic or engineering predictions.

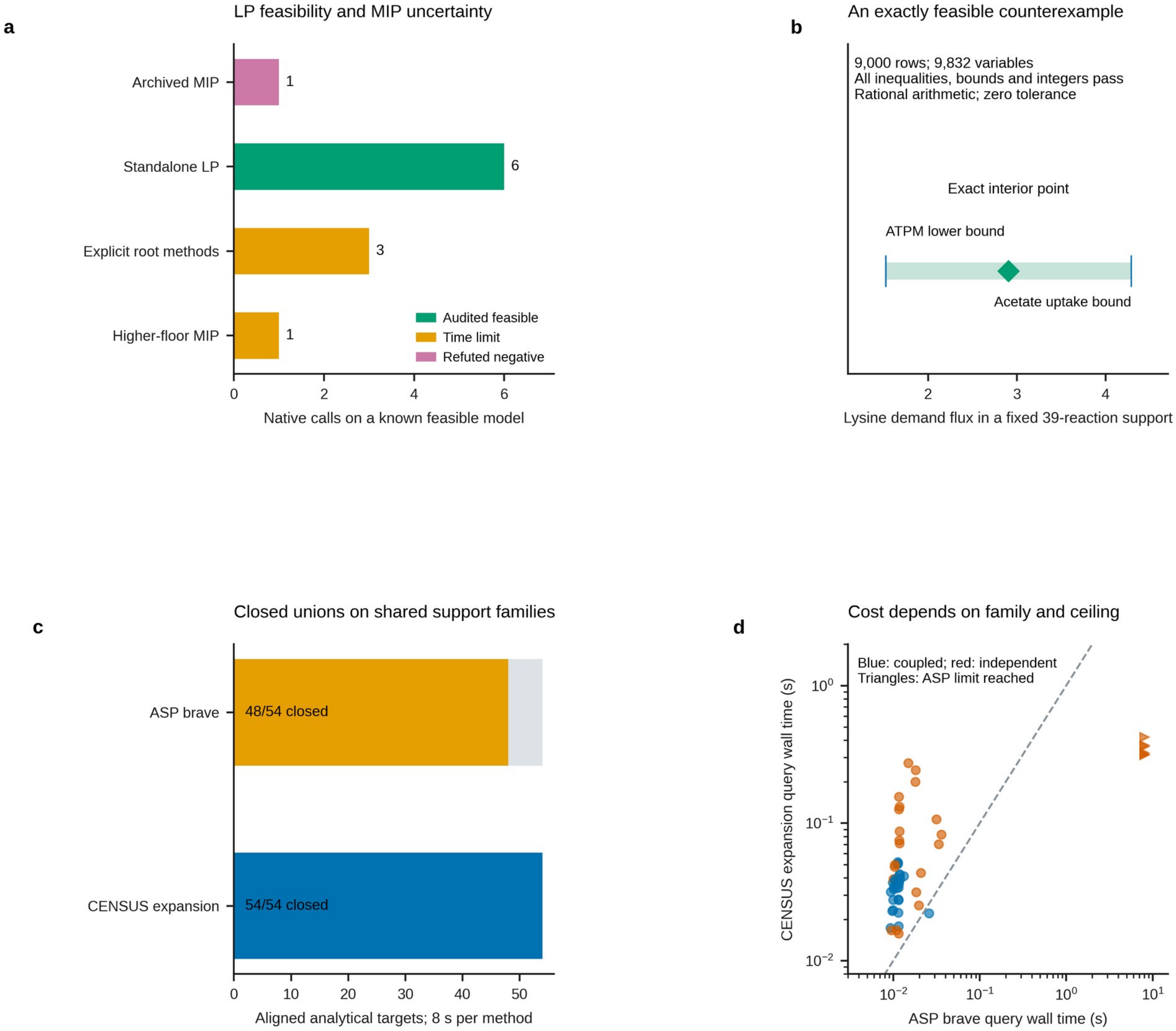


**Fig M. Numerical negatives and direct-union precedents require separate checks.**

**a**, The archived default MIP negative is refuted. Six standalone LP profiles return audited feasible points; three explicit MIP root profiles and the higher-floor cold MIP reach their limits without a point. **b**, Rational Gaussian elimination gives a feasible interval within a fixed 39-reaction acetate lysine support. Its interior point satisfies all 9,000 native rows, bounds and integer requirements for 9,832 variables, with zero tolerance, in both the original and exported model. CYTBDpp lies outside the disputed closed union. This proves feasibility of this query, not reliability of unrelated negatives. **c**, CENSUS expansion closes 54 of 54 aligned analytical targets; clingo brave reasoning closes 48. Widths 4, 8 and 16, two coupling policies, ceilings $q-1, q, q+1$ and three seeds define the targets. Every bound contains its analytical truth. **d**, Paired query wall times, including construction and auditing, under an 8 s limit. Triangles mark open ASP attempts; smaller times do not imply closure. The diagonal marks equal time. This is a comparison of the established brave-reasoning principle on identical support families, not original Meneco or Fluto package timings. The analytical minimum is shared; no exponential list is constructed.

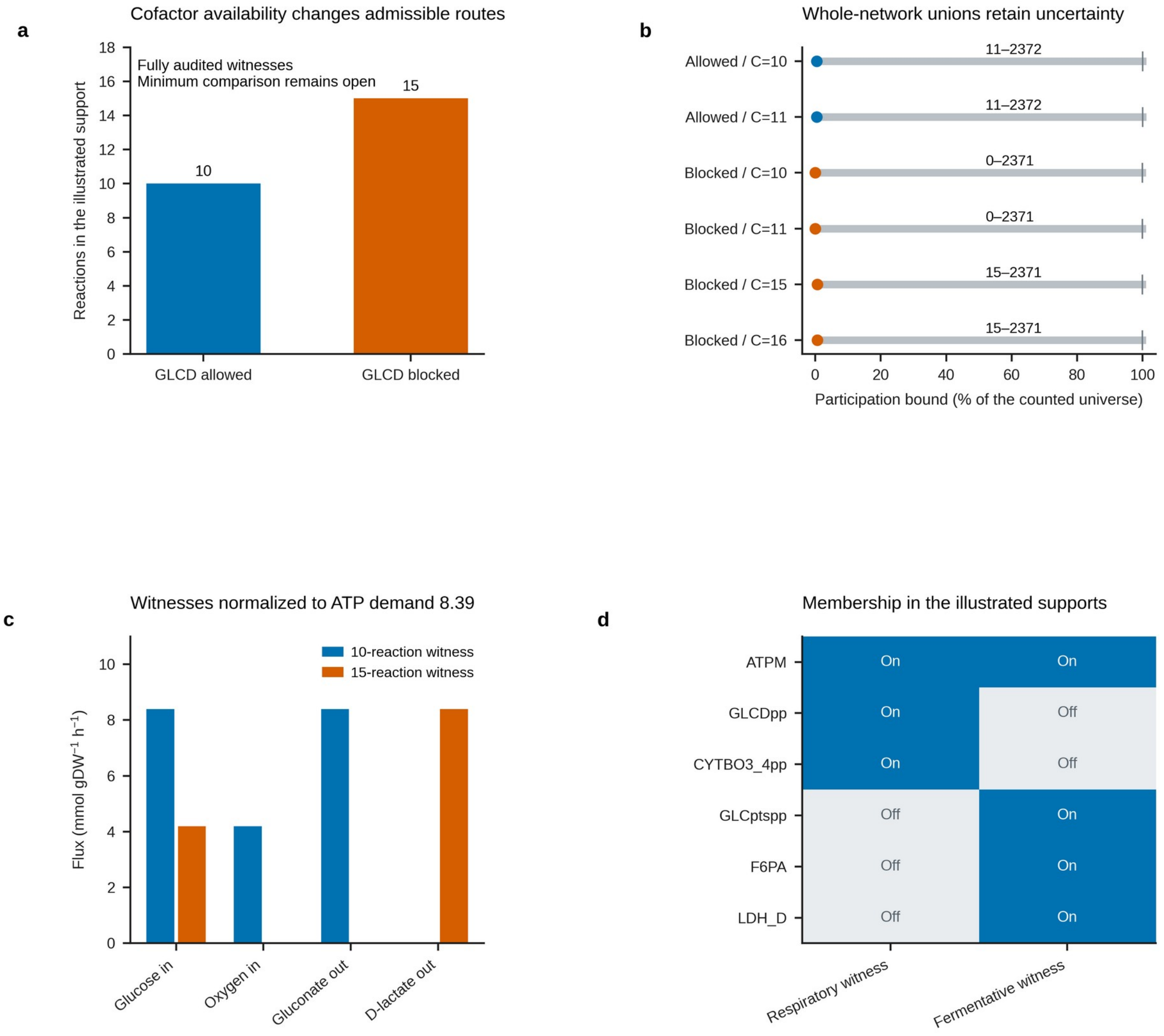


**Fig N. Cofactor-sensitive witnesses do not establish a minimum or closed union.**

**a**, Audited nongrowing iML1515 glucose ATP supports contain ten reactions with GLCDpp allowed and fifteen with GLCDpp blocked. The second count was later proved minimal within the 163-candidate pool (Section 5); in the unrestricted model it is supported only numerically. Blocking GLCDpp is a declared reaction-availability sensitivity motivated by PQQ biochemistry, not a gene knockout or new experiment. **b**, Inner and outer participation counts for six explicit absolute ceilings at $\varepsilon = 10^{-7}$; every union remains open. Zero inner counts mean no accepted point was found at that ceiling. Only literal bounds prohibiting both activity directions supply analytical exclusions. A rejected SCIP point is retained without supplying membership. **c**, Witnesses normalized and fully reaudited at the common ATP demand of 8.39. Their ATP-to-glucose ratios are one and two; these are properties of the illustrated flux vectors, not globally optimal yields. **d**, Activity in those individual witnesses; an off entry is not a union absence. The fermentative witness also lifts to the native family. At a common ceiling of fifteen, accepted witnesses establish at least 23 native participants and fifteen in the restricted family; the open unions cannot be subtracted. Independent numerical checks and biochemical curation remain necessary for a physiological claim.

**Fig O. Complete FBA unions and partial TFA unions in the primary family.**

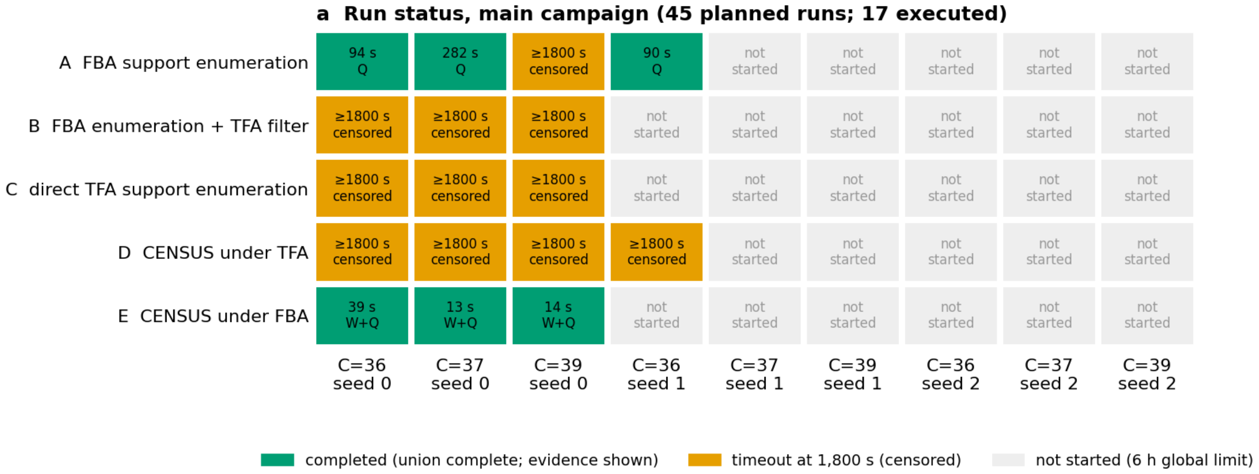



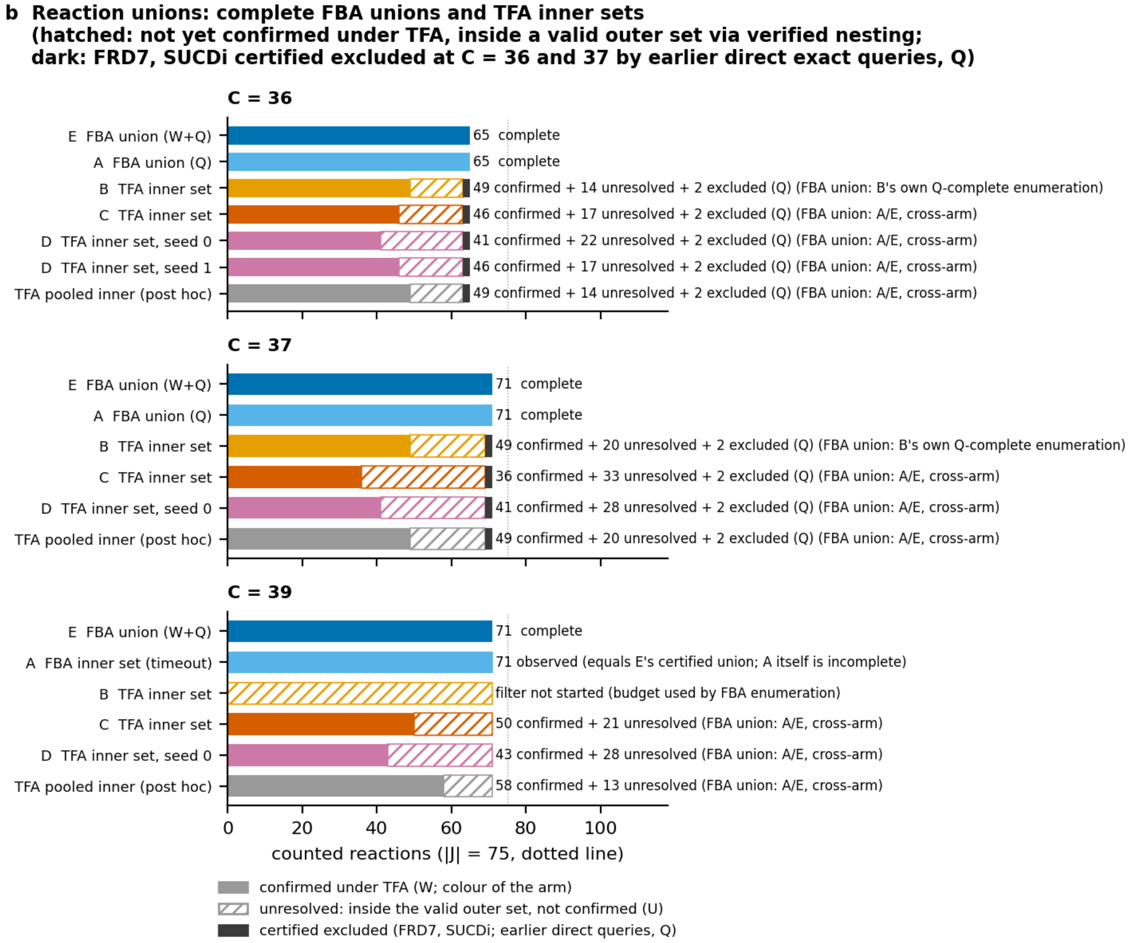



*E. coli* core model, M9 glucose, biomass flux of at least 0.05, 75 counted reactions, activity threshold $\varepsilon = 10^{-6}$ evaluated at its stored binary value; single runs ($n = 1$), 1,800 s per run, exact Z3 arithmetic. TFA, thermodynamics-based flux analysis with zero driving-force margin (TFA, $\delta = 0$). Procedures (Section 6.2): A, FBA support enumeration; B, FBA enumeration followed by the existential TFA filter; C, direct TFA support enumeration; D, CENSUS under TFA; E, CENSUS under FBA (control). a, Status of the 45 planned runs (A–E × $C \in \{36, 37, 39\}$ × seeds 0–2): 6 completed, 11 timed out (censored) and 28 not started when the 6 h limit was reached. b, Confirmed, excluded and unresolved reactions within the certified FBA bound. Bars show complete FBA unions (E, and A where complete; level Q) and inner sets of reactions confirmed under TFA ($\delta = 0$) by exactly validated witnesses (B, C, D and their post hoc pool). Hatched segments are reactions inside the valid outer set that are not yet confirmed under TFA. The valid outer set is the FBA union (for B, from its own certified FBA enumeration; for C, D and the pool, the A/E union, used across procedures through verified nesting) without the reactions certified excluded under TFA. Hatched reactions are unresolved, not excluded. The dark segments at $C = 36$ and 37 are FRD7 and SUCDi, certified excluded in this family by the earlier direct exact queries of Section 10.11, which lie outside the timed runs (Section 6.3).

**Fig O (continued).**

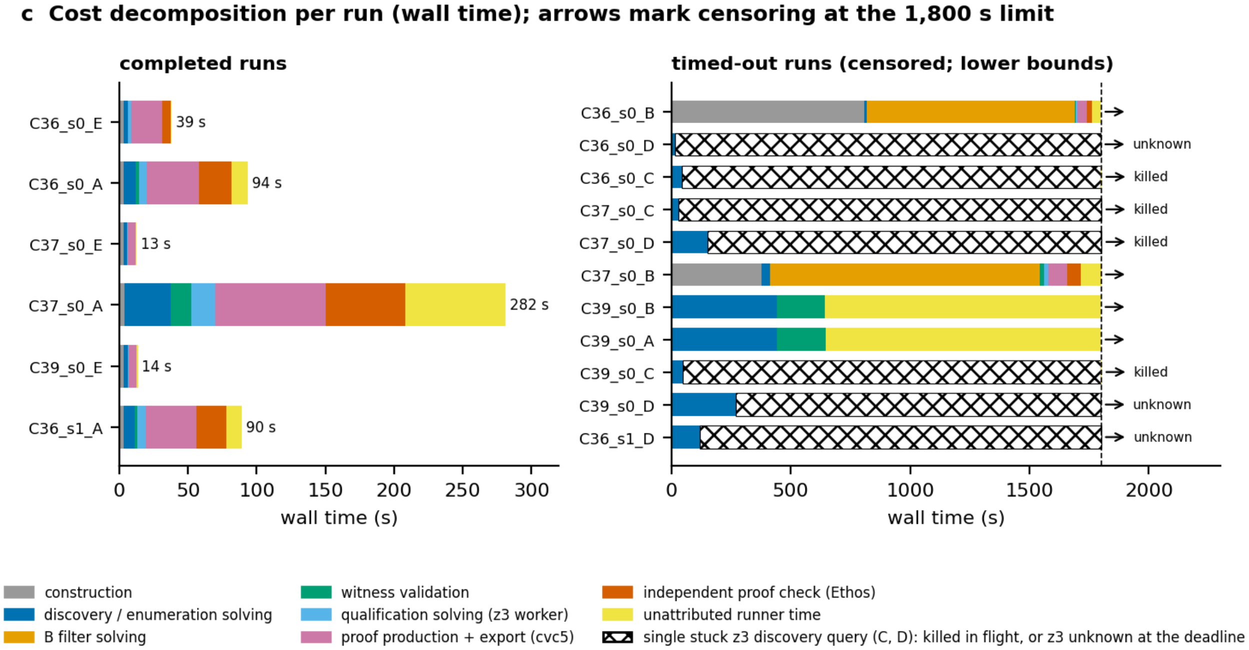


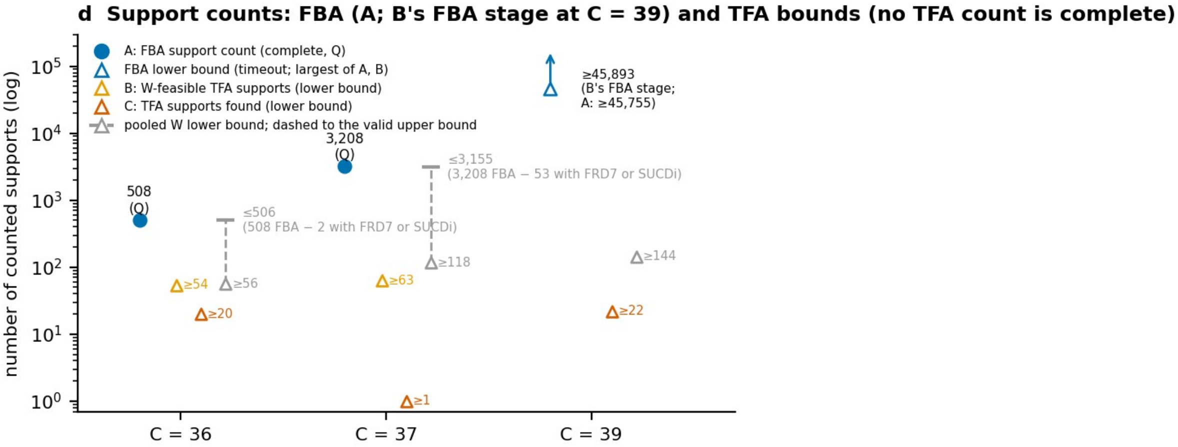


c, Wall-time decomposition per run. For C and D, the single discovery query in flight at the deadline is hatched, whether the run was stopped during it or Z3 returned unknown. Components of timed-out runs are lower bounds. d, Support counts: complete FBA counts (A, level Q), the largest FBA lower bound at $C = 39$ (at least 45,893, from the FBA stage of B), TFA lower bounds (W) and the valid TFA upper bounds at $C = 36$ and 37, which are the certified FBA counts minus the supports that contain FRD7 or SUCDi (at most 506 and 3,155); there is no TFA upper bound at $C = 39$. No TFA count, union or timing endpoint completed. No TFA witness of this family uses O2t; this is consistent with the floating-point residues of the frozen family, certifies no exclusion of O2t and concerns this representation, not physiology (Fig P; Section 6.3). Table N gives the values.

**Fig P. Thermodynamic sensitivity to the two near-zero parameters.**

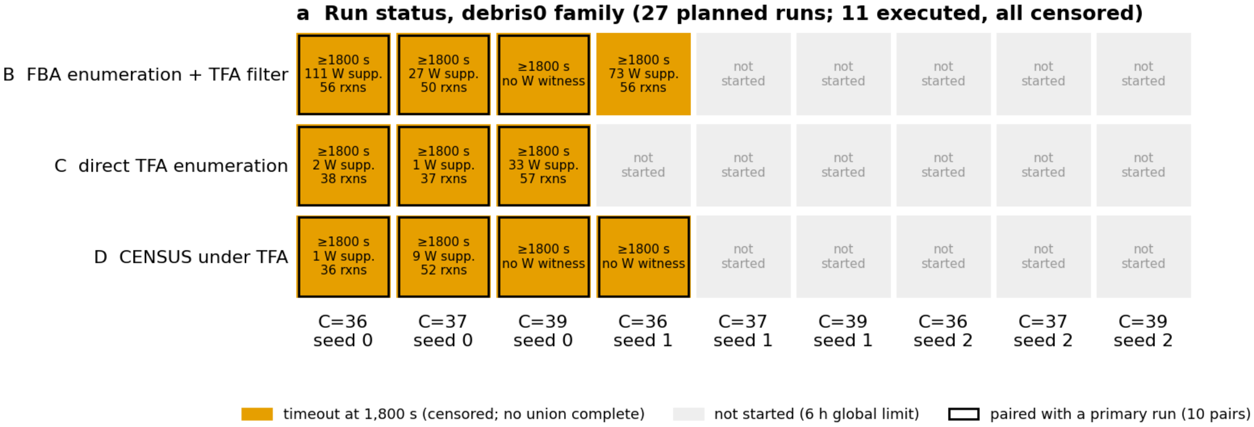

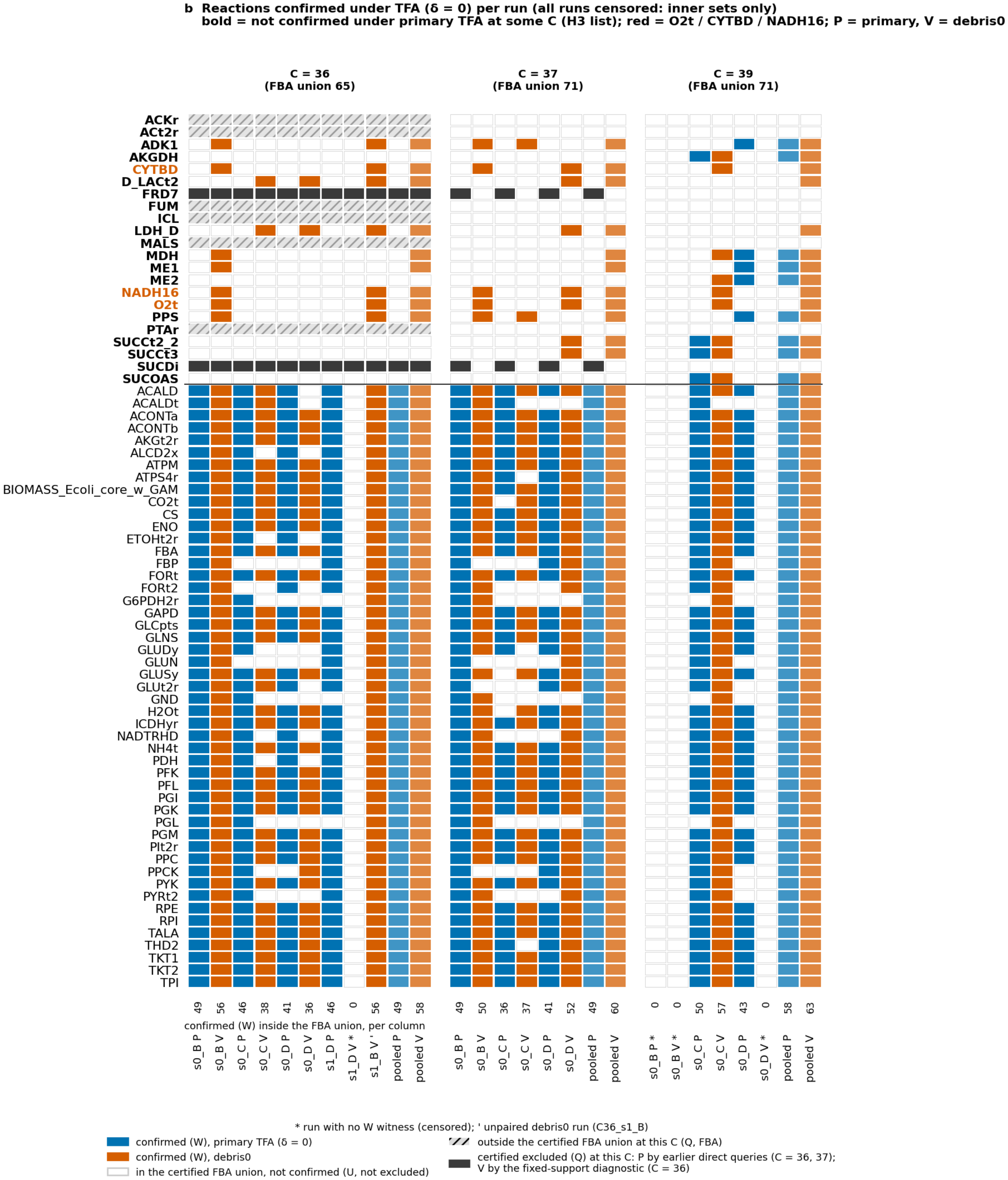


Sensitivity family core_glucose_floor_1e-06_debris0 (debris0, V), with the H2Ot and ACALDt residues set to exact zero together, compared with the frozen family (primary, P); TFA with zero driving-force margin (TFA, $\delta = 0$) in both; single runs ($n = 1$), 1,800 s per run, exact Z3 arithmetic; every sensitivity run was censored. Procedures as in Fig O. a, Status of the 27 planned runs (B, C and D × $C \in \{36, 37, 39\}$ × seeds 0–2): 11 timed out and 16 were not started when the 6 h limit was reached; cells give the confirmed supports and reactions of each run, and outlined cells have a frozen-family counterpart. b, Reactions confirmed by exactly validated witnesses in each run and in the post hoc pools, against the certified FBA union at the same $C$. Bold rows were not confirmed in the frozen family at some $C$; red labels mark O2t, CYTBD and NADH16. White cells are unresolved, not excluded; hatched cells lie outside the certified FBA union at that $C$. Dark cells are certified exclusions of FRD7 and SUCDi: in the primary-family columns at $C = 36$ and 37 by the earlier direct exact queries (Section 10.11), and in the sensitivity-family columns at $C = 36$ by the fixed-support diagnostic (Section 6.4). The two certificates differ, and neither exclusion is attributed to the residue edit.

**Fig P (continued).**

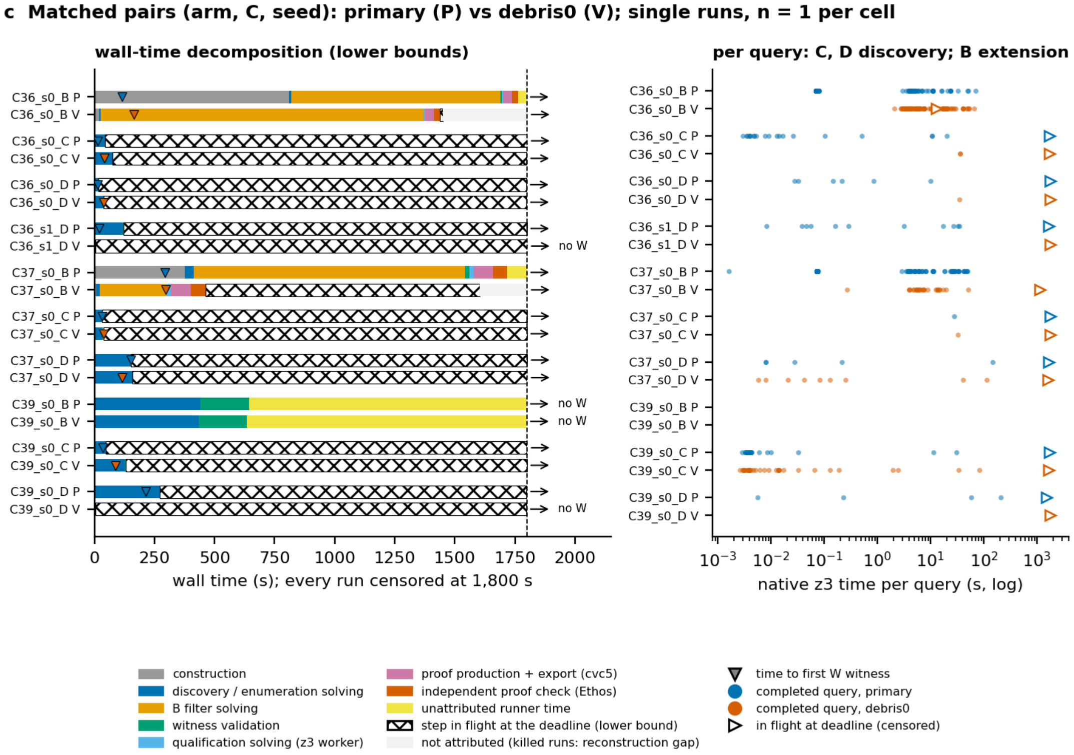



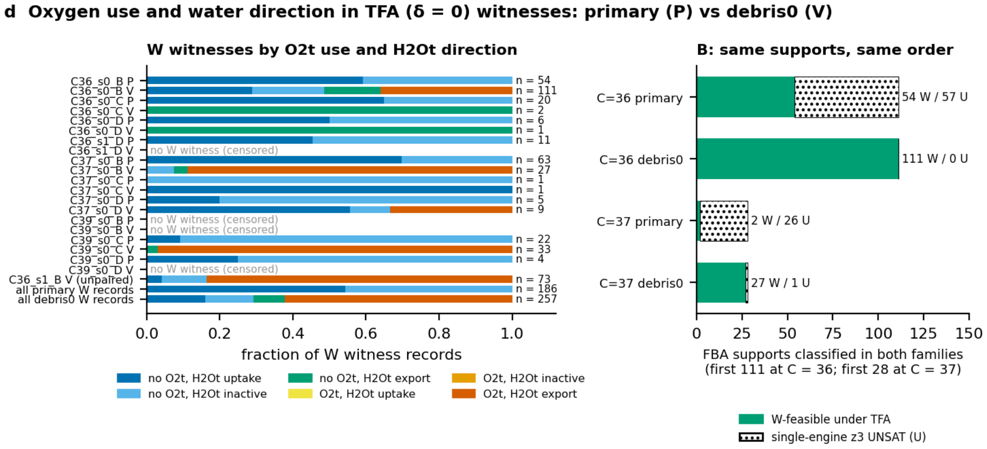



c, The 10 matched runs (procedure, $C$, seed): wall-time components (lower bounds), the single step in flight at the deadline (hatched) and the time to the first confirmed witness (triangles); right, native Z3 times of completed queries, with in-flight steps as censored markers. d, Left, witness records by O2t use and H2Ot direction, as fractions of the records of each run; the runs classified different supports at different throughput, so these fractions are not comparable rates. Right, the classification by B of the same FBA supports, in the same order, in both families; Z3-only infeasibility results (U) are unresolved, and a different verdict on the same support reflects the different model, not a solver contradiction. No TFA count, union or timing endpoint completed in either family, no result is attributed to either edit alone, and all statements concern this representation, not physiology. Section 6.4 and Table O report the subsequent diagnostic.
